# The pull of the prior: When demographic assumptions bias Bayesian phylogenetic dating

**DOI:** 10.64898/2026.12.15.774226

**Authors:** Marie V. Becker, Jonas Mason, Louis du Plessis, Noémie Lefrancq

**Affiliations:** Department of Biosystems Science and Engineering, ETH Zürich, Basel, Switzerland; European Bioinformatics Institute (EMBL-EBI), Cambridge, United Kingdom; Swiss Institute of Bioinformatics, Lausanne, Switzerland

**Keywords:** Bayesian phylogenetics, demographic assumptions, population dynamics, coalescent tree priors, molecular clock dating

## Abstract

Bayesian phylogenetic methods are used to reconstruct time-calibrated pathogen phylogenies and depend on molecular information and demographic assumptions encoded in tree priors. Combining theory, simulations and empirical analyses, we determine when demographic assumptions influence the dating of pathogen phylogenies. We derive analytical posterior distributions for the time to the most recent common ancestor of two sequences assuming constant population size, exponential growth, and bottlenecks. These distributions show that demographic assumptions can strongly influence inferred dates when molecular information is limited or effective population sizes become small. Simulations with fixed topologies and clock rates show that misspecified demographic assumptions have little effect when molecular signal is strong, but increasingly affect node height estimates as signal declines. A misspecified constant-size coalescent prior can produce widespread timing distortions during exponential growth and local distortions around bottlenecks. The skyline prior reduces these biases when population size changes substantially. Two empirical examples illustrate these findings. For *Bordetella pertussis* in France, a constant-size prior cannot compensate for a pandemic-associated bottleneck and pushes internal node estimates towards older dates. The initial SARS-CoV-2 Alpha variant wave in the UK illustrates how a misspecified constant-size prior substantially shifts the estimated root towards the past. These differences affect downstream estimates of population size and lineage fitness. Assessing sensitivity to demographic assumptions, and propagating uncertainty and assumptions to downstream analyses can help account for these effects.

**Significance statement:** Reconstructing when pathogens emerged and spread is crucial for understanding outbreaks and their evolutionary histories. Such reconstructions often rely on dated phylogenies, inferred using Bayesian models. We investigate how accurately these methods date phylogenies, and how these estimates depend on genetic information and assumptions about population dynamics. We show that incorrect demographic assumptions can bias phylogenetic timing, particularly when genetic information is limited or population sizes change rapidly. Through theoretical analysis, simulations, and empirical analyses of *Bordetella pertussis* and SARS-CoV-2, we characterize biases arising from simplified demographic assumptions and demonstrate that more flexible models can reduce bias, although at a cost to accuracy. Our findings highlight the importance of demographic model choice for reconstructing pathogen histories and interpreting epidemiological analyses.

## Introduction

Pathogens accumulate mutations as they replicate and spread, such that differences between their genomes carry a record of how they are related and when they diverged [1]. Reconstructing dated genealogies, phylogenetic trees that place the evolutionary relationships among sampled sequences on a timeline, has become a powerful approach for uncovering their evolutionary histories and gaining key biological and epidemiological insights [2, 3]. Time-calibrated phylogenetic trees have been instrumental in estimating the emergence of epidemiologically relevant lineages [4–7] and inferring critical epidemiological parameters such as the basic reproductive number *R*_0_ [8]. They also enable the study of pathogen dispersal [9–11], of the evolution of traits like antibiotic resistance [5, 12, 13] and vaccine escape [14], and of the timing of zoonotic spillover events [15, 16]. As such, they are essential for reconstructing past outbreaks and guiding future public health strategies.

In addition, phylogenetic reconstructions often form the basis for downstream analyses that take a time-calibrated phylogeny as input [17–19]. Recently, deep learning methods (such as [20–24]) have been proposed as an alternative to MCMC, to amortize the cost of phylodynamic estimates and enable near real-time inference. However, these methods also typically require a time-calibrated phylogeny to be given as input. As a result, errors in phylogenetic reconstructions, and especially in molecular clock calibration, can propagate, potentially affecting the conclusions about outbreak origins, transmission dynamics, and epidemiological history.

Reliable estimation of dated genealogies requires sufficient genetic change over the timescale of interest. Populations that accumulate sufficient mutations to provide a detectable molecular signal are referred to as measurably evolving. Traditionally, this mainly included fast-evolving RNA viruses such as HIV and influenza, due to their high substitution rates and short generation times [1]. However, the increasing availability of whole-genome sequencing has extended molecular dating to more slowly evolving pathogens, including bacteria and DNA viruses, for which larger genome sizes help compensate for lower substitution rates [25–27]. As a result, dated genealogies have become increasingly common for these pathogens [14, 28, 29]. Nevertheless, even with whole-genome data, slowly evolving organisms can contain substantially less temporal information than RNA viruses over similar sampling periods [26]. In such settings, phylogenetic dating may become increasingly sensitive to model assumptions [30].

Time-calibrated pathogen phylogenies are most commonly estimated from multiple sequence alignments and sampling times using Bayesian frameworks such as `BEAST` [31], `BEAST`2 [32], `BactDating` [28] or `Delphy` [33], or approximate maximum-likelihood approaches such as TreeTime [34]. Maximum-likelihood approaches to molecular clock dating usually directly optimize a likelihood function to estimate node dates and substitution rates on a fixed tree topology, making them computationally efficient [18, 34]. Bayesian frameworks instead combine the sequence likelihood with prior information to obtain a joint posterior distribution over dated genealogies and model parameters. Markov chain Monte Carlo is typically used to sample from this distribution and characterize uncertainty in the inferred quantities.

Central to Bayesian phylogenetic inference are tree priors that incorporate assumptions about the process generating the genealogy. One of the most common population tree priors is the coalescent, which describes the successive merging of ancestral lineages backwards in time. The rate of coalescence depends on the effective population size, with smaller populations coalescing more rapidly [35, 36]. As such, there is an explicit dependence between effective population size and node ages in the tree. The simplest coalescent model assumes a constant population size, but this is rarely realistic for pathogen populations. Extensions allow population size to vary through time [37]. In practice, however, the true population size trajectory is usually unknown. To address this, `BEAST` allows joint estimation of population dynamics and phylogenies using parametric models (*e.g.* constant, exponential, or logistic growth) [38], or non-parametric models when the underlying demographic model is unknown (*e.g.* skyline [39], skyride [40] and skygrid [41] models), which approximate population size as a piecewise function, providing a flexible, data-driven alternative [42, 43]. Despite these options, constant-size coalescent priors remain widely used because of their simplicity [44–48], and some methods rely exclusively on them [28, 49, 50].

The influence of tree priors on divergence-time estimates has been demonstrated in fossil tip-dating. Matzke and Wright [51] showed that uniform and birth–death tree priors yielded markedly different node ages for fossil *Canidae*. In pathogen phylodynamics, Möller et al. [52] showed that accounting for population structure in the tree prior reduced estimated clock rates in an Ebola dataset. These findings highlight the broader importance of tree-prior choice, while motivating investigation of how demographic assumptions within coalescent models affect the dating of pathogen genealogies.

This raises a practical question: How strongly can a misspecified constant-size coalescent prior bias inferred dated genealogies, particularly for pathogens with weak molecular signal? We termed this influence of demographic assumptions the “pull of the prior” and investigated under which conditions a strong molecular signal can anchor estimates even when demographic assumptions are incorrect. We addressed this by combining theory, simulation and empirical analysis. First, we derived analytical results to examine how constant-size, exponential-growth, and bottleneck coalescent priors influence posterior estimates of node heights. Second, we performed a large simulation study to validate our analytical results, using `BEAST` to infer dated phylogenies under both constant-size and skyline coalescent priors from datasets generated under different demographic models. Finally, we analysed empirical datasets of *Bordetella pertussis* and SARS-CoV-2 to explore the impact of tree priors in real-world settings.

## Results

### Theoretical impact of coalescent tree priors on the posterior distribution of node heights

We first investigated analytically how the coalescent prior shapes the posterior distribution of node heights (Figure 1). We considered the time to their most recent common ancestor (*t*_MRCA_) of a pair of homochronously sampled tips, whose posterior density is proportional to the product of the phylogenetic likelihood *P* (*k | t*_MRCA_), which reflects the molecular signal in the data, and the coalescent prior *P* (*t*_MRCA_ *| N_e_*), which reflects assumptions about population-size history:

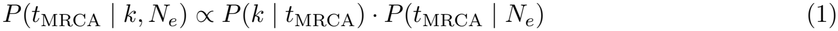

**Figure 1:**
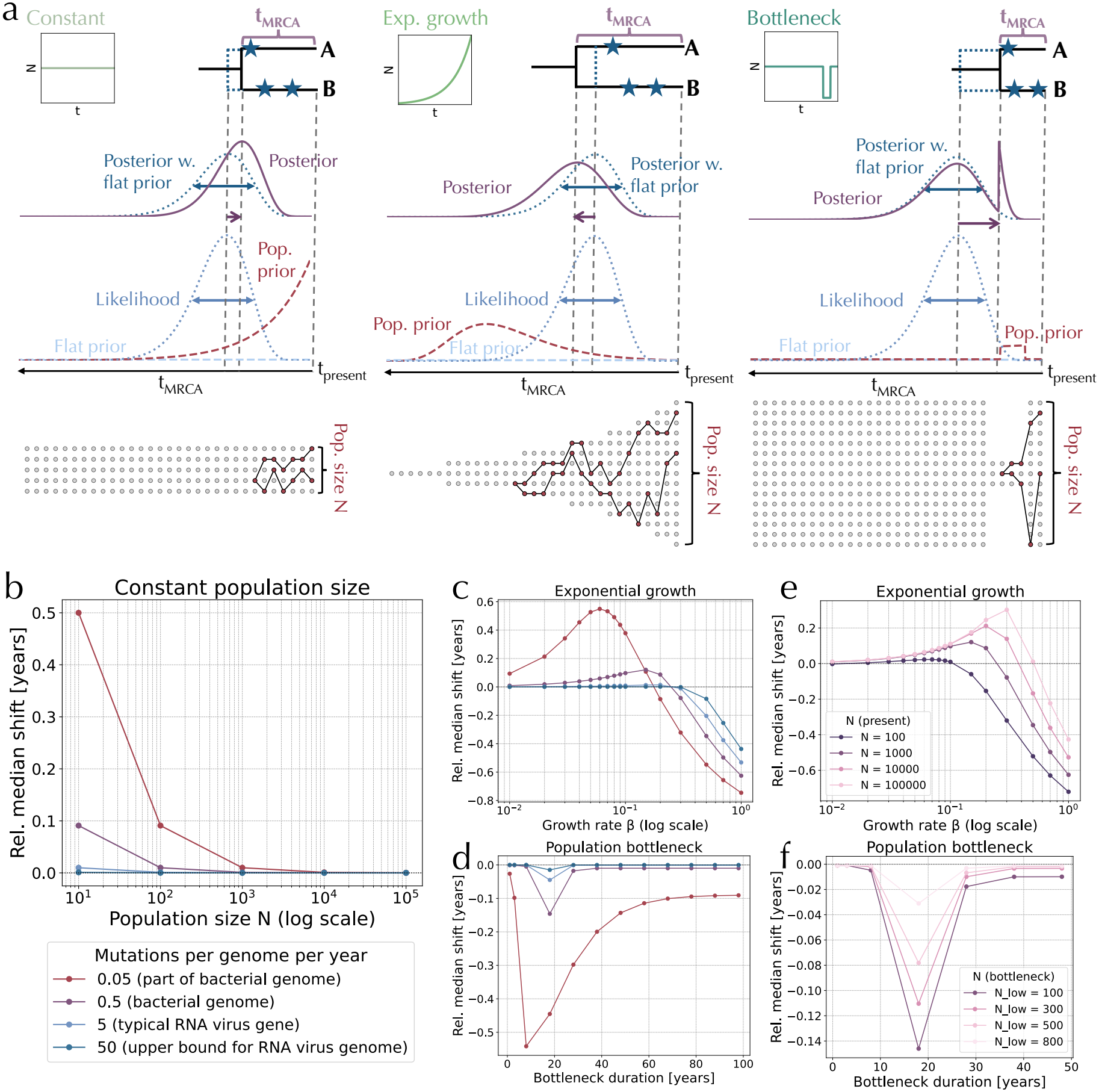
Theoretical influence of coalescent priors on posterior estimates of *t*_MRCA_. We quantify the influence of coalescent priors on the posterior distribution of the *t*_MRCA_ of a pair of tips relative to the baseline posterior determined solely by the molecular signal under a flat prior. **(a)** Schematic of the theoretical framework. For each scenario, we plot the posterior density of *t*_MRCA_ under each prior (purple) and the baseline posterior density under a flat prior (dark blue). We show below the posteriors the corresponding mutation-based likelihood (medium blue), with a coalescent prior (red) and the flat prior (light blue). Relative to the baseline posterior, the coalescent prior can shift the posterior towards more recent or older times. Examples are shown for a constant population size (left), exponential growth (middle) and a bottleneck (right). **(b, c, d)** Influence of the coalescent prior across four levels of molecular signal (50, 5, 0.5, and 0.05 mutations per genome per year), spanning RNA viruses to partial bacterial genomes. The maximum likelihood estimate of the *t*_MRCA_ based on molecular signal alone was fixed at 20 years in the past. Relative median shifts are shown for **(b)** constant population sizes, **(c)** exponential growth with *N*_present_ = 1*^′^*000 across growth rates *β*, and **(d)** bottlenecks starting 2 years in the past with a bottleneck population size of 100 across different durations. Exemplary probability densities for all three coalescent priors can be found in Figures S1, S2, and S3. **(e, f)** Dependence on effective population size parameters for the exponential growth and bottleneck priors at 0.5 mutations per genome per year. Purple curves correspond to the parameter combinations shown in (c) and (d). Panel **(e)** varies present-day population size and growth rate, while **(f)** varies bottleneck depth and duration for the exponential growth and bottleneck scenarios, respectively.

where *k* is the number of mutations observed between the two sequences, and *N_e_* denotes the effective population size history. If in turn we remove prior assumptions on coalescence, the posterior density of the node height becomes solely proportional to the likelihood:

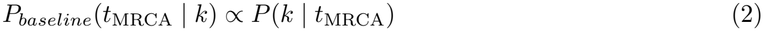

We use this posterior density under a uniform prior as a baseline to quantify the influence of each coalescent prior (Figure 1a). When the molecular signal is strong, the posterior density under a flat prior has a well-defined peak, and we expect that the choice of population-size prior has little effect on the posterior distribution of node heights. As the signal weakens, this density flattens, and the prior increasingly shapes the posterior Figure S1.

To explicitly quantify the impact of the prior choice on the posterior distribution of node heights, we derived closed-form expressions for three demographic models: a constant population size, exponential growth, and a bottleneck, under four levels of molecular signal: 50, 5, 0.5, and 0.05 expected mutations per genome per year, spanning biologically realistic scenarios from rapidly evolving RNA viruses to analyses restricted to small genomic regions of slowly evolving bacteria (Figure 1a and Supplementary Text 1). We measured their departures from the flat-prior baseline using posterior median shifts and the Wasserstein-1 distance.

Under a constant-size prior, prior influence decreases monotonically with increasing population size (Figure 1b, S1). At the lowest level of molecular signal, the relative median shift falls below 1% when *N_e_ >* 990, independently of *k*. This threshold decreases tenfold for each tenfold increase in rate (Equation 13).

The effects of the exponential-growth priors depend strongly on the parameter values. High growth rates *β* favor more recent node ages with the prior peak near the present, whereas moderate rates favor older ages by assigning greater weight to historically smaller populations. This results in shifts of the posterior median in either direction (Figure 1c). As *β* approaches zero, the prior approaches the constant-size model. This pattern holds across all present-day effective population sizes examined, with the largest shifts occurring at larger sizes, where population size differences are greatest (Figure 1e, S2).

Bottleneck priors also show non-monotonic effects (Figure 1d). Short bottlenecks introduce a secondary posterior peak with little effect on the median, whereas for longer bottlenecks this peak can exceed the peak associated with the molecular signal and substantially reshape the posterior. For very long bottlenecks, the prior approaches a constant-size model with a smaller effective population (Figure S3). These effects increase with bottleneck depth (Figure 1f).

Absolute median shifts and Wasserstein-1 distances between posterior distributions show similar patterns (Figures S4, S5). Here, the maximum-likelihood estimate of the *t*_MRCA_ is fixed at 20 years to compare the four rates on the same time scale. However, the molecular signal also depends on the time span over which substitutions can accumulate. We quantify the signal by the standard deviation of the posterior distribution of the *t*_MRCA_ under a flat prior where a smaller standard deviation indicates a more informative likelihood (Figure S6).

Across all three population models, the phylogenetic likelihood dominates, and the choice of coalescent prior has little effect on the posterior when the molecular signal is high, except when the effective population size is critically low. Under low molecular signal the prior increasingly shapes the posterior, and model choice becomes consequential.

### Impact of coalescent prior misspecification on time estimation in simulations

To assess how these theoretical expectations hold in phylogenetic inference, we performed a large simulation study. We simulated heterochronously sampled genealogies together with genetic data using different demographic models (constant, exponential, bottleneck) and molecular signals (expected substitutions per genome per year): high (0.46), medium (0.23), and low (0.046) (Figures S7–S10, Supplementary Text 2). The medium rate approximates the substitution rate of *M. tuberculosis*. We then re-estimated node dates and branch lengths for each dataset using `BEAST` [31] under both constant-size coalescent and skyline tree priors.

### Not accounting for exponential growth results in global changes

We compared the influence of tree priors (constant-size or skyline) when dating phylogenies simulated under our fast exponential growth scenario (*N*_present_ = 2*^′^*000, *β* = 0.02) and our constant population size scenario (*N_e_* = 1*^′^*000). For our constant-size scenario, both priors recover the true size on average, although skyline estimates have higher uncertainty (Figure 2a, S11). In the exponential growth scenario, the constant-size prior estimates a single population size over time (688 (95% HPD: 536–850) for low molecular signal), whereas the skyline captures its decline backward in time (Figure 2b, S11).

**Figure 2:**
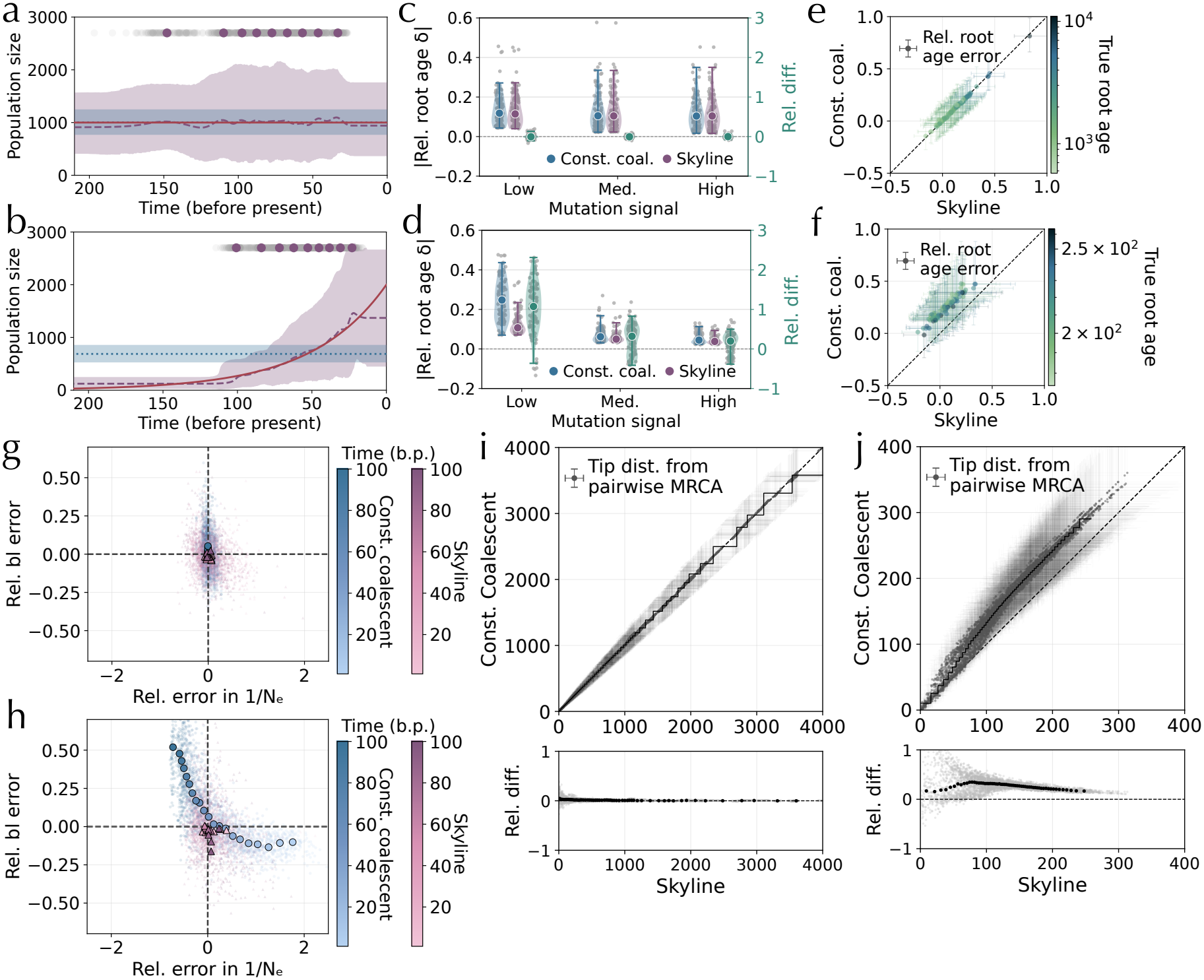
Dependence of time estimates on accurate inference of population size in constant-size populations and populations undergoing fast exponential growth. Simulation study comparing time estimation under a constant-size coalescent prior (blue) and a piecewise-constant skyline prior (purple). Panels a, c, e, g, and i show results for a uniform population model, where the constant-size coalescent is correctly specified. Panels b, d, f, h, and j show results for a fast exponential growth model, where it is misspecified. All results are shown for heterochronous sampling under the low molecular signal setting unless indicated otherwise. (**a, b**) Inferred population size trajectories. The dashed line represents the median estimate across replicates and posterior samples, shaded bands show 95% HPDs, and the solid red line shows the true trajectory. Gray and purple dots indicate per-replicate median and median skyline change points across all replicates, respectively. (**c, d**) Absolute relative root age error per replicate tree. Gray dots show per-replicate medians, colored dots and error bars show the median and 95% HPD across replicate medians. The green axis shows the relative difference between models, normalized to the skyline error. (**e, f**) Relative root age error per replicate, colored by true root age. (**g, h**) Branch length and coalescence rate errors in 5-year time bins over the 100-year sampling period, where the population-size change is greatest and skyline intervals provide good temporal coverage. Large blue and purple dots show the median error per bin, shaded by the bin’s lower time boundary. Background dots show per-replicate bin medians. (**i, j**) Pairwise tip-to-MRCA distances under the two tree priors for a subsample of 5*^′^*000 tip pairs drawn from all possible tip pairs across replicate trees. The black step line shows the median in sliding windows. The lower panel shows the relative difference per window (black) and per value (gray). Details of the calculations and summary statistics are provided in Supplementary Text 4.

Differences in inferred population size in the exponential growth case are also reflected in the estimated timing of the phylogenies. Root height estimates differ most under low molecular signal, with median absolute relative errors of 0.25 under the constant-size prior and 0.11 under the skyline prior (Figure 2d; Table S1; Supplementary Text 4). Replicate-level comparisons similarly reveal larger errors under the constant-size prior, despite generally overlapping 95% HPD intervals(Figure 2f). Under low molecular signal and fast growth, the skyline HPD interval contains the true root age while the constant-size interval does not in 50% of replicates (Figure S12). With higher molecular signal or slower growth, both priors achieve coverage in at least 77% of replicates (Figure S12). By comparison, for the constant-size scenario, both priors produce similar median errors of approximately 0.10 across signal levels (Figure 2c and e; Table S1). Both priors tend to overestimate root age across all simulation scenarios, particularly for trees with older roots (Figure 2c–f, S13). This pattern is most pronounced in the constant-size scenario, where older roots are more common and HPD coverage is low under both priors, decreasing with increasing molecular signal (Figure S12).

Overall branch-length errors are similar between priors (constant-size: 0.52, exponential growth: 0.51 under fast growth and low molecular signal). They decrease with increasing molecular signal, and HPD coverage remains similar between priors at 93–95% (Figure S14, Table S2, Supplementary Text 4). To examine whether overall errors conceal differences over time, we grouped branches into time bins and compared branch length errors with coalescence rate (1*/N_e_*) errors. Overestimated coalescence rates tend to coincide with underestimated branch lengths and vise versa (Figure 2g–h). This pattern is particularly striking in the exponential growth scenario, where estimates under a constant-size prior underestimate population size near the present and overestimate it further in the past. The pattern is strongest with low molecular signal, but persists with slower growth and higher signal levels (Figure S15). The skyline shows less temporal structure in coalescent-rate error, and neither prior shows a comparable pattern on data simulated with a constant population size. Despite these trends in median errors, 95% HPD intervals are wide, reflecting variation among branches and tree replicates, and include zero under both priors (Figure S16, Supplementary Text 4).

Pairwise tip-to-MRCA distances provide another view of these timing differences, without requiring knowledge of the underlying demographic history. For data simulated with a constant population size, both priors give nearly identical distances (Figure 2i). With exponential growth, distances inferred with the constant-size prior tend to be greater than those inferred with the skyline prior, although HPD intervals overlap. This difference is most apparent for distances above 50 years, when the constant-size prior increasingly overestimates population size (Figure 2j). Lineage-through-time curves nevertheless remain close to the true curves across scenarios, with only a small deviation under the constant-size prior in the exponential growth setting (Figure S17).

The population-size, root-age, and branch-length analyses show similar trends for data simulated with slower growth (*β* = 0.01) and higher molecular signal, although the differences between priors are generally less pronounced (Figures S11–S17). Taken together, our simulation study shows that for exponentially growing populations, population prior misspecification can result in global changes in the estimated timed phylogenies, with a stronger impact when molecular signal is low.

### Not accounting for bottlenecks results in local changes

We next considered a three-year bottleneck occurring 20–23 years before the present, with *N*_high_ = 1000 and *N*_low_ = 100. Samples span the past 30 years. The constant-size coalescent prior estimates a single population size slightly below *N*_high_, with medians across replicates and posterior samples of 718 (95% HPD: 553–913) and 716 (95% HPD: 590–869) with low and high molecular signal, respectively. The skyline largely recovers the bottleneck, although its boundaries are more gradual than in the simulated trajectories, and the inferred effective population size slightly overshoots the true size toward the present, potentially reflecting a bias introduced by the skyline smoothing prior. Recovery improves with molecular signal (Figure 3a–b, S18).

**Figure 3:**
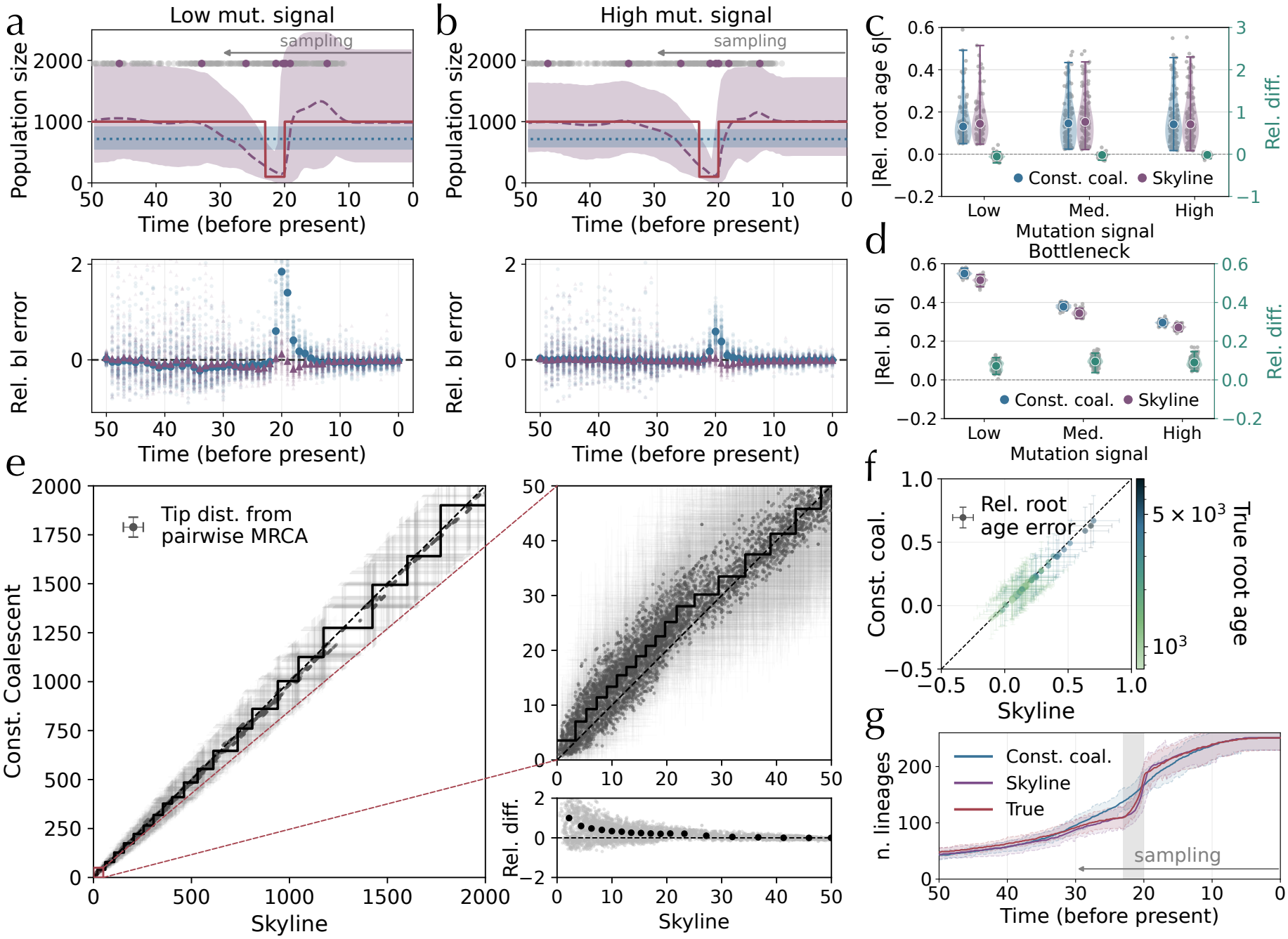
Dependence of time estimates on accurate population size inference during a population bottleneck. Simulation study comparing time estimation under a constant-size coalescent prior (blue) and a piecewise-constant skyline prior (purple) in the presence of a recent bottleneck occurring 20-23 years before the present. All results are shown for heterochronous sampling under the low molecular signal setting unless indicated otherwise. (**a, b**) Inferred population size trajectories over the last 50 years before the present under low (a) and high (b) molecular signal. True trajectory in red; shaded bands show 95% HPDs. Gray and purple dots indicate per-replicate median and median skyline change points across all replicates, respectively. The lower panels show the relative branch length error over time on the same time axis, summarized into 1-year bins pooled across all posterior samples and replicates. Background dots show per-replicate bin medians. (**c**) Absolute relative root age error per replicate tree across all molecular signal settings. Gray dots show per-replicate medians, colored dots and error bars show the median and 95% HPD across replicate medians. The green axis shows the relative difference between models, normalized to the skyline error. (**d**) As (c) but for absolute relative branch length error. (**e**) Pairwise tip-to-MRCA distances restricted to tip pairs sampled after the bottleneck (within the last 23 years), subsampled to 5*^′^*000 pairwise tip distances drawn from all possible tip pairs across replicate trees. The black step line shows the median in sliding windows. The inset shows a zoomed view of distances below 50 years. The lower panel shows the relative difference per window (black) and per value (gray). (**f**) Relative root age error per replicate, colored by true root age. (**g**) Lineage-through-time curves for true trees (red), constant-size coalescent MCC summary trees (blue), and skyline MCC summary trees (purple). Bold lines show the pointwise median across replicates, dashed lines and shading show the pointwise 95% HPD interval across replicates. The bottleneck period is shaded in gray. See Supplementary Text 4 for details on the calculations and summary statistics.

Despite differences in demographic reconstruction, neither prior shows a consistent advantage in root-age estimation (Figure 3c; Table S1; Supplementary Text 4), and both tend to overestimate older root ages (Figure 3f, S12, S13). The skyline provides a clearer improvement in branch lengths. In the low molecular signal case, it reduces the median absolute relative error from 0.55 to 0.51, with similar improvements at medium and high signals (Figure 3c, S14; Table S2). Time-binned estimates locate the largest difference within the bottleneck, when the constant-size prior overestimates population size and branch lengths (Figure 3a–b, S15, S18). The skyline prior reduces these errors, although branch lengths tend to be slightly underestimated before and after the bottleneck, consistent with its more gradual demographic reconstruction. The slight increase in inferred population size preceding the bottleneck is not reflected in the branch length errors. These patterns weaken as molecular signal increases. We observe wide 95% HPD intervals containing zero under both priors (Figure S18) that reflect variation between branches and replicate trees pooled within each time bin. 95% HPD coverage of true branch lengths remains similar under both priors, at approximately 93 - 94% (Table S2).

Pairwise tip-to-MRCA distances between tips sampled after the bottleneck further illustrate the effect of prior choice. For tip pairs sampled after the bottleneck, the constant-size prior tends to infer longer distances than the skyline up to approximately 35 years, but shorter distances at intermediate ranges up to 400 years (Figure 3e, S19). The difference narrows for the most distant pairs (Figure 3e). The 95% HPD intervals overlap across all distances. The lineage-through-time curves reveal a related pattern. The skyline curve tracks the true curve closely, capturing the drop in lineages during the bottleneck, whereas the constant-size coalescent curve decreases more evenly, first underestimating and then overestimating the number of lineages (Figure 3g).

Our results show that not accounting for sharp changes in the effective population can result in local errors in the estimated phylogeny, with substantial relative errors in the branch lengths around the time of the change. We repeated these analyses for both exponential growth and bottleneck scenarios under homochronous sampling as an additional sampling scheme and obtained broadly similar results (Figures S20–S24).

### Misspecified coalescent prior on real-world datasets

Finally, we examined whether the differences between coalescent priors seen in the simulations also arise in empirical data. We inferred dated phylogenies under skygrid and constant-size coalescent priors for two contrasting datasets: *Bordetella pertussis* isolates collected in France between 2010 and 2024, spanning the COVID-19 pandemic, and SARS-CoV-2 Alpha variant sequences sampled in the UK during its emergence in the second half of 2020. The first allows us to examine a possible period of reduced population size, resembling the simulated recent bottleneck, while the second captures a period of rapid exponential growth. We compared inferred population sizes and tree dates under the two priors.

The skygrid analysis of the *B. pertussis* dataset suggests a decline in effective population size beginning around 2020, followed by an increase from 2023 (Figure 4a-b), consistent with external observation [53]. The estimated minimum is 76 (95% HPD: 33–154), compared with peaks of 1*^′^*059 (95% HPD: 322– 2*^′^*817) before and 2*^′^*694 (95% HPD: 872–7*^′^*271) after the decline. The constant-size coalescent instead estimates a single effective population size of 362 (95% HPD: 325–399). The inferred timing of the trees also differs. The skygrid estimates a more recent *t*_MRCA_ than the constant-size prior: 65.7 years (95% HPD: 44.0–94.9) versus 80.5 years (95% HPD: 55.3–115.3). Total tree length differs less (skygrid: 4*^′^*158 years (95% HPD: 3*^′^*932–4*^′^*403), constant: 4*^′^*258 years (95% HPD: 4*^′^*006–4*^′^*538)). Correspondingly, the mean clock rate was slightly lower under the constant-size coalescent prior (skygrid: 2.51 *×* 10*^−^*^7^ substitutions per site per year (subs/site/yr), 95% HPD 2.35–2.68 *×* 10*^−^*^7^; constant: 2.45 *×* 10*^−^*^7^ subs/site/yr, 95% HPD 2.28–2.62 *×* 10*^−^*^7^). The coefficient of variation was similar under both priors (0.50; 95% HPD 0.42–0.59 and 0.41–0.59, respectively).

**Figure 4:**
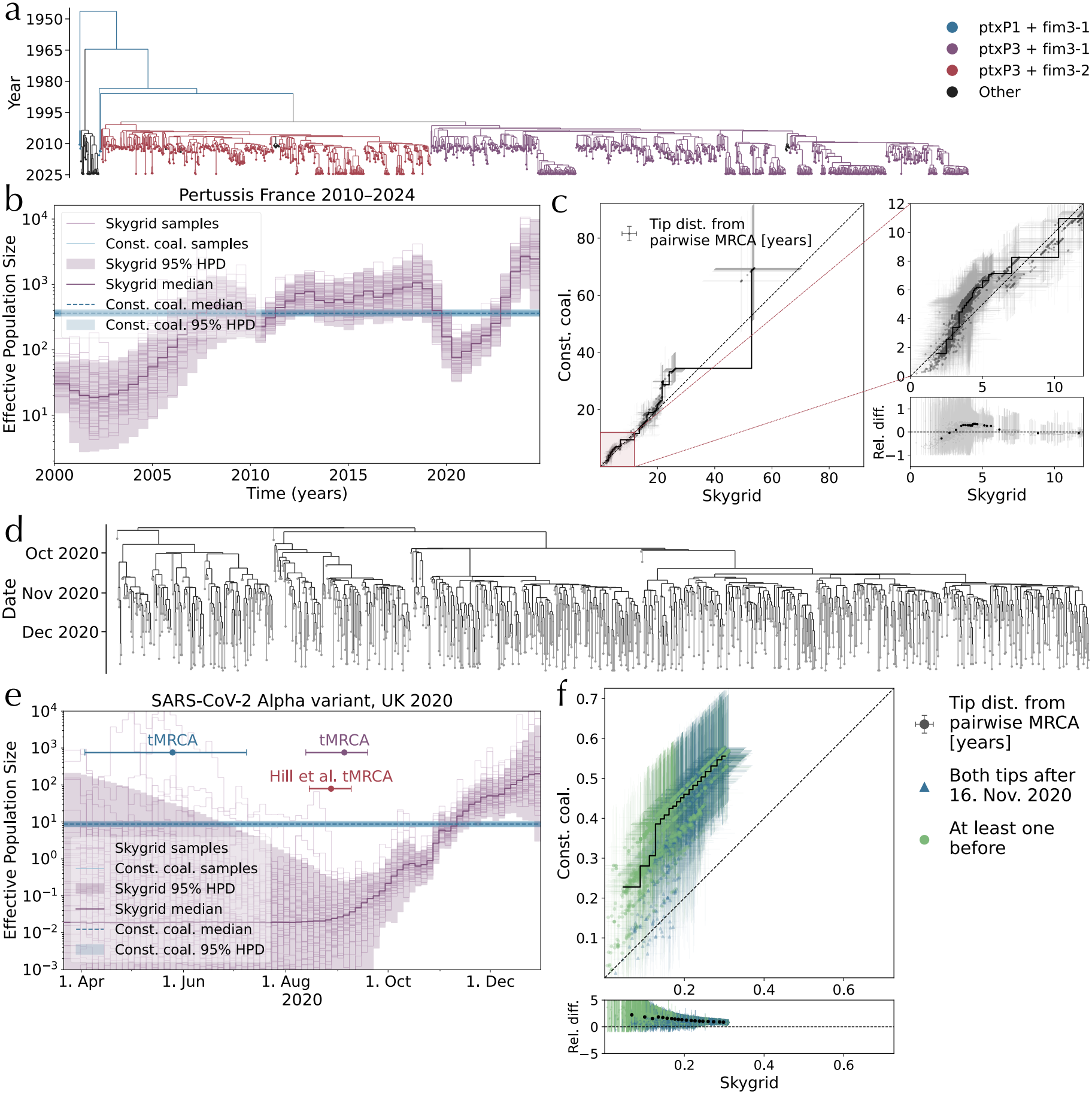
Comparison of phylogenetic inference under skygrid and constant-size coalescent priors for *Bordetella pertussis* in France (2010–2024) and the SARS-CoV-2 Alpha variant in the UK (2020). Panels (a–c) show results for *B. pertussis*, panels (d–f) show results for SARS-CoV-2. (**a**) MCC summary tree inferred under a skygrid coalescent prior with branches colored by pertussis toxin (ptxP) and fimbriae 3 gene (fim3) combination. Internal branches were colored by maximum-parsimony ancestral state reconstruction (Fitch [57], DELTRAN) with branches whose state is equivocal shown in gray. A comparison to the MCC summary tree inferred under a constant-size coalescent is shown in Figure S25. (**b, e**) Inferred effective population size trajectories under the skygrid (purple) and constant-size coalescent (blue) priors, showing the posterior median and 95% HPD intervals. (**c**) Pairwise tip-to-MRCA distances under the skygrid versus constant-size coalescent model for tips sampled after 2020, with the relative difference shown below. Each point represents one pairwise tip distance, shown as posterior median and 95% HPD, subsampled to 5*^′^*000 values in both the main panel and the zoom window. The black line shows a sliding window median. **(d)** MCC summary tree inferred under a skygrid coalescent prior. A comparison to the MCC summary tree inferred under a constant-size coalescent is shown in Figure S29. **(f)** Pairwise tip-to-MRCA distances for SARS-CoV-2 Alpha, displayed as in (c), with 5*^′^*000 subsampled tip pairs and sliding window medians. Point color indicates whether both tips were sampled after 15 November 2020, when the constant-size prior appears to underestimate population size. Details of the calculations and summary statistics are provided in Supplementary Text 5.

Pairwise tip-to-MRCA distances for isolates sampled after 2020 show that the direction of the difference between priors changes with distance, broadly reflecting the inferred bottleneck, although 95% HPD intervals overlap (Figure 4c). The differences in timing do not correspond to a clear difference in tree topology (Figure S25a). Both summary trees retain the *ptxP* and *fim3* genotypes, despite differences in the placement of individual tips (Figure S25a). Distributions of Robinson–Foulds distances within each posterior and between posteriors overlap substantially, although distances within the constant-size posterior tend to be slightly lower (Figure S25b). Differences between dated phylogenies propagate to downstream population-size trajectory inference (Figure S26) and fitness dynamics analysis (Figure S27) obtained using `Skygrowth` [18] and `Phylowave` [19].

The skygrid analysis of the SARS-CoV-2 Alpha variant dataset indicates rapid growth in effective population size from 31 August to 31 December 2020, reaching 201 (95% HPD: 3–3,996) at the end of the period (Figure 4d-e). An exponential fit to the skygrid trajectory gives an effective population-size growth rate of 30.5 per year (95% HPD: 23.6–39.6), within the high growth range examined in the theoretical analysis (Figure S28, Figure 1). This is equivalent to an effective reproduction number *R_t_* of 1.54 (95 % HPD: 1.42–1.70), consistent with that of other studies [54, 55]. The constant-size prior instead estimates a single effective population size of 9 (95% HPD: 7–10). The priors yield markedly different estimates of the *t*_MRCA_: 4 September 2020 (95% HPD: 12 August–18 September 2020) under the skygrid and 25 May 2020 (95% HPD: 3 April–8 July 2020) under the constant-size prior. These intervals do not overlap. Our *t*_MRCA_ estimate under the skygrid prior is consistent with the study by Hill et al. [56]. The total tree lengths differ less (skygrid: 63.1 years (95% HPD: 58.9–67.1); constant: 68.8 years (95% HPD: 62.3–75.6)). Under a strict molecular clock, the estimated substitution rate is moderately higher under the skygrid, at 5.51 *×* 10*^−^*^4^ subs/site/yr (95% HPD: 5.04–6.03 *×* 10*^−^*^4^), than under the constant-size prior, at 5.04 *×* 10*^−^*^4^ subs/site/year (95% HPD: 4.47–5.63 *×* 10*^−^*^4^), potentially compensating for the shorter total tree length.

Pairwise tip-to-MRCA distances are generally longer under the constant-size prior, with largely non-overlapping 95% HPD intervals between priors (Figure 4e). The reverse pattern occurs for some tips sampled after 15 November, when the constant-size prior underestimates population size (Figure 4d–e). As in the *B. pertussis* analysis, topological differences are less pronounced (Figure 4f, S29a). Robinson–Foulds distance distributions within the skygrid posterior and between posteriors overlap substantially, while distances within the constant-size posterior tend to be lower (Figure S29b). The inferred trees also produce different downstream results. `Skygrowth` [18] estimates faster growth from trees inferred under the skygrid prior, and `Phylowave` [19] identifies different lineages (Figures S26, S27).

## Discussion

Our results show that coalescent-prior choice can affect the estimated timing of pathogen phylogenies, with the size and direction of the effect depending on both mutational information and population dynamics. Our mathematical derivations identify conditions under which demographic assumptions strongly influence node heights, while the simulations demonstrate how these effects manifest in dated trees. Our empirical analyses further demonstrate that prior misspecification can affect phylogenies estimated from real-world datasets and downstream analyses.

The underlying mechanism is the dependence of coalescence times on effective population size. Small effective populations favor shorter waiting times between coalescent events, whereas larger populations permit longer intervals. When molecular signal is limited, the likelihood becomes less informative and the prior increasingly shapes node height estimates. However, very small effective population sizes, as seen during bottlenecks or further in the past during rapid exponential growth, can strongly constrain node ages even when substantial molecular information is available.

Our simulations show that prior misspecification does not necessarily affect the phylogeny uniformly. In an exponential growth setting, the constant-size prior underestimates effective population size near the present and overestimates it further in the past, resulting in shorter and longer inferred branches, respectively. In a bottleneck scenario, population size is overestimated during the bottleneck and underestimated outside that period, with corresponding branch-length errors. More flexible priors, such as the skyline and skygrid, can reduce these errors, which are most pronounced during period of low population size. These opposing distortions can conceal systematic biases in internal node ages when assessing total tree lengths or overall branch-length errors. Examining branch-length errors through time and comparing pairwise tip-to-MRCA distances can reveal these patterns.

Our empirical analyses illustrate these effects in real pathogen datasets. For SARS-CoV-2 Alpha, the constant-size and skygrid models yielded markedly different population size trajectories and root age estimates, consistent with our theoretical expectation under rapid growth. For *B. pertussis*, differences between priors were located around the large drop in effective population size estimated during the COVID-19 pandemic [53]. Although the true genealogies are unknown, these comparisons demonstrate how demographic prior choice can yield different temporal reconstructions from the same data, and result in fundamentally different conclusions from downstream analyzes, potentially affecting public-health decisions.

These differences should be interpreted alongside posterior uncertainty. In many simulation settings, posterior intervals overlapped, with similar branch-length coverage under both priors. Similar overlap was observed between priors in the *B. pertussis* analysis. Root-age estimates in the exponential growth setting nevertheless show an important difference in coverage. In the extreme setting of fast growth and low molecular signal, the skyline interval contains the true root age while the constant-size interval does not in approximately 50% of replicates. Both priors tend to overestimate root ages, particularly for older roots, sometimes with intervals excluding the truth. This bias also occurred when the demographic model was correctly specified, suggesting that it is not solely driven by demographic misspecification, and is therefore less central to our comparison of priors. Its origin requires further investigation. For SARS-CoV-2 Alpha, the 95% HPD intervals of root-date estimates did not overlap, further showing that differences between priors can exceed the uncertainty associated with each estimate. In summary, considering full posterior distributions and acknowledging their uncertainty makes differences between priors less consequential in many settings, but this uncertainty does not always encompass the effects of prior misspecification.

Our findings are particularly relevant to methods using dated phylogenies as input. In both empirical datasets, differences between inferred dated phylogenies affected population-size estimates with `Skygrowth` [18] and fitness dynamics analysis using `Phylowave` [19]. These effects are relevant to virtually all computationally efficient two-step approaches that separate phylogenetic dating from downstream epidemiological analysis [17], as well as to deep learning methods that take dated phylogenies as input [20]. In these workflows differences in demographic assumptions between steps may not be apparent to users. To account for these sources of uncertainty, downstream analyses should use equivalent demographic assumptions where possible, use posterior samples of trees instead of a single estimate, and assess sensitivity to demographic assumptions through comparisons across models.

In practice, our findings point towards careful prior choice, considering both molecular information and the biological setting. Mutational information depends not only on substitution rate, but also on sequence length, the timescale of divergence, and the temporal distribution of samples. Slowly evolving bacterial datasets and analyses restricted to small genomic regions can therefore be particularly susceptible [26]. Methods for assessing molecular signal can help determine whether the data contain sufficient information for phylogenetic dating [58], but do not ensure robustness to demographic assumptions, as illustrated by our SARS-CoV-2 analysis.

Flexible demographic models are useful when population history is uncertain and substantial changes are plausible. In line with this, several phylogenetic dating methods initially developed under a constant-size coalescent prior have since been extended to accommodate population-size changes (*e.g.* [59]). However, skyline and skygrid models are not assumption-free. Their resolution depends on the available coalescent events, interval placement, and smoothing assumptions [60]. Long intervals can obscure demographic changes, particularly outside the sampling window, while short bottlenecks may be reconstructed with gradual boundaries. For example, in the *B. pertussis* analysis the skygrid infers a population-size decline before the sampling period that may reflect limited information rather than a genuine demographic change and itself influences the estimated root age. Greater flexibility therefore does not guarantee more accurate dating, while a constant-size prior can be adequate when population size is approximately stable or sequence data provide enough information to estimate node ages with little influence from the prior.

Several limitations suggest directions for future work. Our theoretical analysis considers only the *t*_MRCA_ of two homochronously sampled sequences. Extending it to heterochronous sampling and entire trees would clarify how dependencies among node heights affect prior sensitivity. Our simulations consider full trees but only cover a strict molecular clock and a limited set of demographic histories and sampling schemes. Further analyses could examine clock-rate variation, repeated population bottlenecks, seasonal fluctuations, population structure and alternative sampling schemes. Comparisons with explicit parametric exponential-growth or bottleneck models, alongside skyline and skygrid priors, could further clarify the benefits of demographic flexibility. In our empirical analyses, differences in total tree length between priors are partly offset by changes in estimated clock rates, although local shifts in node ages indicate effects beyond overall tree rescaling. Relaxed molecular clocks may partly compensate for these differences. Finally, the empirical analyses demonstrate sensitivity to prior choice but cannot establish which estimates are most accurate because the true genealogies and population histories are unknown. Agreement with published estimates provides supporting evidence rather than independent validation. Broader empirical comparisons, ideally incorporating additional epidemiological information, would help establish how widely these findings apply.

Demographic assumptions can shape the inferred timing of pathogen evolution and transmission, particularly when mutational information is limited or effective population size becomes small. Their effects can extend across a phylogeny or concentrate around short demographic changes, with consequences that may be concealed by tree-wide summaries. In such settings, demographic priors should be chosen carefully, and posterior uncertainty should be carried through downstream inference.

## Materials and methods

### Derivation of the posterior distribution of node heights

To investigate the impact of coalescent priors on phylogenetic dating, we consider the time to the most recent common ancestor (*t*_MRCA_) of two homochronously sampled sequences. Under the infinite sites model and a constant substitution rate *µ*, the number of mutations separating the two sequences *k* follows a Poisson distribution with mean 2*µLt*_MRCA_, where *L* is the sequence length. We combine this mutational likelihood with coalescent priors under three demographic models: constant population size, exponential growth, and a population bottleneck. As a baseline for the information provided by the molecular signal alone, we derive the posterior distribution of *t*_MRCA_ under a flat prior.

We consider four levels of molecular signal (50, 5, 0.5, and 0.05 expected mutations per analysed sequence per year) and vary the mutation count and substitution rate proportionally while keeping the maximum likelihood estimate of the *t*_MRCA_ 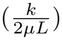 constant. To quantify the influence of each coalescent prior, we compare its posterior distribution with the flat-prior baseline using absolute and relative posterior median shifts and the Wasserstein-1 distance [61]. Full mathematical derivations, demographic model definitions, and justification of the molecular signal settings are provided in Supplementary Text 1.

### Simulation study

We simulated trees under four demographic models: constant population size (*N_e_* = 1*^′^*000), slow and fast exponential growth (present-day *N_e_*= 2*^′^*000 and growth rates of 0.01 and 0.02 per year, respectively, with a minimum population size of 10), and a bottleneck (a decline from *N_e_*= 1*^′^*000 to *N_e_*= 100 between 20 and 23 years before the present). Using `ReMASTER` v2.7.4 [62] in `BEAST` 2 v2.7.4 [32], we simulated 100 trees per demographic model and sampling scheme (homochronous or heterochronous), yielding 800 trees. Homochronous trees comprised 250 tips sampled at the present, while heterochronous sampling was proportional to population size, with 250 tips in expectation over 100 years (constant-size and exponential growth models) or 30 years (bottleneck model). We simulated sequence data along each tree using Seq-Gen [63] under a Jukes-Cantor substitution model and a strict molecular clock (*µ* = 4.6 *×* 10*^−^*^8^ substitutions/site/year), representative of *Mycobacterium tuberculosis* [29]. We varied sequence length (10, 5, and 1 Mbp) to obtain three levels of molecular signal (0.46, 0.23, and 0.046 expected substitutions per genome per year, respectively), and extracted single nucleotide polymorphisms (SNPs) using SNP-sites [64]. This yielded 24 simulation settings with 100 replicates each. Additional simulation details are provided in Supplementary Text 2.

For each simulated dataset, we re-estimated node heights in `BEAST` v1.10.4 [31] under a constant-size coalescent prior [35] and a piecewise-constant Bayesian skyline prior with ten population size groups [39]. We fixed the topology and molecular clock rate to their true values and used a Jukes-Cantor substitution model. Each analysis was repeated three times with different random seeds. We combined the chains after discarding a 10% burn-in per run and retained only analyses with effective sample sizes (ESS) above 200 for all parameters. We generated maximum clade credibility (MCC) trees with median node heights and subsampled approximately 1*^′^*000 posterior samples per analysis for use in error quantification and population size trajectory estimation. Prior specifications, SNP rescaling, MCMC settings, convergence assessment, and posterior processing are detailed in Supplementary Text 3.

We compared inferred node heights and branch lengths with their true simulated values using signed and absolute relative errors. We similarly quantified errors in effective population size and coalescence rate (1*/N_e_*), evaluated at true node heights. We summarized errors using medians and 95% highest posterior density (HPD) intervals and assessed posterior coverage of true node heights, root heights, and branch lengths. We reconstructed population size trajectories and examined the temporal distribution of branch-length and coalescence-rate errors by grouping branches according to the true height of their younger node. Time bins were 5 years wide for the constant-size and exponential growth scenarios and 1 year wide for the bottleneck scenario. To compare timing estimates under the two priors directly, we calculated pairwise tip-to-MRCA distances from MCC trees and summarized differences using sliding-window medians. We also compared lineage-through-time curves from the MCC trees. Detailed definitions of the error metrics, posterior summaries, time bins, and pairwise comparisons are provided in Supplementary Text 4.

### Analysis of real datasets

#### *Bordetella pertussis* in France (2010–2024)

We analysed 1,133 *Bordetella pertussis* whole-genome sequences collected in France between 2010 and 2024 [65]. Recombinant sites were identified and masked using Gubbins v3.4.3 [66]. We jointly inferred topology and node heights from the SNP alignment in `BEAST` v1.10.4 [31] under constant-size coalescent and GMRF skygrid priors [41], using a GTR substitution model and an uncorrelated log-normal relaxed molecular clock [67]. Ascertainment bias was corrected by including invariant site counts. The skygrid used a half-year grid over 2000–2024.

#### Emergence of the SARS-CoV-2 Alpha variant in the UK (2020)

We analysed 976 whole-genome sequences of the SARS-CoV-2 Alpha variant (B.1.1.7), subsampled across collection dates from sequences collected in the UK between 1 August and 31 December 2020 [56]. We inferred dated phylogenies under constant-size coalescent and GMRF skygrid priors in `BEAST` v1.10.4, using an HKY substitution model [68] and a strict molecular clock. The skygrid used 77 equally spaced grid points over 0.75 years.

For both empirical datasets, we ran three independent MCMC chains per prior and assessed convergence using an ESS threshold of 200 for all parameters. We generated MCC trees and subsampled 1,000 posterior trees per prior. Full dataset preparation, model specifications, MCMC settings, and posterior processing are provided in Supplementary Text 5.

#### Comparison of posterior phylogenies and downstream analyses

We compared inferred population size trajectories and pairwise tip-to-MRCA distances between priors, summarizing posterior estimates by their medians and 95% HPD intervals. For *B. pertussis*, we additionally restricted pairwise comparisons to tips sampled after 2020. For SARS-CoV-2, we estimated the exponential growth rate of the effective population size from the skygrid posterior between 31 August and 31 December 2020. We assessed topological differences using normalized Robinson–Foulds distances [69] within and between posterior samples and visualized MCC trees as tanglegrams.

To assess how demographic assumptions in phylogenetic dating affect downstream analyses, we inferred effective population size dynamics using `Skygrowth` and fitness dynamics using `Phylowave` on the MCC trees obtained under each prior. Details of the posterior comparisons and downstream analyses are provided in Supplementary Text 5.

## Data, Materials and Software Availability

All source code used in this study is publicly available on GitHub, including the code for the theoretical analysis, the simulation study and the empirical data analysis of *Bordetella pertussis* and SARS-CoV-2 Alpha.

## Acknowledgements

We thank Prof. Dr. Tanja Stadler for her hospitality, support, and the opportunity to undertake this project within her research group. N.L. acknowledges funding from the ETH fellowship.

## Author Contributions

N.L. and L.d.P. conceptualized the study; M.V.B., N.L., and L.d.P. designed the research and developed the analytical approach; M.V.B. performed the majority of the analyses, with additional analyses conducted by N.L. and J.M.; M.V.B. prepared the figures; N.L. provided primary supervision, with additional supervision and methodological guidance from L.d.P.; M.V.B. wrote the original draft; and all authors reviewed and edited the manuscript.

## Supplement

## Supplementary Text 1: Derivation of the posterior distribution of node heights

Instead of examining the impact of different tree priors on all branching times within a phylogenetic tree, we simplify the problem by focusing solely on the time to the most recent common ancestor (*t*_MRCA_) between two homochronously sampled sequences. Under the infinite sites model, the genetic distance between these two sequences is represented by the number of mutations *k* separating them. Both sequences have length *L* and evolve under a constant substitution rate *µ*. The effective population size is modeled as a function of time, *N_e_*(*t*). Combining the mutational likelihood *P* (*k | t*_MRCA_) with the coalescent density *P* (*t*_MRCA_ *| N_e_*), and treating the effective population-size history *N_e_*(*t*) as fixed, gives:

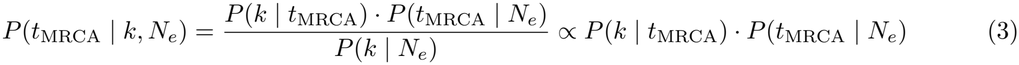

The phylogenetic likelihood function follows a Poisson process with rate *λ* = 2*µL*, representing the number of mutations over time:

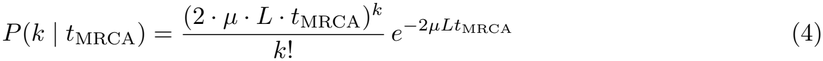

The Maximum Likelihood Estimate (MLE) of the *t*_MRCA_ under this model is 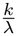. To characterize the information provided by the molecular signal independently of the coalescent prior, we first assume a flat prior on *t*_MRCA_. The posterior is then proportional to the likelihood and, after normalization, follows a Gamma distribution:

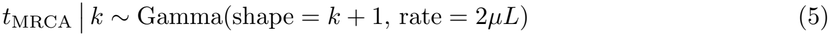

The posterior mean and variance are then 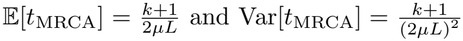. Scaling both the mutation count *k* and the rate *λ* by a factor *α >* 1 reduces the variance and thus increases the molecular signal while keeping the MLE of the *t*_MRCA_ constant. Conversely, using a scaling factor *α <* 1 decreases the molecular signal by increasing the variance.

While the flat prior provides a baseline for characterizing the mutational information alone, it does not account for population dynamics that influence coalescent times. We therefore replace it with a coalescent prior determined by the effective population size trajectory *N_e_*(*t*). Under the coalescent, *t*_MRCA_ corresponds to the waiting time until the two lineages coalesce. For a constant population size, this waiting time is exponentially distributed with rate 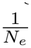. This can be generalized to a time-varying

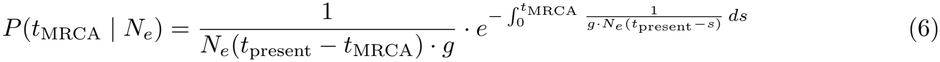

We set the generation time *g* = 1 for simplicity and omit it in the following derivations.

The first demographic model we consider is a constant population size, for which the coalescent prior is

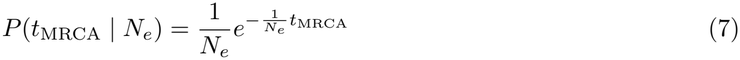

We investigate how this prior influences the posterior distribution of *t*_MRCA_ across different population sizes *N*, as well as under varying levels of molecular signal. In this special case, the posterior is again Gamma-distributed:

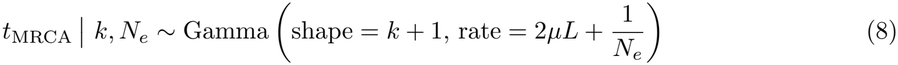

Next, we consider an exponentially growing population. With time *t* now measured backwards from the present, such that *t*_present_ = 0, the population size decreases exponentially as *N_e_*(*t*) = *N*_present_*e^−βt^*, where *β >* 0 denotes the exponential growth rate. The corresponding coalescent prior is

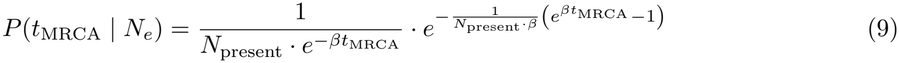

Lastly, we consider a population bottleneck, with all times measured backward from the present. The parameters Δ*t*_b*−*start_ and Δ*t*_b*−*end_ denote the more recent and older boundaries of the bottleneck, respectively, such that Δ*t*_b*−*start_ *<* Δ*t*_b*−*end_. The population size is modeled as

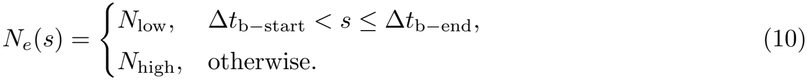

The corresponding coalescent prior is

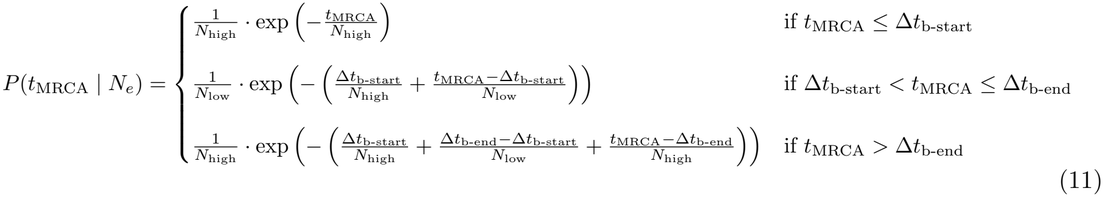

We relate the theoretical results to four biologically plausible levels of molecular signal, expressed as expected mutations per genome per year. The highest level, 50, serves as an upper bound for rapidly evolving RNA viruses. For comparison, the 29*^′^*903 bp Wuhan-Hu-1 reference genome of SARS-CoV-2 [1] and a substitution rate of approximately 10*^−^*^3^ per site per year imply about 30 mutations per genome per year [2, 3]. We use 5 mutations per analysed sequence per year to represent highly variable viral genes or regions. Human *Influenza A* (H3N2) HA1 with a rate of approximately 5 *·* 10*^−^*^3^ subs/site/yr across roughly 990 sites provides one example [4, 5]. Similarly, the full HA coding region of human *Influenza A* (H1N1), at approximately 1*^′^*720 sites and an estimated rate of 3.3 *·* 10*^−^*^3^ subs/site/yr, accumulates about 5.6 substitutions per year [6]. For slowly evolving bacterial pathogens, we use 0.5 mutations per genome per year as an intermediate illustrative value. Published estimates for *Mycobacterium tuberculosis* of approximately 4.6*·*10*^−^*^8^ subs/site/yr across a 4.4-million-base-pair genome imply about 0.20 substitutions per year [7, 8]. Estimates for *Bordetella pertussis* of 2.24 *·* 10*^−^*^7^ per site per year across a 4.1-million-base-pair reference genome imply about 0.92 substitutions per year [9, 10]. Finally, we use 0.05 mutations per analysed sequence per year to approximate analyses restricted to a small portion of a bacterial genome. All molecular signal levels were generated by varying the scaling parameter *α* while keeping the MLE of the *t*_MRCA_ under the flat prior constant.

To quantify the influence of the coalescent prior on the posterior distribution of *t*_MRCA_, we compare the posterior under each coalescent prior with the posterior under the flat prior using median shifts and the Wasserstein-1 distance. We consider both the absolute and relative difference in posterior medians to provide both an absolute measure of the shift in *t*_MRCA_ in units of time and a scale-free measure of the relative shift:

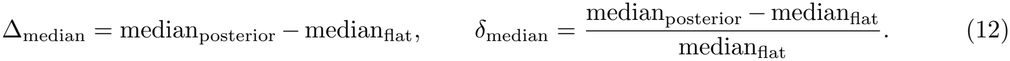

Medians were obtained by interpolating the cumulative-trapezoidal CDFs of the distributions, normalized to integrate to 1, at a cumulative probability of 0.5. Since for a constant population size, the posteriors under the flat and coalescent priors are both gamma distributed with shape parameter *k*+1, their medians scale inversely with their rates. Their relative median shift can therefore be calculated analytically:

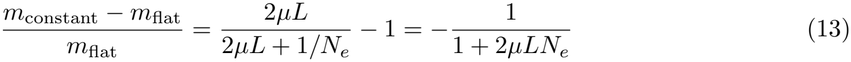

The Wasserstein-1 *W*_1_ distance [11], also known as the Earth Mover’s Distance, additionally captures differences in the overall distributions. *W*_1_ was computed on the same normalized distributions used to calculate the median shifts as weighted samples on the *t*_MRCA_ grid.

## Supplementary Text 2: Simulating trees based on different population size models

We used four population size models: a constant population size model (*N_e_* = 1*^′^*000), two exponential growth models, and a bottleneck model. The exponential growth models were defined by *N_e_*(*t*) = *N_e_*(*t*_0_) *e^−βt^*, where *t*_0_ = 0 is the present and *t* increases into the past. We set *N_e_*(*t*_0_) = 2*^′^*000 and *β* = 0.01 or *β* = 0.02 for slow and fast exponential growth, respectively. In both exponential growth models, the minimum population size was set to *N* = 10 and kept constant further into the past. The bottleneck model uses *N*_high_ = 1*^′^*000 and *N*_low_ = 100, with the bottleneck occurring from 20 to 23 years before the present (*t* = [20, 23]).

Tree simulations were performed in `ReMASTER` v2.7.4 [12], run with `BEAST` 2 v2.7.4 [13]. For each one, we simulated both heterochronous samples, with sampling intensity proportional to population size, and homochronous sampling with 250 tips sampled at the present (*t* = 0). Heterochronous sampling was restricted to the last 100 years for the constant-size and exponential growth models and to the last 30 years for the bottleneck model. It was implemented using one-year piecewise-constant sampling rates, normalized to give 250 tips in expectation across the full sampling window. For each population size model and sampling scheme, we simulated 100 trees, yielding a total of 800 trees.

To evaluate the impact of the population model under different levels of molecular signal, we simulated sequence data along the generated trees with three sequence lengths: 10*^′^*000*^′^*000 bp, 5*^′^*000*^′^*000 bp, and 1*^′^*000*^′^*000 bp, corresponding to high, medium, and low molecular signal, respectively. Simulations were performed using Seq-Gen [14] under a Jukes-Cantor substitution model and a strict molecular clock with rate *µ* = 4.6*×*10*^−^*^8^ substitutions/site/year, chosen to be representative of *Mycobacterium tuberculosis* [7]. Single nucleotide polymorphisms (SNPs) were extracted using SNP-sites [15], retaining only mutated sites. Table S3 reports the resulting SNP counts by population model, sampling scheme, and signal level. The medium-signal setting approximates bacterial pathogens such as *M. tuberculosis* and *Bordetella pertussis*, the high- and low-signal settings represent twice and one fifth of that signal, respectively. The low-signal setting could also represent an analysis restricted to part of a bacterial genome.

In total, this resulted in 24 datasets, combining the four demographic models, three levels of molecular signal, and two sampling settings. For each parameter and model combination we simulated 100 replicates.

## Supplementary Text 3: Reestimating node heights in BEAST on simulated trees

To evaluate whether incorrectly assuming a constant population size introduces bias in time-calibrated tree estimation, we re-estimated node heights for each simulated tree under two coalescent priors: a constant-size coalescent prior [16] and a piecewise-constant skyline prior (using the Bayesian skyline plot implementation [17]). In both cases, the topology was fixed to the truth and only node heights were re-estimated. Analyses were performed in `BEAST` v1.10.4 [18]. We used a Jukes-Cantor substitution model with the molecular clock rate fixed to the truth. Since analyses were performed on SNP alignments rather than full alignments, the base substitution rate (*µ* = 4.6 *×* 10*^−^*^8^ subs/site/yr) was rescaled according to the proportion of SNP sites:

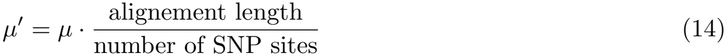

For the constant-size coalescent prior, the population size was initialized at 1*^′^*000 and assigned a lognormal prior (*µ* = 0, *σ* = 4). Chains were run for 30*^′^*000*^′^*000 steps. For the skyline coalescent prior, we used ten population size groups, with coalescent events equally distributed among them. Each group was initialized with population size at 1*^′^*000 and assigned the same lognormal prior (*µ* = 0, *σ* = 4). Because of the increased complexity of the skyline model, chain lengths were adapted per scenario, ranging from 50*^′^*000*^′^*000 to 300*^′^*000*^′^*000 steps for homochronous sampling and from 80*^′^*000*^′^*000 to 200*^′^*000*^′^*000 steps for heterochronous sampling. Longer chains were required for scenarios with lower molecular signal or more complex population dynamics, such as the bottleneck model.

In all analyses, 10*^′^*000 states were sampled per run. Each analysis was repeated three times with different random seeds. Log and tree files from the three replicates were combined using `LogCombiner` [19], applying a 10% burn-in to each file. Convergence was assessed on the combined chains by computing effective sample sizes (ESS) using the *checkESS* function from the `BEAST`io [20] package. Only analyses for which all combined ESS values exceeded 200 were retained. Under heterochronous sampling, 90– 100 runs per setting passed the ESS checks, except for the low-signal bottleneck setting, for which only 71 runs passed. Table S4 reports the exact counts retained for analysis. Posterior trees were summarized with `TreeAnnotator` [21] to obtain the maximum clade credibility (MCC) tree with median node heights. Finally, the combined chains were subsampled to approximately 1*^′^*000 posterior samples using `LogCombiner` for use in error quantification and population size trajectory estimation.

## Supplementary Text 4: Post-processing and error quantification

### Per-node error computation and summarization

For each replicate that passed the ESS filter, node heights and branch lengths were compared between the true simulated tree and the posterior distribution estimated by `BEAST`. Because the topology was fixed throughout inference, nodes in simulated and posterior trees were matched by preorder traversal position. For each posterior sample *s* and each node *k*, the relative errors in node height *h_k,s_* and branch length *l_k,s_* were calculated as

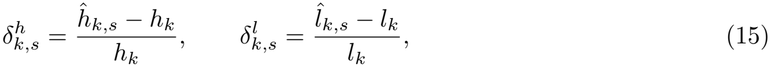

where *ĥ_k,s_* and *l̂_k,s_* denote the estimated node height and branch length, respectively, and *h_k_* and *l_k_* are their corresponding true simulated values. Because the root node has no incoming branch, it was excluded from branch-length error calculations. For branch-level quantities, each branch was associated with its starting point, defined as the true height of its child node. This convention was used both for evaluating effective population size and coalescent-rate errors and for assigning branch-length errors to time bins.

Errors in effective population size *N_e_* and coalescence rate 1*/N_e_* were computed analogously at each node, using the true node height as the evaluation point. For the constant-size coalescent model, a single population size is inferred and applied uniformly across the tree. For the skyline model, coalescent events are distributed as evenly as possible across ten groups, with any remainder allocated one event at a time to the groups closest to the present. Group boundaries are derived from the posterior tree topology for each posterior sample and replicate, yielding a piecewise-constant *N_e_* trajectory. The coalescence rate 1*/N_e_* was included because it enters directly into the coalescent likelihood, whereas *N_e_* affects the likelihood non-linearly, making the rate a more readily interpretable measure of the impact of population size misspecification on coalescent time estimation.

For each node and each replicate, the median and 95% highest posterior density (HPD) interval were computed over approximately 1*^′^*000 posterior samples for each error metric. In addition to signed relative errors, absolute relative errors were computed to quantify the magnitude of error, independent of direction. Posterior interval coverage was assessed for node heights, root heights and branch lengths by recording whether the true simulated value fell within the 95% HPD of the posterior samples for each node and replicate. Beyond per-node summaries, per-replicate summaries were computed both over all individual branch lengths and for the tree length (sum of all branch lengths) with the median and 95% HPD calculated within each replicate separately before aggregation.

### Population size trajectories and skyline change points

Inferred population size trajectories were summarized by evaluating the posterior population size on a time grid of 1*^′^*000 equally spaced points spanning *t* = [0, 500] years before present, the time period in which population size is still changing with the skygrid, at 0.5-year intervals, using the same piecewise-constant evaluation as described above. The pointwise median and 95% HPD were computed at each time point across all replicates and posterior samples. Per-replicate summaries were additionally stored, including the median and 95% HPD for each of the ten skyline groups and the inferred group boundaries, enabling visualization of estimated skyline change points and replicate level variability in the inferred trajectories.

### Time-binned error summaries

To assess how estimation errors vary over time, errors were summarized within bins of true simulated time. Each branch was assigned to a bin according to the true height of its younger node, i.e. the point closer to the present. The true and estimated population sizes used for the population size errors were evaluated at this same time point. Bins of fixed width Δ*t* were defined over the interval *t* = [0*, t*_max_], with a final bin collecting all nodes older than *t*_max_. Bin widths and cutoffs were chosen per population model to cover the relevant sampling period: a 5-year bin width with *t*_max_ = 100 years was used for the exponential growth and constant-size scenarios, covering the full 100-year sampling window, while a 1-year bin width with *t*_max_ = 50 years was used for the bottleneck scenario, covering the 30-year sampling window with additional resolution around the bottleneck period. For each bin, all error values from all posterior samples across all replicates were pooled and the median and 95% HPD intervals were computed, separately for each population model, molecular signal level, and sampling scheme. Per-tree summaries were additionally computed, with the median and 95% HPD calculated within each replicate and bin separately, enabling visualization of replicate level variability around the overall trend.

### Pairwise tip distances and lineage-through-time curves

To compare the estimated node heights under the skyline and constant-size coalescent models directly, the distance from each pair of tips to their most recent common ancestor (MRCA) was computed from the MCC summary trees. For a given tip pair, the distance from each tip to their MRCA was obtained as the median MRCA node height minus the tip’s known sampling time, with 95% HPD bounds derived from the MRCA height HPD interval. This was computed for all tip pairs under both models, and the absolute and relative differences between the two were recorded per pair. The relative difference was defined as (*d̂*_const_ − *d̂*_sky_)/*d̂*_sky_, where *d̂*_const_ and *d̂*_sky_ are the median tip-to-MRCA distances under the constant-size coalescent and skyline models, respectively. To summarize trends across the large number of tip pairs, pairs were sorted by their skyline distance, and sliding-window medians were calculated for both models and their relative difference. Window sizes were chosen according to the number of tip pairs within the time range shown: 100*^′^*000 pairs for the full-timescale plots and 20*^′^*000 and 10*^′^*000 pairs for the respective zoomed-in bottleneck views. For visual clarity, these medians were overlaid on scatter plots of 5*^′^*000 randomly sampled tip pairs.

Lineage-through-time (LTT) curves were generated from the MCC summary trees by recording the number of lineages as a step function of time before present, with steps at each internal node height (coalescent event) and at sampling times. Each step function was evaluated at 0.5-year intervals and the pointwise median was computed across all trees within each scenario.

## Supplementary Text 5: Analysis of real datasets

### *Bordetella pertussis* in France (2010 - 2024)

We used the whole-genome multiple sequence alignment of *Bordetella pertussis* isolates collected by the National Reference Center for Whooping Cough and Other Bordetella Infections in France, as provided by Bouchez et al. [22], filtering to sequences collected between 2010 and 2024. This yielded 1*^′^*133 sequences, with associated sampling times and genotype information (pertussis toxin promoter ptxP and fimbriae 3 gene). From the alignment, recombinant sites were identified and masked using Gubbins v3.4.3 [23] with `IQ-TREE` v2.4.0 as the tree builder (fast mode with a Jukes-Cantor model for the first iteration, full mode with a GTR model for subsequent ones), a minimum of 3 SNPs per recombination block, and up to 20 iterations.

We estimated time-calibrated phylogenies under a constant-size coalescent prior and a piecewise-constant GMRF skygrid prior [24] in `BEAST` v1.10.4 [18], using a GTR substitution model with a Dirichlet prior on both GTR rates and frequencies. An uncorrelated log-normal relaxed clock [25] was used, with an exponential prior (mean 1*/*3) on the standard deviation of the rate variation. The mean clock rate was assigned a CTMC scale prior and initialized at 3 *×* 10*^−^*^7^ subs/site/yr. Ascertainment bias correction was applied by providing invariant site counts to `BEAST` as constant pattern weights. Topology and node heights were jointly estimated from the SNP alignment. For the constant-size coalescent prior, a single effective population size was inferred with a log-normal prior (*µ* = 0, *σ* = 4). For the skygrid prior, 48 equally spaced grid points, with the first falling in 2000 and the last in 2024, were used to define 49 population size intervals of half a year each. Log population sizes were initialized at 1.0 and a gamma prior (shape 0.001, scale 1‘000) was placed on the precision parameter, initialized at 0.1. Both analyses were repeated three times with different random seeds, with each replicate stopped after 360 hours. Log and tree files were combined using `LogCombiner` [19] with a 10% burn-in applied to each replicate, yielding combined chains of approximately 1.5 *×* 10^9^ posterior samples for the skygrid and constant-size coalescent analyses, respectively. Convergence was assessed using Tracer v1.7.2 [26], requiring all parameters to achieve an ESS above 200. MCC summary trees were generated using `TreeAnnotator` [21], with node heights set to those of the sampled tree with the highest clade credibility (--heights keep). The combined posterior was subsampled to 1*^′^*000 trees using `LogCombiner` for downstream analyses.

### Emergence of the SARS-CoV-2 Alpha variant in the UK (2020)

The second dataset represents the emergence of the SARS-CoV-2 lineage B.1.1.7, also known as the Alpha variant of concern. We obtained whole-genome alignments from Hill et al. [27], with the data restricted to Alpha variant sequences sampled in the UK between 1 August and 31 December 2020, and subsampled across collection dates to obtain 976 sequences. Hill et al. estimated the time to the most recent common ancestor of the Alpha clade as 28 August 2020 (95% HPD: 15 August–9 September 2020) [27].

Time-calibrated phylogenies were estimated in `BEAST` v1.10.4 [18] under constant-size coalescent and piecewise-constant GMRF skygrid priors [24]. Both analyses used an HKY substitution model [28], with a log-normal prior (*µ* = 1.0, *σ* = 1.25) on the transition/transversion rate ratio *κ* and a Dirichlet prior on nucleotide frequencies. A strict molecular clock was used, with a CTMC scale prior on the clock rate, initialized at 1.0 subs/site/yr. Under the constant-size coalescent prior, a single population size was inferred with a gamma prior (shape 0.001, scale 1*^′^*000). The skygrid used 77 equally spaced grid points over a cutoff of 0.75 years, defining 78 population-size parameters. Log population sizes were initialized at 1.0, and the precision parameter was initialized at 0.1 with a gamma prior (shape 0.001, scale 1*^′^*000). Both analyses were repeated three times with different random seeds, and a chain length of 100*^′^*000*^′^*000 sampled every 10*^′^*000 iterations. Convergence was assessed in Tracer v1.7.2 [26], with an effective sample size (ESS) above 200 required for every parameter. MCC summary trees were generated and posterior trees subsampled as described for *B. pertussis*.

### Comparison of skygrid and constant-size coalescent posterior phylogenies

Population size trajectories were summarized from the combined posterior log files, computing the point-wise median and 95% HPD interval across all posterior samples for both models. To estimate the growth rate of the SARS-CoV-2 effective population size, we fitted an exponential model to the skygrid trajectory from 31 August to 31 December 2020. For each posterior sample, we performed a log-linear regression of population size against time and took the slope as the per sample growth-rate estimate *β*. We computed the median and 95% HPD interval across posterior samples and used these to estimate the effective reproduction number *R_t_*, assuming *R_t_* = 1 + *βT*, where *T* is the generation time interval, assumed to be 6.5 days [29].

To compare branch lengths between the two models, the distance between each pair of tips to their MRCA was computed across 1*^′^*000 subsampled posterior trees for both models. For each tip pair, distances were summarized as median and 95% HPD, and absolute and relative differences between the two models were recorded. To specifically investigate the impact of the pandemic period on *B. pertussis*, this analysis was additionally restricted to tips sampled after 2020. To summarize trends across the large number of tip pairs, pairs were sorted by their skygrid median distance and a sliding window median was computed. Window sizes were chosen according to the number of tip pairs within the time range shown: 1*^′^*000 and 500 pairs for *B. pertussis* and 50*^′^*000 pairs for SARS-CoV-2. These medians were plotted alongside a random subsample of 5*^′^*000 tip pairs.

Robinson–Foulds (RF) distances [30] were calculated between all pairs of trees within each posterior and between the two posteriors, using 1*^′^*000 subsampled trees per model. Distances were normalized by the maximum RF distance for rooted binary trees: 2*^′^*262 for the 1*^′^*133-tip *B. pertussis* trees and 1*^′^*948 for the 976-tip SARS-CoV-2 trees. We compared the resulting distributions to assess how tree topology varied within and between the two posterior samples.

Finally, maximum clade credibility (MCC) trees were displayed as tanglegrams, with corresponding tips connected by name. For *B. pertussis*, branches were colored by the combination of ptxP allele and fimbriae 3 serotype, inferred at internal nodes using Fitch parsimony [31]. For SARS-CoV-2, clusters were identified on the skygrid MCC tree using PhyCLIP [32] and their colors transferred to the corresponding tips in the constant-size MCC tree.

### Example of downstream analyses on MCC trees

To investigate the impact of different tree priors on downstream analysis, we ran two common types of analyses that use timed trees as input: `Skygrowth` (estimation of effective population size dynamics) and `Phylowave` (estimation of fitness dynamics). For `Skygrowth`, we estimated the effective population size, allowing for two changes per year (*B. pertussis*), or 50 changes per year (SARS-CoV-2). The smoothing parameter was set to 0.1. For `Phylowave`, we used a timescale of 2 years (*B. pertussis*) or 2 weeks (SARS-CoV-2), and time windows of 0.5 years (*B. pertussis*) or 1 month (SARS-CoV-2).

## Supplementary Tables

**Supplementary Table S1:** Absolute relative root height errors under heterochronous sampling. Values are medians with 95% HPD intervals over all replicate posterior medians. Relative differences between root height error medians were calculated for each replicate before summarization. Figure 2c and d visualize these values for the uniform and fast exponential growth population model, Figure 3c for the bottleneck model. The true root height of the simulated genealogies is given for reference (median and 95% HPD interval across replicates).

| **Population model** | **Mut. Signal** | **Const. coal. rel. error.** | **Skyline rel. error** | **Rel. diff.** | **True root height** |
|---|---|---|---|---|---|
| Uniform | Low | 0.12 [0.04, 0.27] | 0.11 [0.04, 0.27] | 0.00 [−0.11, 0.13] | 1′735 [574, 4′351] |
| Uniform | Medium | 0.11 [0.02, 0.34] | 0.10 [0.02, 0.33] | 0.00 [−0.07, 0.07] | 1′735 [574, 4′351] |
| Uniform | High | 0.10 [0.02, 0.35] | 0.10 [0.02, 0.35] | 0.00 [−0.07, 0.07] | 1′755 [574, 4′606] |
| Slow exp. growth | Low | 0.14 [0.05, 0.26] | 0.09 [0.06, 0.16] | 0.55 [−0.48, 1.15] | 358 [258, 442] |
| Slow exp. growth | Medium | 0.04 [0.03, 0.11] | 0.04 [0.03, 0.10] | 0.11 [−0.33, 0.41] | 358 [258, 442] |
| Slow exp. growth | High | 0.03 [0.02, 0.07] | 0.03 [0.02, 0.06] | 0.11 [−0.24, 0.26] | 358 [258, 442] |
| Fast exp. growth | Low | 0.25 [0.07, 0.44] | 0.11 [0.07, 0.23] | 1.07 [−0.36, 2.31] | 217 [177, 256] |
| Fast exp. growth | Medium | 0.06 [0.03, 0.17] | 0.05 [0.03, 0.13] | 0.32 [−0.41, 0.83] | 215 [177, 256] |
| Fast exp. growth | High | 0.04 [0.02, 0.11] | 0.04 [0.02, 0.09] | 0.20 [−0.38, 0.50] | 216 [186, 264] |
| Bottleneck | Low | 0.13 [0.05, 0.49] | 0.14 [0.05, 0.51] | −0.06 [−0.21, 0.06] | 1′736 [763, 4′639] |
| Bottleneck | Medium | 0.15 [0.02, 0.43] | 0.15 [0.02, 0.44] | −0.02 [−0.14, 0.02] | 1′757 [761, 4′589] |
| Bottleneck | High | 0.14 [0.02, 0.46] | 0.14 [0.02, 0.46] | −0.02 [−0.10, 0.01] | 1′780 [761, 4′589] |

**Supplementary Table S2:** Absolute relative branch length errors under heterochronous sampling. Values are medians with 95% HPD intervals over all replicate posterior medians. Relative differences between root height error medians were calculated for each replicate before summarization. Figure 2e and f visualize these values for the uniform and fast exponential growth population model, Figure 3d for the bottleneck model. Coverage is the percentage of branch-length 95% HPD intervals containing the true branch length.

| **Population model** | **Mut. signal** | **Const. coal. rel. error** | **Skyline rel. error** | **Rel. diff.** | **Const. coal. coverage** | **Skyline coverage** |
|---|---|---|---|---|---|---|
| Uniform | Low | 0.47 [0.45, 0.49] | 0.48 [0.45, 0.50] | −0.01 [−0.03, 0.01] | 94.6% | 93.6% |
| Uniform | Medium | 0.30 [0.27, 0.32] | 0.30 [0.27, 0.31] | −0.01 [−0.01, 0.01] | 94.2% | 93.8% |
| Uniform | High | 0.22 [0.21, 0.24] | 0.22 [0.21, 0.25] | 0.00 [−0.01, 0.01] | 94.2% | 94.0% |
| Slow exp. growth | Low | 0.49 [0.46, 0.51] | 0.49 [0.46, 0.51] | 0.00 [−0.03, 0.02] | 94.0% | 93.6% |
| Slow exp. growth | Medium | 0.31 [0.29, 0.32] | 0.31 [0.29, 0.33] | 0.00 [−0.02, 0.02] | 93.9% | 93.9% |
| Slow exp. growth | High | 0.23 [0.22, 0.24] | 0.23 [0.22, 0.24] | 0.00 [−0.02, 0.01] | 94.2% | 94.3% |
| Fast exp. growth | Low | 0.52 [0.50, 0.55] | 0.51 [0.49, 0.54] | 0.02 [−0.01, 0.05] | 93.2% | 93.6% |
| Fast exp. growth | Medium | 0.35 [0.33, 0.37] | 0.34 [0.32, 0.37] | 0.01 [−0.01, 0.04] | 93.4% | 93.7% |
| Fast exp. growth | High | 0.27 [0.25, 0.28] | 0.26 [0.25, 0.28] | 0.01 [−0.01, 0.02] | 93.8% | 94.1% |
| Bottleneck | Low | 0.55 [0.53, 0.58] | 0.51 [0.48, 0.54] | 0.07 [0.03, 0.12] | 93.4% | 93.0% |
| Bottleneck | Medium | 0.38 [0.36, 0.40] | 0.34 [0.32, 0.37] | 0.10 [0.04, 0.14] | 93.6% | 93.2% |
| Bottleneck | High | 0.30 [0.27, 0.31] | 0.27 [0.25, 0.29] | 0.09 [0.05, 0.15] | 93.8% | 93.4% |

**Supplementary Table S3:** Number of SNPs in simulated alignments. Values are the mean *±* standard deviation across 100 replicates per setting. Each alignment was analysed under both the constant-size coalescent and skygrid priors.

| **Sampling** | **Population model** | **Low signal**<sup>†</sup> | **Medium signal**<sup>†</sup> | **High signal**<sup>†</sup> |
|---|---|---|---|---|
| Heterochronous | Constant-size | 696 ± 154 | 3′482 ± 773 | 6′954 ± 1′529 |
|  | Slow exp. growth | 414 ± 26 | 2′072 ± 107 | 4′145 ± 209 |
|  | Fast exp. growth | 295 ± 23 | 1′468 ± 86 | 2′940 ± 144 |
|  | Bottleneck | 566 ± 136 | 2′836 ± 666 | 5′664 ± 1′355 |
| Homochronous | Constant-size | 569 ± 121 | 2′850 ± 631 | 5′705 ± 1′226 |
|  | Slow exp. growth | 399 ± 29 | 2′027 ± 100 | 4′041 ± 193 |
|  | Fast exp. growth | 313 ± 18 | 1′550 ± 68 | 3′115 ± 133 |
|  | Bottleneck | 510 ± 127 | 2′543 ± 622 | 5′096 ± 1′248 |

<sup>†</sup> Mean ± standard deviation

**Supplementary Table S4:** Number of successful phylogenetic `BEAST` inferences under both constant-size coalescent and skyline priors by sampling scheme, population model, and level of molecular signal. A successful inference is defined as one where all parameters have an effective samples size (ESS) of more than 200 after combining three chains and discarding 10% burn-in from each.

| **Sampling scheme** | **Population model** | **molecular signal** | **Successful runs** |
|---|---|---|---|
| Heterochronous | Bottleneck | High | 97 |
| Heterochronous | Bottleneck | Medium | 94 |
| Heterochronous | Bottleneck | Low | 71 |
| Heterochronous | Fast exp. growth | High | 100 |
| Heterochronous | Fast exp. growth | Medium | 99 |
| Heterochronous | Fast exp. growth | Low | 98 |
| Heterochronous | Slow exp. growth | High | 100 |
| Heterochronous | Slow exp. growth | Medium | 100 |
| Heterochronous | Slow exp. growth | Low | 100 |
| Heterochronous | Constant-size | High | 98 |
| Heterochronous | Constant-size | Medium | 100 |
| Heterochronous | Constant-size | Low | 100 |
| Homochronous | Bottleneck | High | 80 |
| Homochronous | Bottleneck | Medium | 76 |
| Homochronous | Bottleneck | Low | 56 |
| Homochronous | Fast exp. growth | High | 91 |
| Homochronous | Fast exp. growth | Medium | 97 |
| Homochronous | Fast exp. growth | Low | 91 |
| Homochronous | Slow exp. growth | High | 97 |
| Homochronous | Slow exp. growth | Medium | 96 |
| Homochronous | Slow exp. growth | Low | 90 |
| Homochronous | Constant-size | High | 81 |
| Homochronous | Constant-size | Medium | 66 |
| Homochronous | Constant-size | Low | 51 |

## Supplementary Figures

**Supplementary Figure S1:**
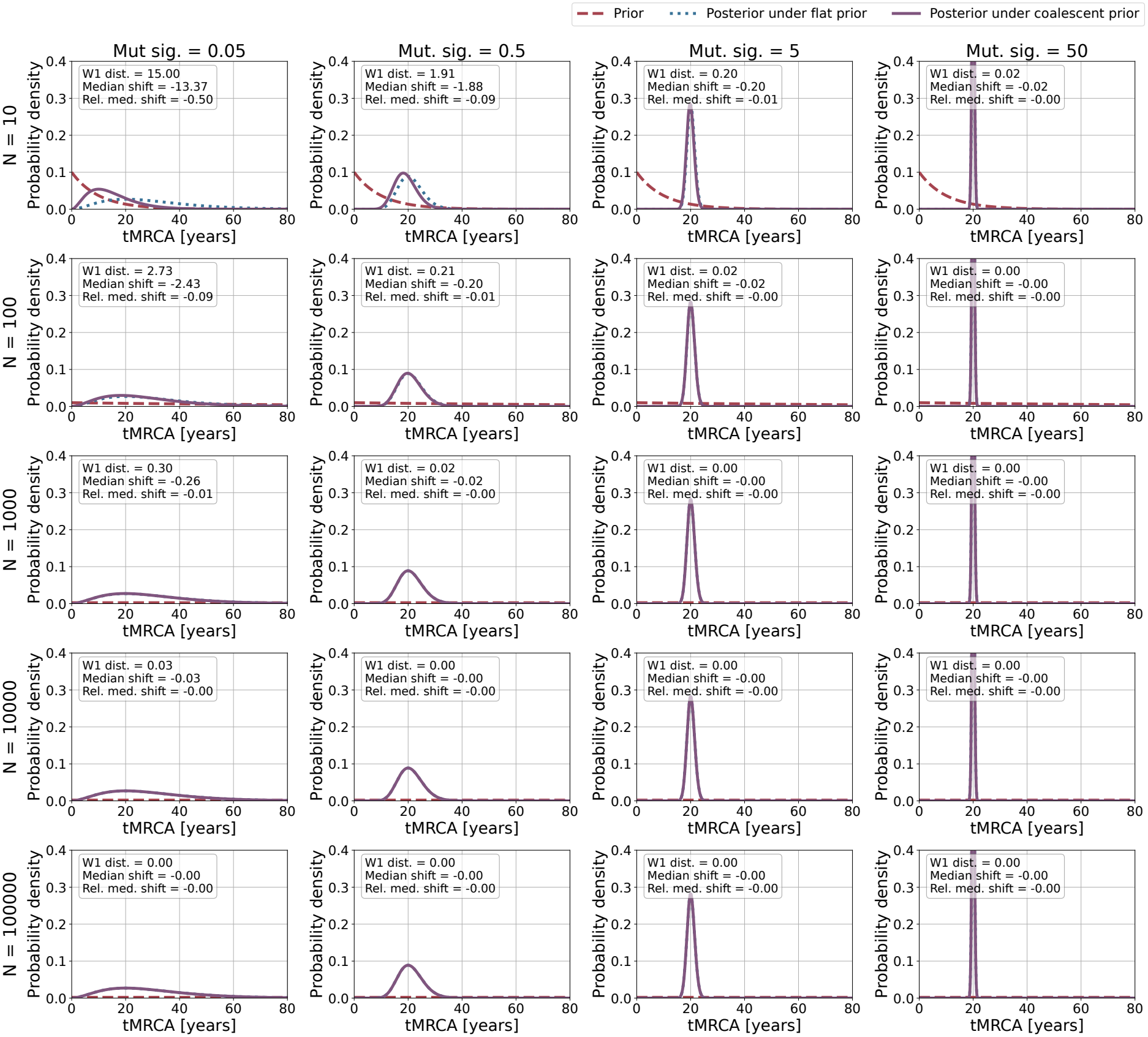
Impact of a constant-size coalescent prior on *t*_MRCA_ estimation across population size and molecular signal. Probability densities of the coalescent prior (red, dashed), and posterior for the *t*_MRCA_ of two sequences under a flat prior (blue, dotted) and a constant-size coalescent prior (purple, solid). The baseline posterior under a flat prior is obtained by normalizing the likelihood over *t*_MRCA_. Rows show increasing effective population size *N* from top to bottom, and columns increasing molecular signal from 0.05 to 50 mutations per genome per year. Each panel reports the first Wasserstein distance (*W*_1_), the median and relative median shift between the posterior and the likelihood-only distribution, quantifying the influence of the coalescent prior. Panels correspond to the parameter combinations summarized in Figure 1b. Note that the prior (red, dashed) is identical for each column in a row (invariant to molecular signal) and the posterior under a flat prior is identical for each row in a column (invariant to population size).

**Supplementary Figure S2:**
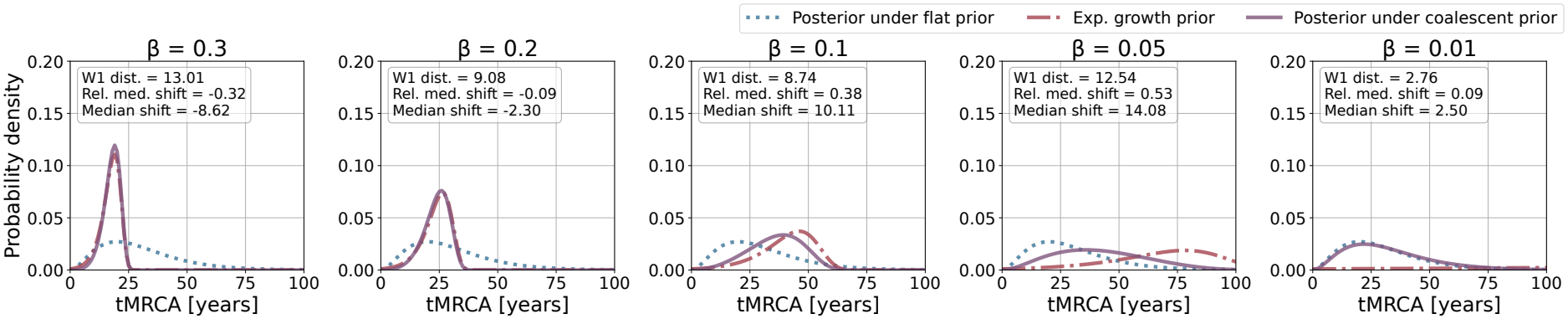
Impact of an exponential growth coalescent prior on *t*_MRCA_ estimation across growth rates. Probability densities of the coalescent prior (red, dashed), and posterior for the *t*_MRCA_ of two sequences under a flat prior (blue, dotted) and an exponential growth coalescent prior (purple, solid). All panels assume a molecular signal of 0.05 mutations per genome per year and correspond to the red curve in Figure 1c. The present-day population size is fixed at *N*_present_ = 1*^′^*000, with population size decreasing backward in time according to the growth rate *β*. Growth rates decrease from left to right. Very high growth rates concentrate coalescent probability closer to the present, whereas lower growth rates shift coalescent probability further into the past. Each panel reports the first Wasserstein distance (*W*_1_), the median shift, and the relative median shift between the posterior and likelihood-only distribution, quantifying the influence of the coalescent prior.

**Supplementary Figure S3:**
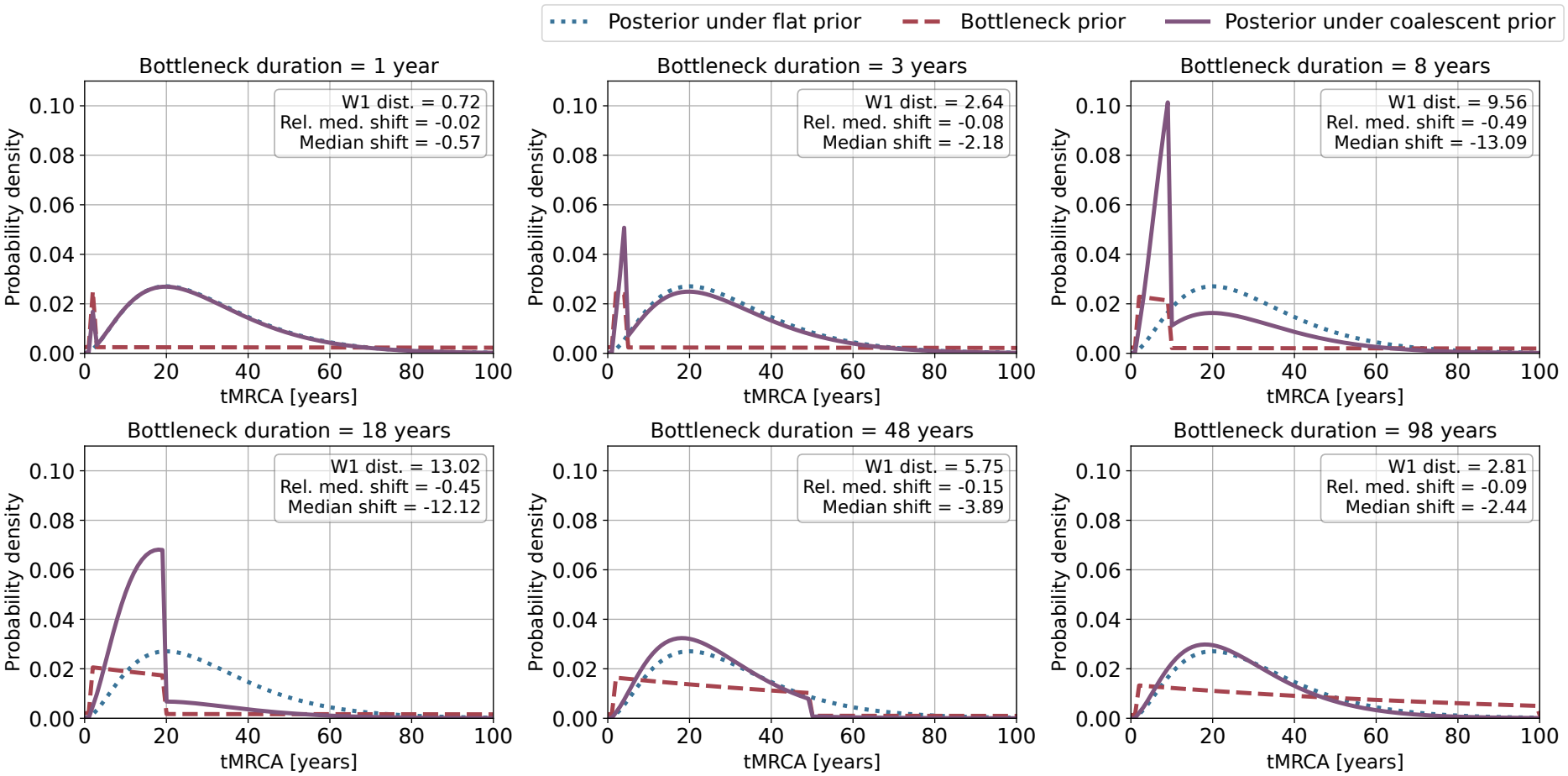
Impact of a bottleneck coalescent prior on *t*_MRCA_ estimation across bottleneck durations. Probability densities of the coalescent prior (red, dashed), and posterior for the *t*_MRCA_ of two sequences under a flat prior (blue, dotted) and a bottleneck coalescent prior (purple, solid). All panels assume a molecular signal of 0.05 mutations per genome per year and correspond to the red curve in Figure 1d. The bottleneck begins 2 years in the past, with population size reduced from *N* = 1*^′^*000 to *N* = 100 during the bottleneck and returning to *N* = 1*^′^*000 before and after it. Bottleneck duration increases from left to right. Short bottlenecks introduce a secondary mode in the posterior within the bottleneck interval. As the bottleneck duration increases, more prior probability mass is concentrated in this interval, causing the secondary mode to become dominant and the posterior to increasingly resemble that under a constant-size coalescent prior with a smaller population size. Each panel reports the first Wasserstein distance (*W*_1_), median shift, and relative median shift between the posterior and likelihood-only distributions, quantifying the influence of the coalescent prior.

**Supplementary Figure S4:**
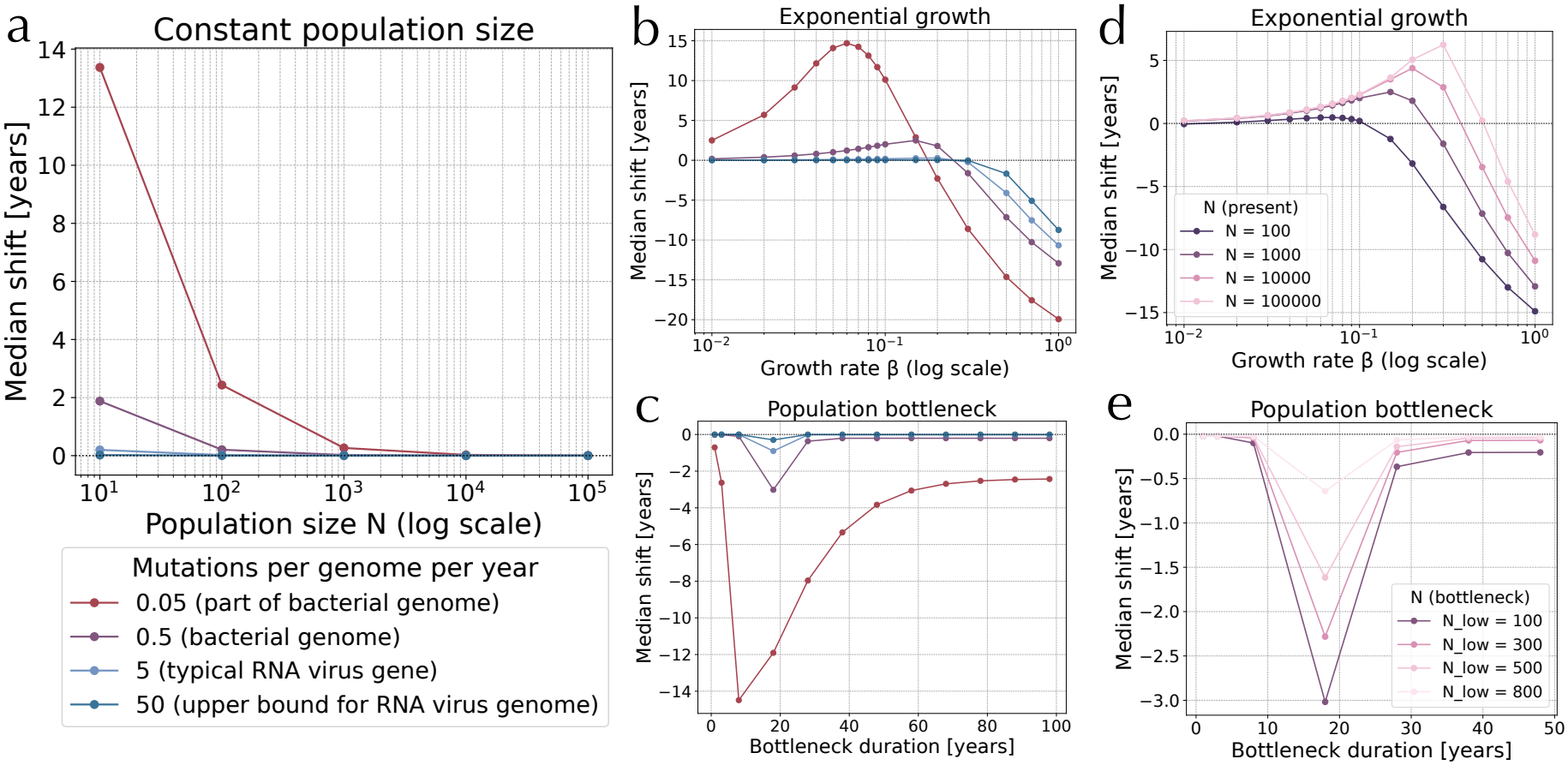
Summary of absolute median shifts in *t*_MRCA_ induced by different coalescent priors. This figure corresponds to Figure 1b–f, but shows the shift in posterior median *t*_MRCA_ relative to the flat-prior baseline in years rather than as a relative shift. The expected *t̂*_MRCA_ based on the molecular signal alone was fixed at 20 years in the past. Additional parameters were fixed as follows: *N*_present_ = 1′000 in panel (b), a bottleneck starting 2 years in the past with a bottleneck population size of 100 in panel (c), and a molecular signal of 0.5 and 0.05 mutations per genome per year in panels (d) and (e), respectively.

**Supplementary Figure S5:**
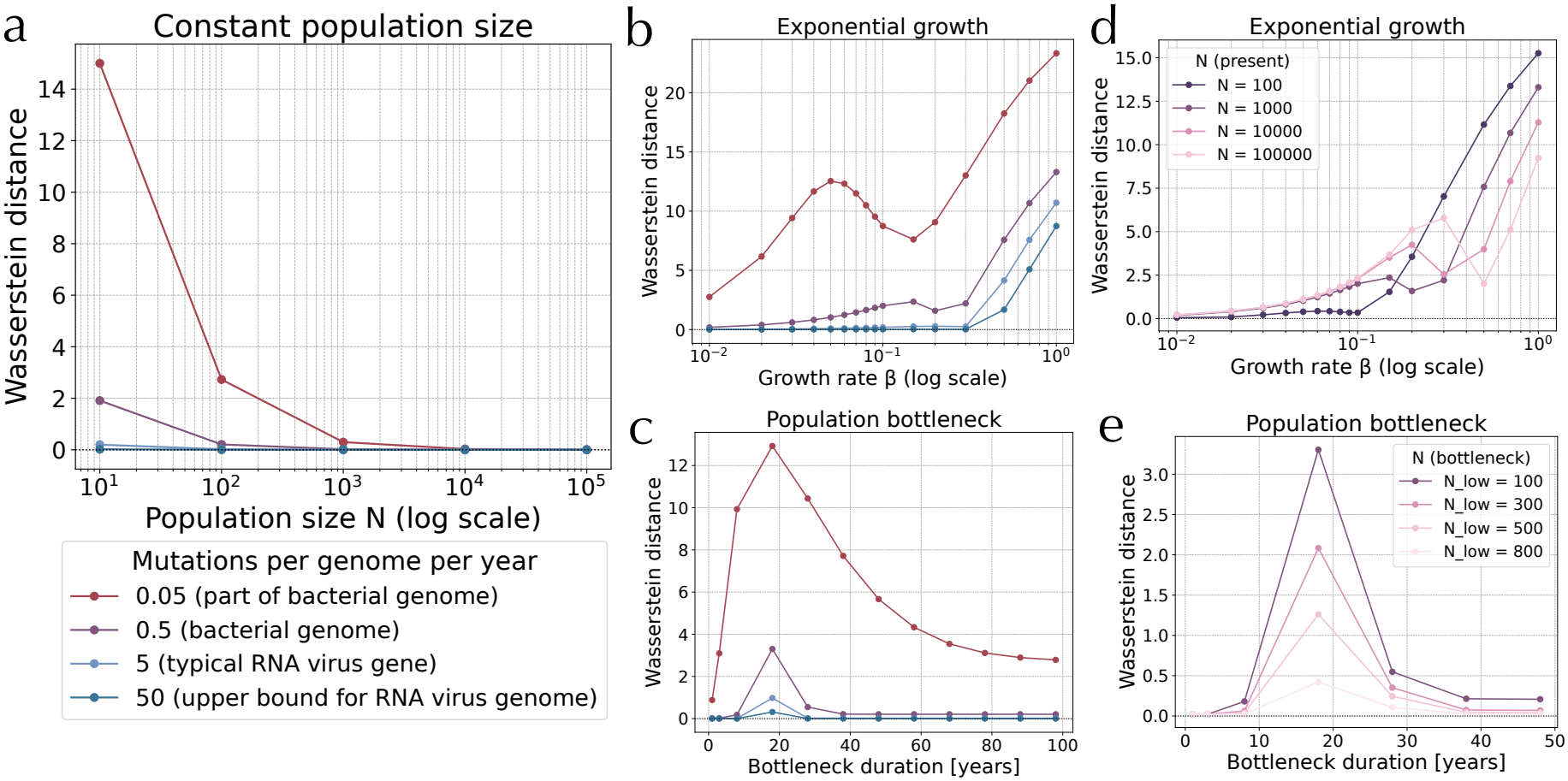
Summary of Wasserstein-1 distances between posterior and likelihood-only *t*_MRCA_ distributions. This figure corresponds to Figure 1b–f and Figure S4a–e, but shows the Wasserstein-1 distance (*W*_1_) between the posterior *t*_MRCA_ distribution and the flat-prior baseline rather than the relative median shift or the median shift in years. Also known as the Earth Mover’s Distance, *W*_1_ captures differences between the full distributions. It represents the minimum work required to transform one distribution into the other, defined as the amount of probability mass moved multiplied by the distance travelled [11]. Unlike median shifts, *W*_1_ is non-negative and does not indicate whether the posterior favours older or more recent ages. A value of zero indicates identical distributions. In an exponential growth setting, *W*_1_ follows a pattern similar to the magnitude of the median shift. In the bottleneck scenario, it is slightly more sensitive to the secondary posterior peak, whose influence is less apparent in the median shift. The expected *t̂*_MRCA_ based on the molecular signal alone was fixed at 20 years in the past. Additional parameters were fixed as follows: *N*_present_ = 1′000 in panel (b), a bottleneck starting 2 years in the past with a bottleneck population size of 100 in panel (c), and a molecular signal of 0.5 and 0.05 mutations per genome per year in panels (d) and (e), respectively.

**Supplementary Figure S6:**
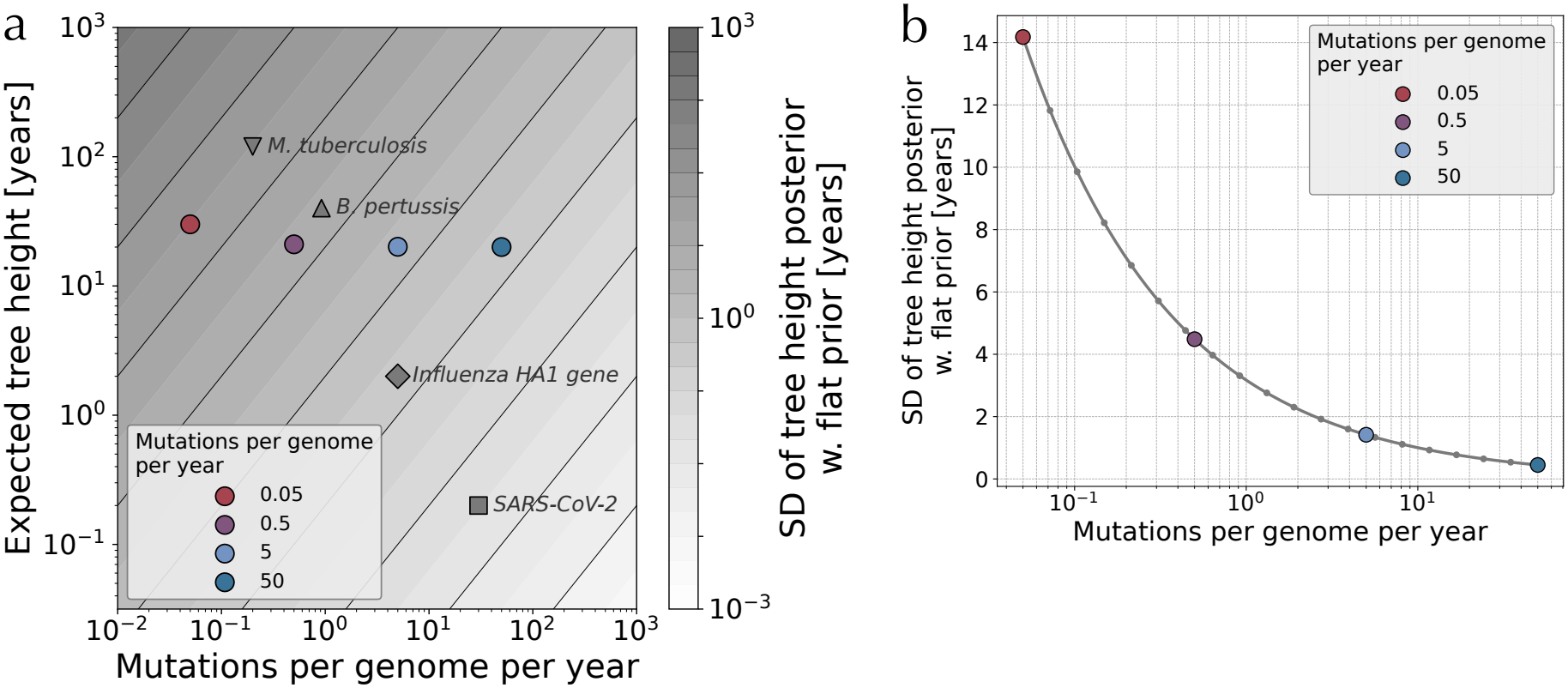
Molecular signal as a function of substitution rate and evolutionary timescale. We measure molecular signal by the standard deviation of the posterior time to the most recent common ancestor *t*_MRCA_ under a flat prior, where a smaller value indicates a more informative mutational likelihood. For two tips sampled at the same time, it is calculated as 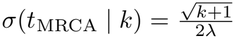, where *k* is the number of observed mutations and *λ* is the substitution rate per genome per year. **(a)** Standard deviation of tree height posterior with flat prior for different combinations of the expected tree height and substitution rate. For the four highlighted substitution rates, the maximum-likelihood estimate of the *t*_MRCA_ was fixed at 20 years in the past (see Figure 1). The corresponding posterior expectation is calculated as 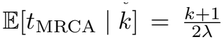. To place these results in the context of real-world examples, several pathogen scenarios were added using their estimated substitution rates. The expected tree heights for these pathogen scenarios were chosen illustratively to represent plausible pairwise distances. **(b)** A closer view of the standard deviation of the tree height posterior with flat prior for different substitution rates with the maximum-likelihood estimate of the *t*_MRCA_ fixed at 20 years in the past. The four scenarios considered in this study are highlighted.

**Supplementary Figure S7:**
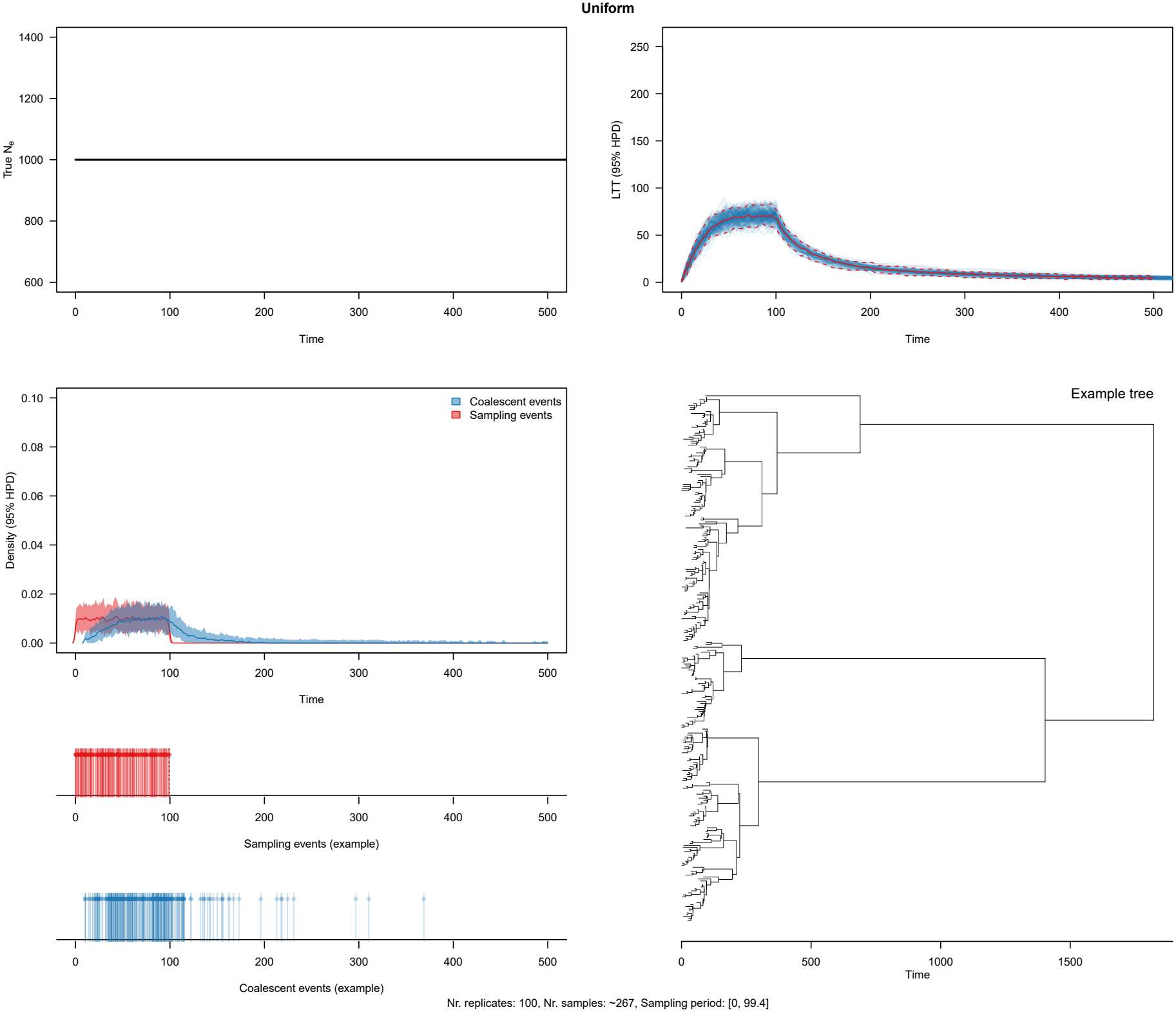
ReMASTER-simulated coalescent trees with a constant-size population model with heterochronous sampling proportional to population size. *Top left:* True effective population size trajectory (constant *N_e_* = 1*^′^*000). *Top right:* Lineage-through-time curves across 100 replicates (blue) with pointwise median and 95% HPD (red). *Middle:* Kernel density of coalescent (blue) and sampling (red) event times with 95% HPD across 100 replicates. *Bottom:* Sampling (red) and coalescent (blue) event times for an example replicate, and the corresponding tree.

**Supplementary Figure S8:**
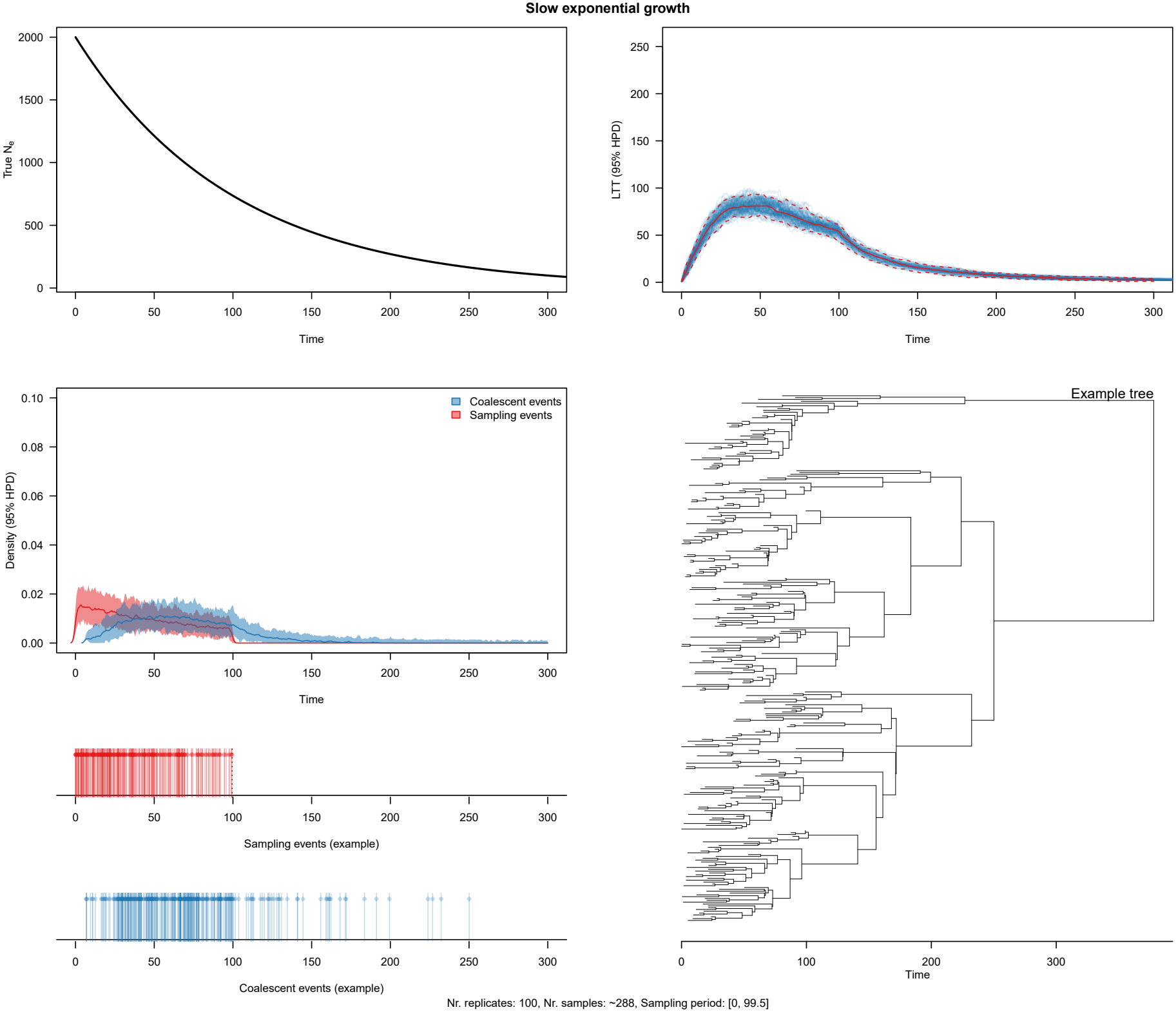
ReMASTER-simulated coalescent trees with a slow exponential growth model with heterochronous sampling proportional to population size. *Top left:* True effective population size trajectory (*N_e_* = 2*^′^*000 *× e^−^*^0.01*t*^, floor at 10). *Top right:* Lineage-through-time curves across 100 replicates (blue) with pointwise median and 95% HPD (red). *Middle:* Kernel density of coalescent (blue) and sampling (red) event times with 95% HPD across 100 replicates. *Bottom:* Sampling (red) and coalescent (blue) event times for an example replicate, and the corresponding tree.

**Supplementary Figure S9:**
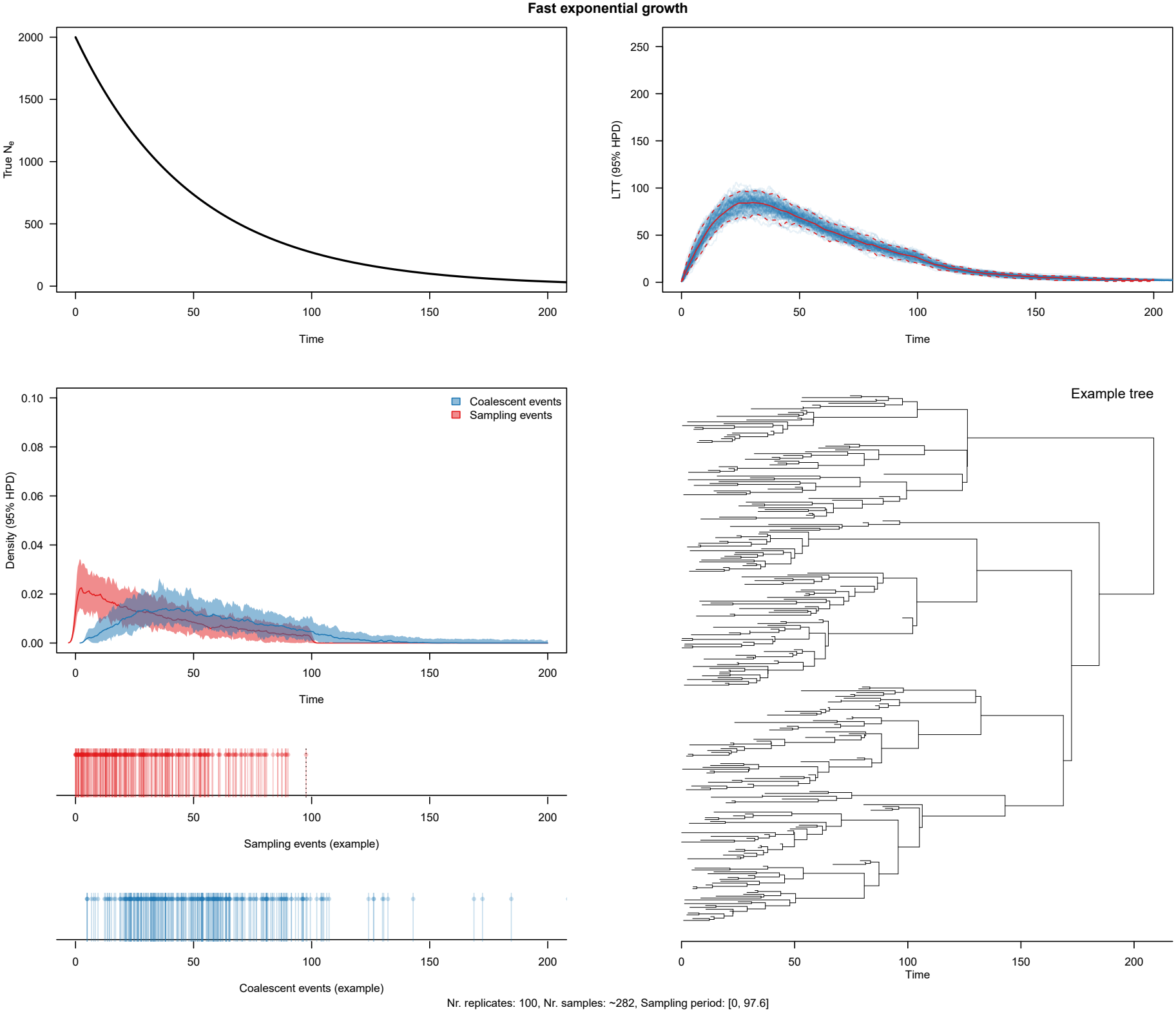
ReMASTER-simulated coalescent trees with a fast exponential growth model with heterochronous sampling proportional to population size. *Top left:* True effective population size trajectory (*N_e_* = 2*^′^*000 *× e^−^*^0.02*t*^, floor at 10). *Top right:* Lineage-through-time curves across 100 replicates (blue) with pointwise median and 95% HPD (red). *Middle:* Kernel density of coalescent (blue) and sampling (red) event times with 95% HPD across 100 replicates. *Bottom:* Sampling (red) and coalescent (blue) event times for an example replicate, and the corresponding tree.

**Supplementary Figure S10:**
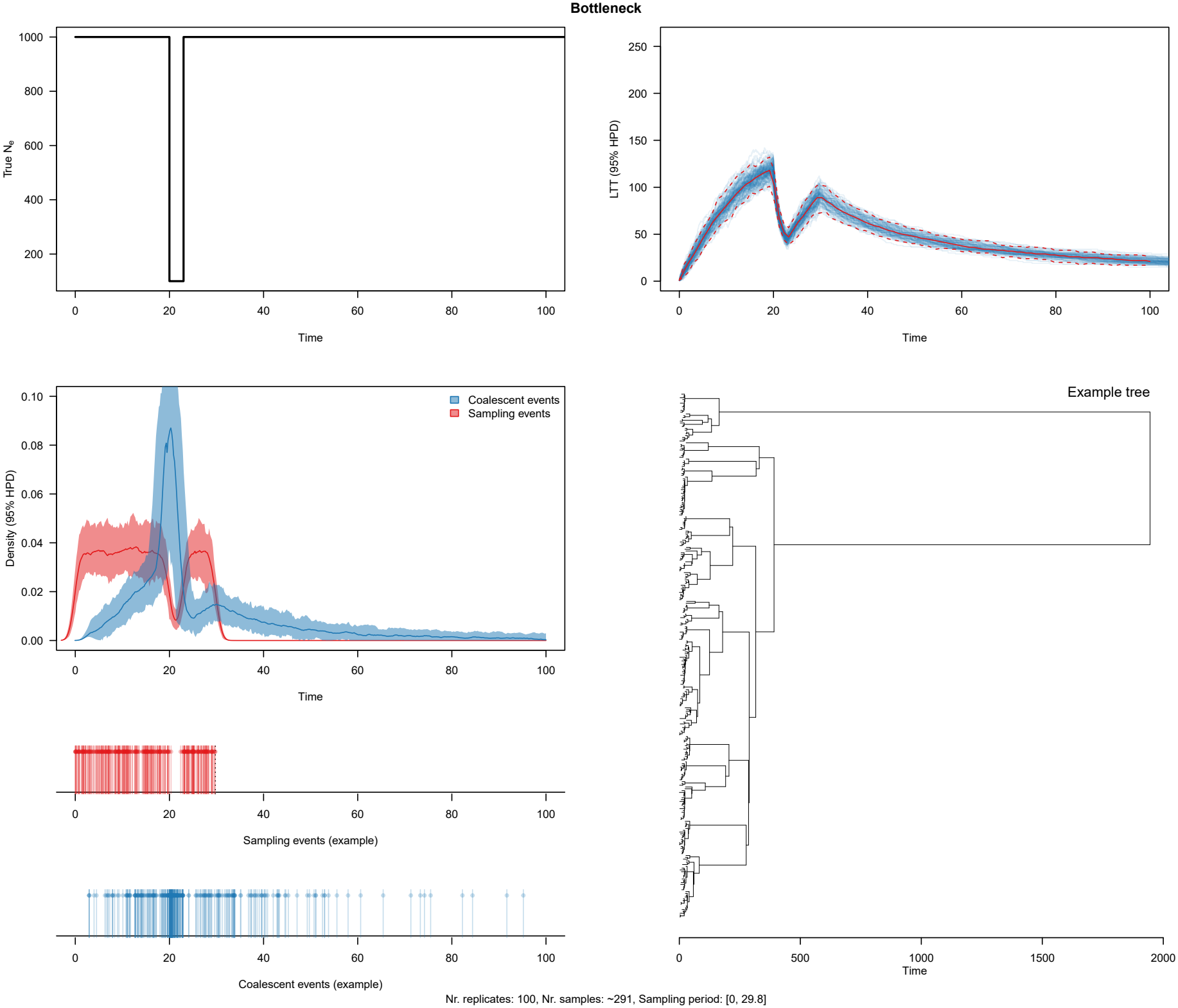
ReMASTER-simulated coalescent trees with a bottleneck population model with heterochronous sampling proportional to population size. *Top left:* True effective population size trajectory (*N_e_* = 1*^′^*000, dropping to 100 between 20 and 23 years before present). *Top right:* Lineage-through-time curves across 100 replicates (blue) with pointwise median and 95% HPD (red). *Middle:* Kernel density of coalescent (blue) and sampling (red) event times with 95% HPD across 100 replicates. *Bottom:* Sampling (red) and coalescent (blue) event times for an example replicate, and the corresponding tree.

**Supplementary Figure S11:**
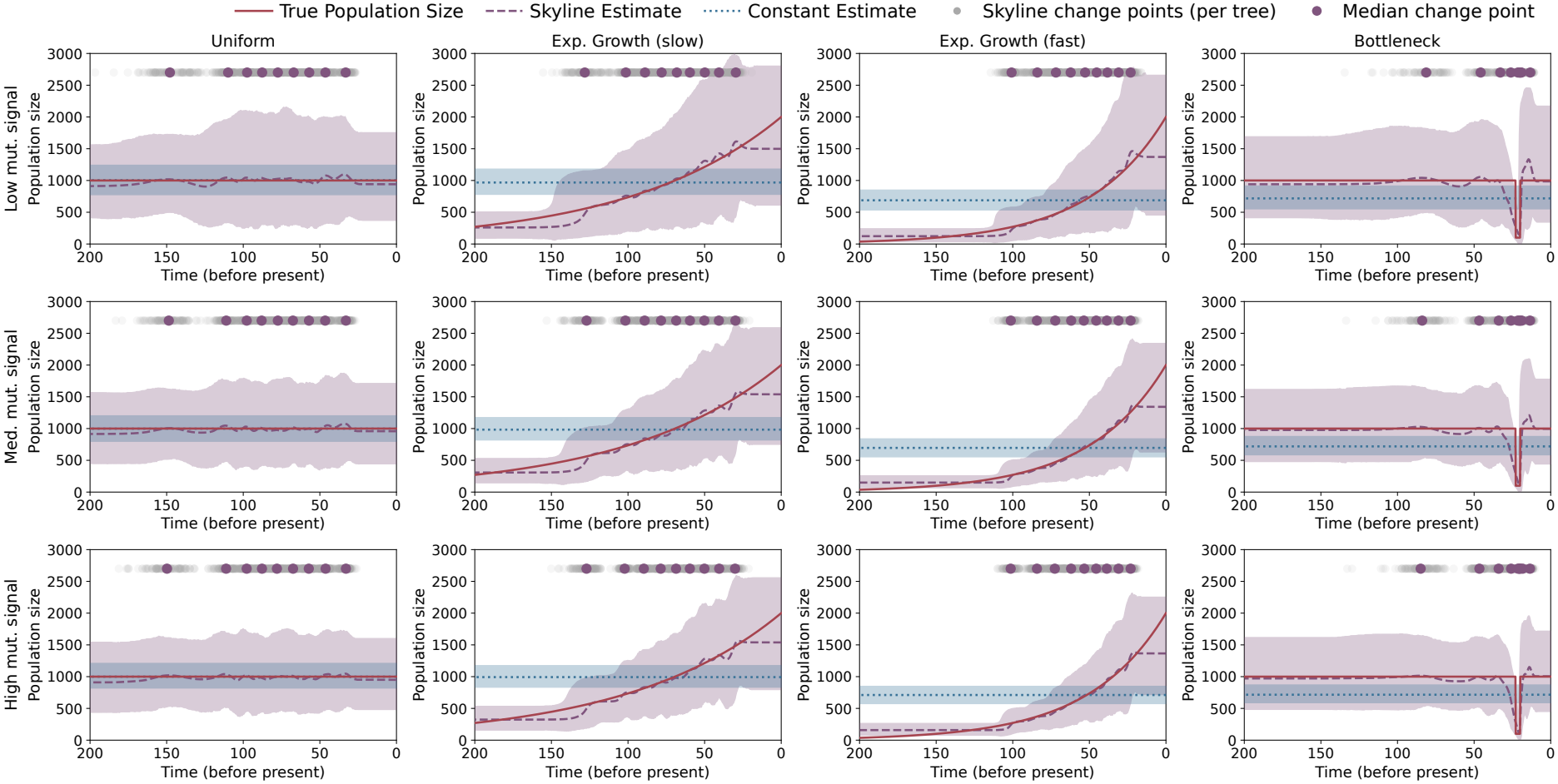
Estimated population-size trajectories under skyline and constant-size coalescent priors for heterochronous sampling. The columns show uniform, slow exponential-growth, fast exponential-growth, and bottleneck simulation scenarios (left to right); the rows show low, medium, and high molecular signal scenarios (top to bottom). Skyline-prior estimates are shown in purple. The dashed line is the median across successful `BEAST` runs (up to 100) and posterior samples, and the shaded area shows the corresponding 95% HPD intervals. Gray dots mark median change points from individual replicates, while purple dots mark their median positions. Estimates under the constant-size coalescent prior are shown in blue, and the true population size is shown in red. Overall, the skyline model recovers the true population-size trajectory reasonably well, whereas the constant-size coalescent model estimates a single effective population size that summarizes the trajectory. Deviations from the true trajectory near the ends or at the beginning of the time span coincide with few coalescent events and therefore long skyline intervals, over which population size is represented by a single estimate. The spread of the skyline estimates decreases slightly as molecular signal increases.

**Supplementary Figure S12:**
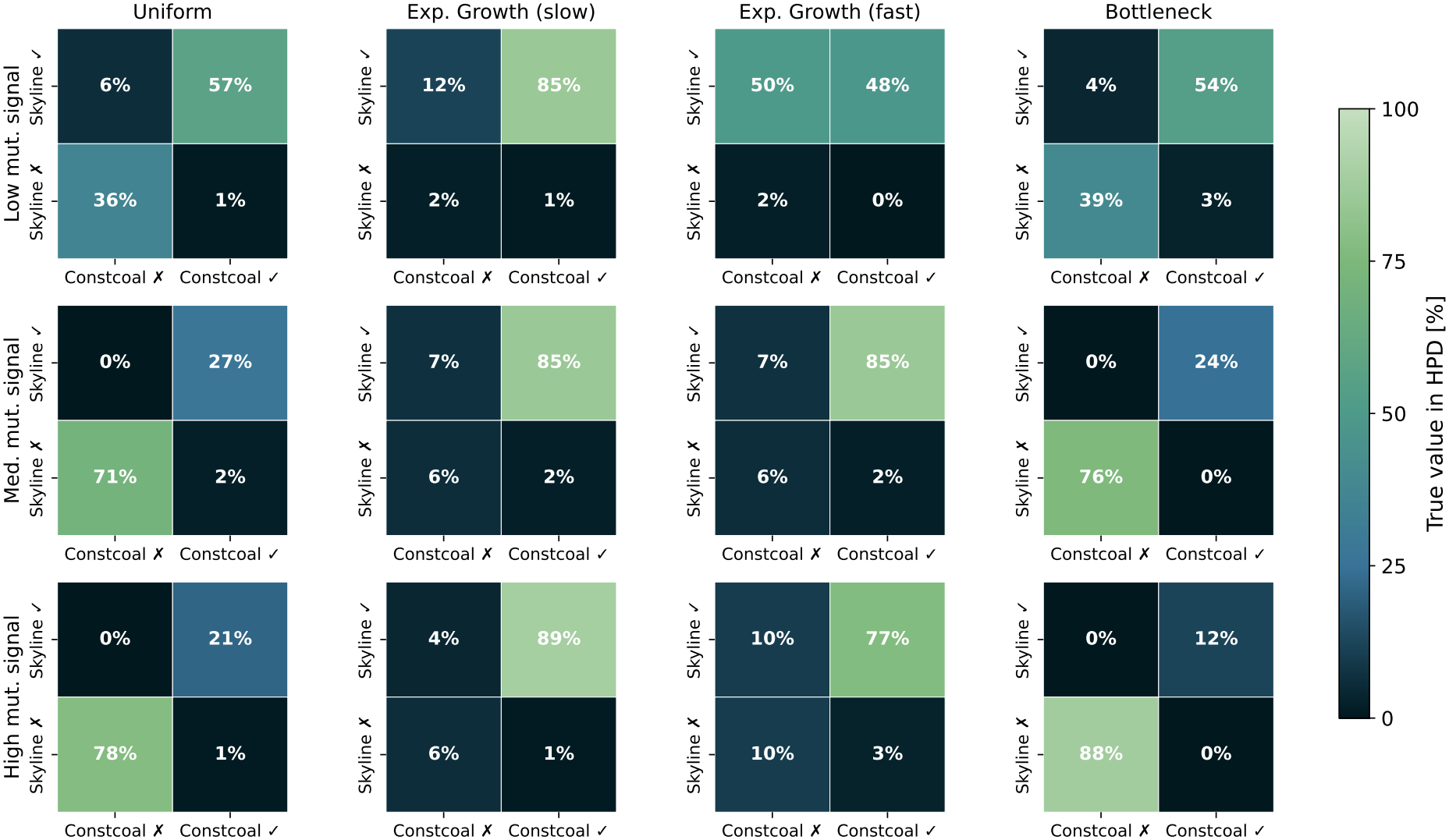
Coverage of the true root age by 95% HPD intervals under skyline and constant-size coalescent priors for heterochronous sampling. The heatmaps show the percentage of replicates in which the 95% HPD interval for root age contains the true value under each prior, including replicates where both or none of the intervals contain it. Coverage is similar for the two priors in constant-size and bottleneck scenarios. In an exponential growth scenario, the skyline prior covers the true root age more often, especially with fast growth and low molecular signal. Coverage is generally low in constant-size and bottleneck scenarios and decreases as molecular signal increases. In these settings, both priors tend to produce intervals that lie above the true root age.

**Supplementary Figure S13:**
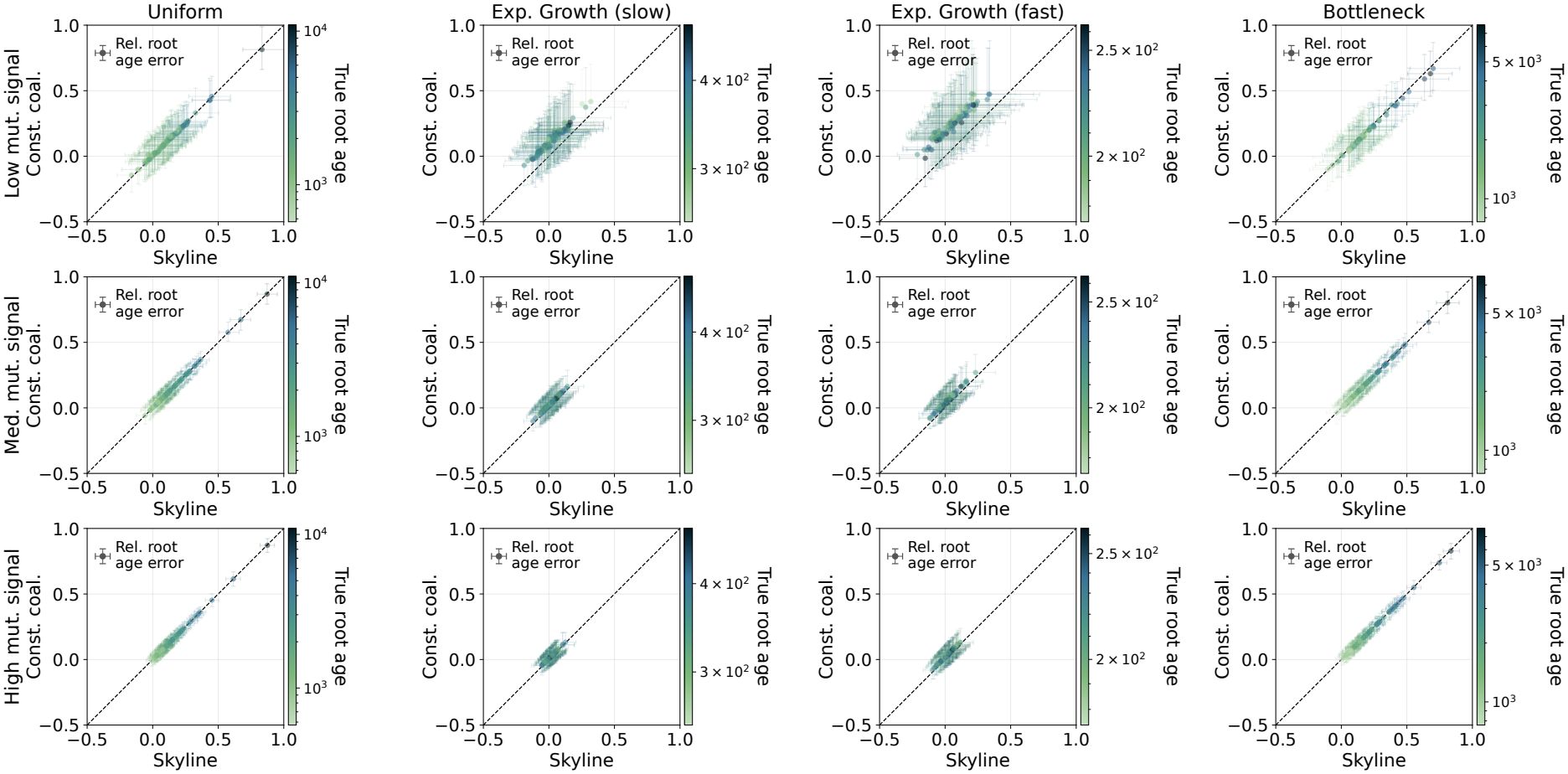
Relative root-age errors under constant-size coalescent and skyline priors for heterochronous sampling. Columns show constant-size, slow exponential-growth, fast exponential-growth, and bottleneck simulation scenarios (left to right), rows show low, medium, and high molecular signal scenarios (top to bottom). Each dot represents one replicate, comparing the relative root-age errors under the two priors with 95% HPD intervals (Supplementary Text 4). Dot color indicates the true root age. Both priors generally overestimate root age, particularly for older roots in the constant-size and bottleneck scenarios. Errors are similar in the constant population size and bottleneck scenarios. In an exponential growth setting, the constant-size prior tends to overestimate root age more than the skyline prior, although their 95% HPD intervals overlap. This difference is greatest during fast growth and low molecular signal. Bottleneck results broadly resemble those of the constant-size scenario.

**Supplementary Figure S14:**
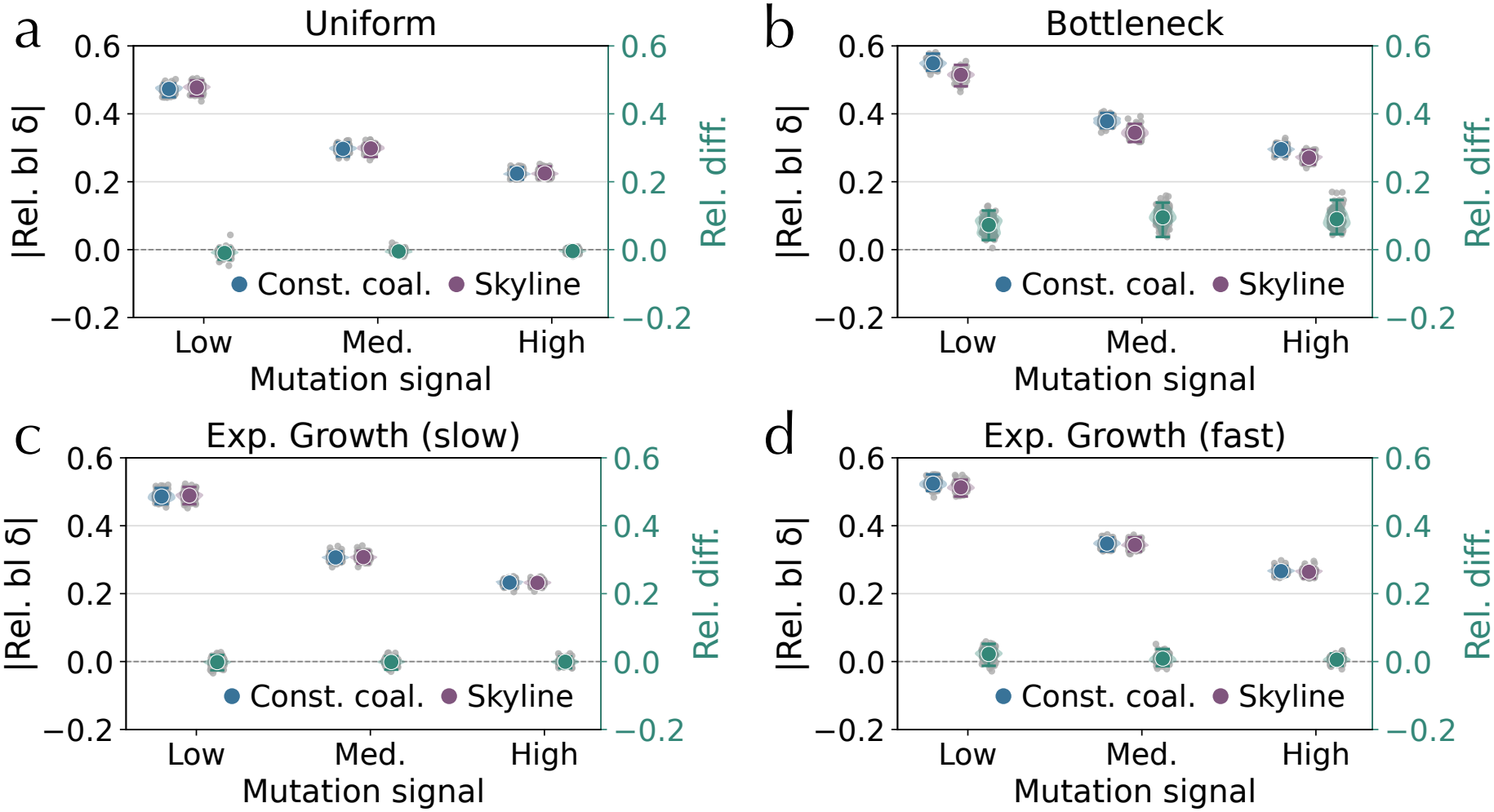
Median absolute relative branch length errors for heterochronous sampling. Absolute relative branch length errors were summarized across all branches within each replicate tree. Gray dots show per-replicate medians, colored dots and error bars indicate the median and 95% HPD interval across replicate medians. The green axis shows the relative difference in errors between priors, normalized to the skyline error (Supplementary Text 4). Branch length errors are similar under the constant-size coalescent and skyline priors for constant-size populations and populations undergoing slow or fast exponential growth. In a population bottleneck scenario, errors are higher with the constant-size coalescent prior. For all population models errors decrease with increasing molecular signal. Median errors are reported in Table S2.

**Supplementary Figure S15:**
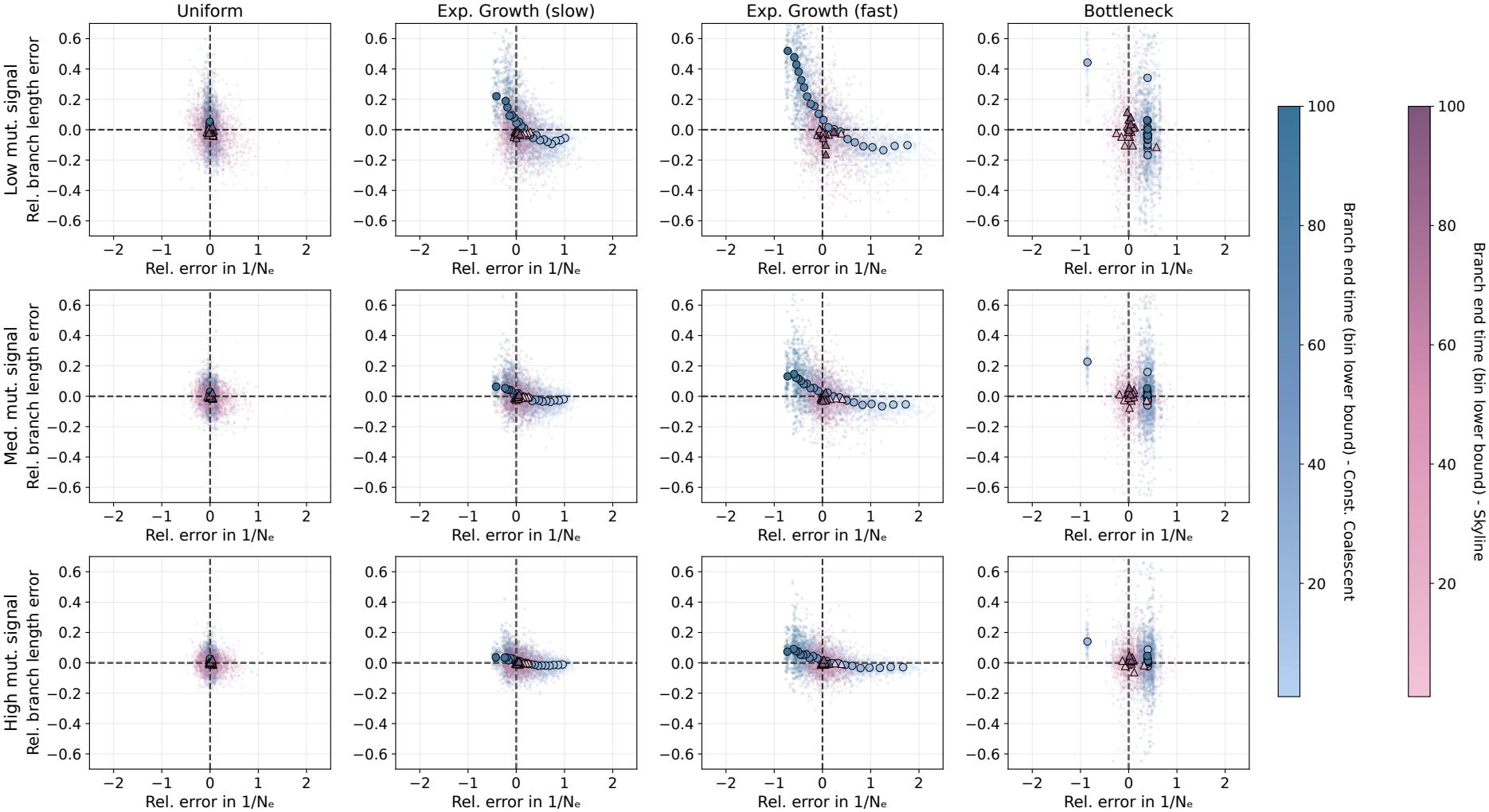
Branch-length and coalescent-rate errors over time for heterochronous sampling. Branches are assigned to 5-year bins across the 100-year sampling period according to the true age of their endpoints closer to the present. We only considered the most recent 100 years, when the population-size change is greatest and skyline intervals provide good temporal coverage. The figure compares relative branch-length error with relative error in the coalescence rate, 1*/N_e_*. Large blue and purple dots show the median error in each bin, and smaller background points show the corresponding per-replicate medians. Point shading indicates the bin’s lower time boundary. Only bins with at least 10 observations are shown.

**Supplementary Figure S16:**
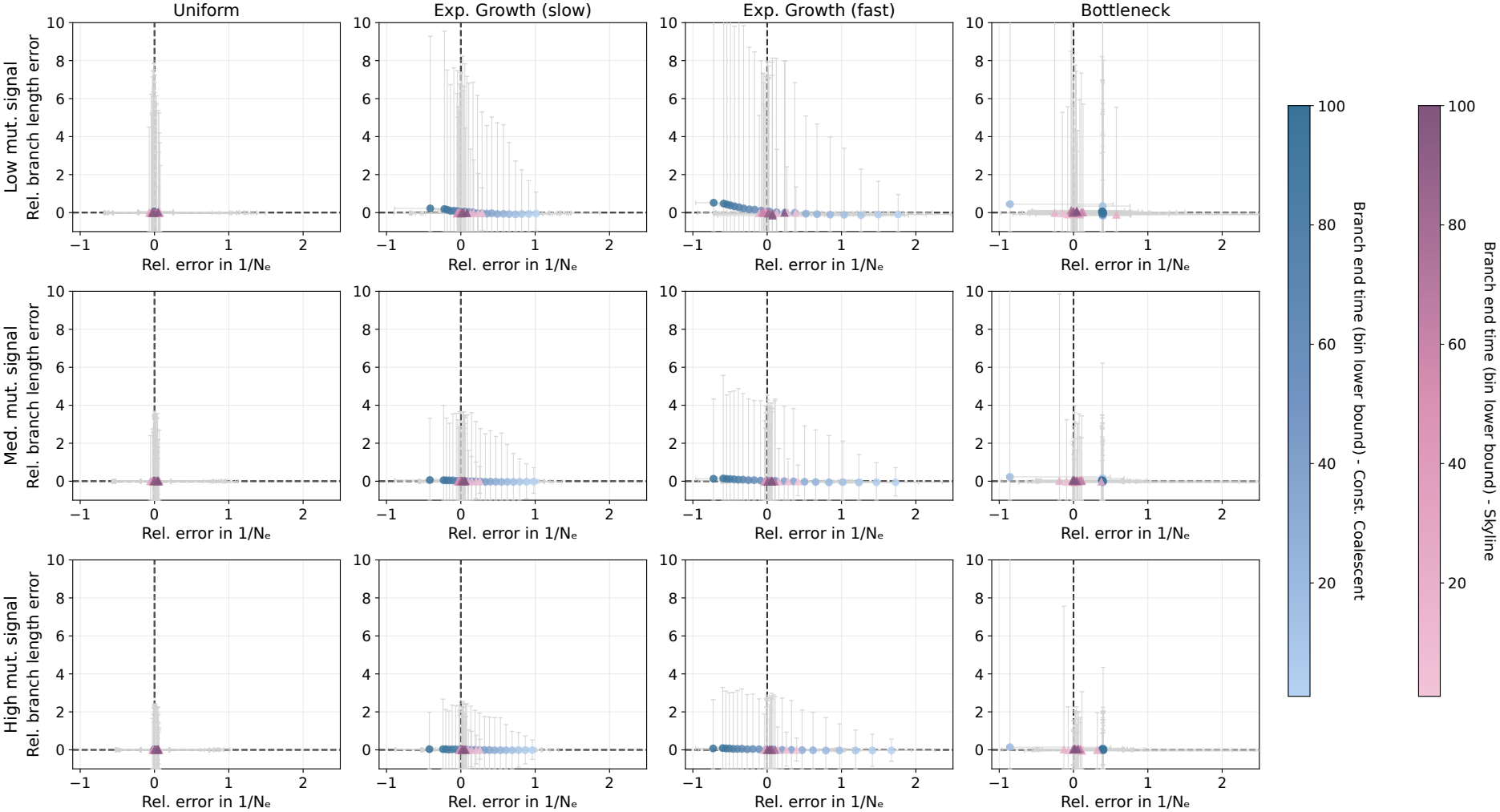
Time-binned branch-length and coalescent-rate errors with full uncertainty for heterochronous sampling. This figure shows the same 100-year period as Figure S15, with 95% HPD intervals added to the binned estimates (Supplementary Text 4). The wide HPD intervals reflect variation among the branches and replicate trees pooled within each bin. The 95% HPD interval contains the true value (zero relative error) in every bin.

**Supplementary Figure S17:**
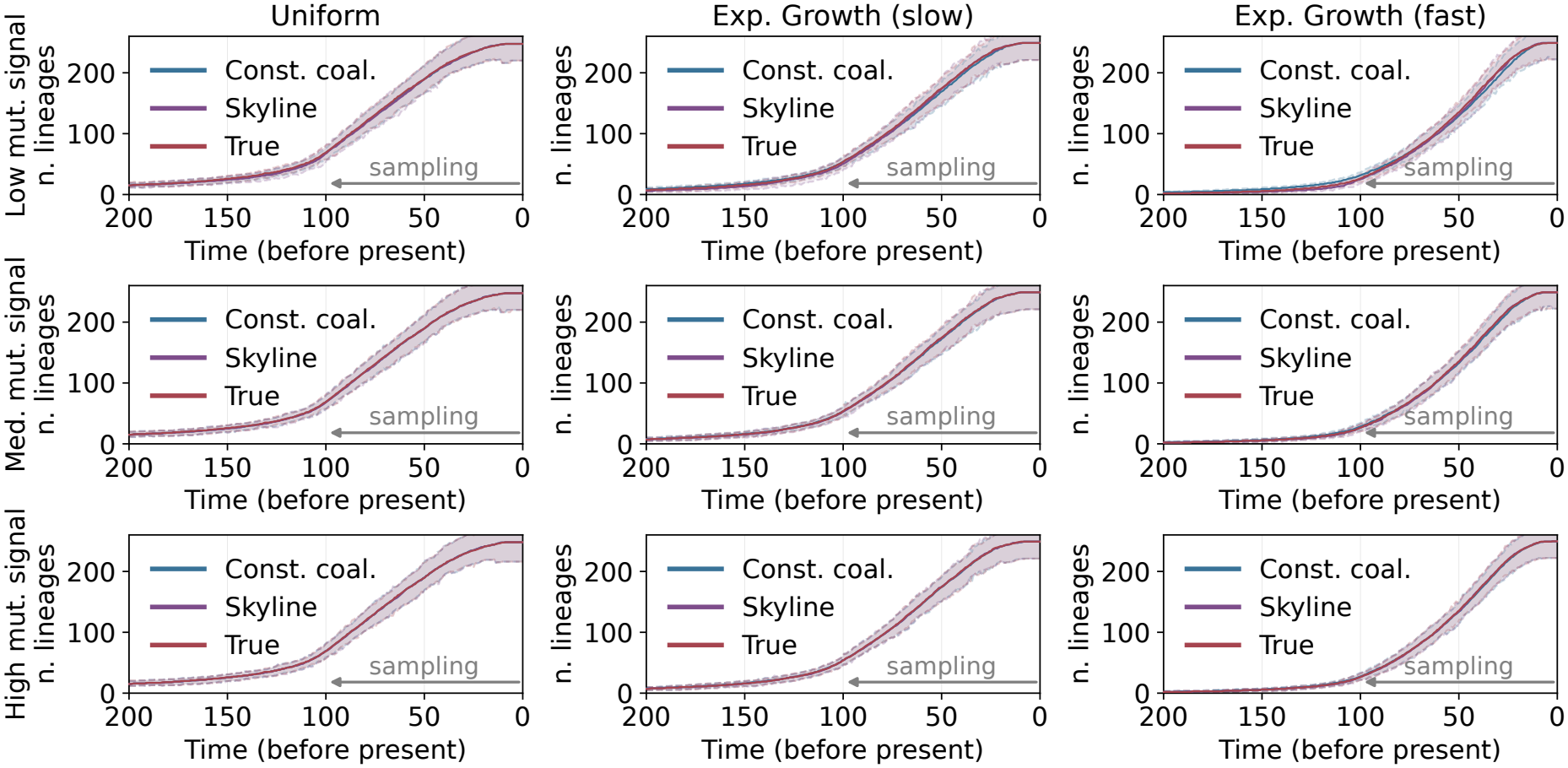
Comparison of lineage-through-time curves for constant-size and exponentially growing populations under the skyline and constant-size coalescent priors with heterochronous sampling. Lineage-through-time curves for true trees (red), constant-size coalescent MCC summary trees (blue), and skyline MCC summary trees (purple). Bold lines show the pointwise median across replicates, dashed lines and shading show the pointwise 95% HPD interval across replicates (Supplementary Text 4). Curves inferred under both priors closely follow the true curves across population models, with only a small deviation under the constant-size prior for fast exponential growth with low molecular signal.

**Supplementary Figure S18:**
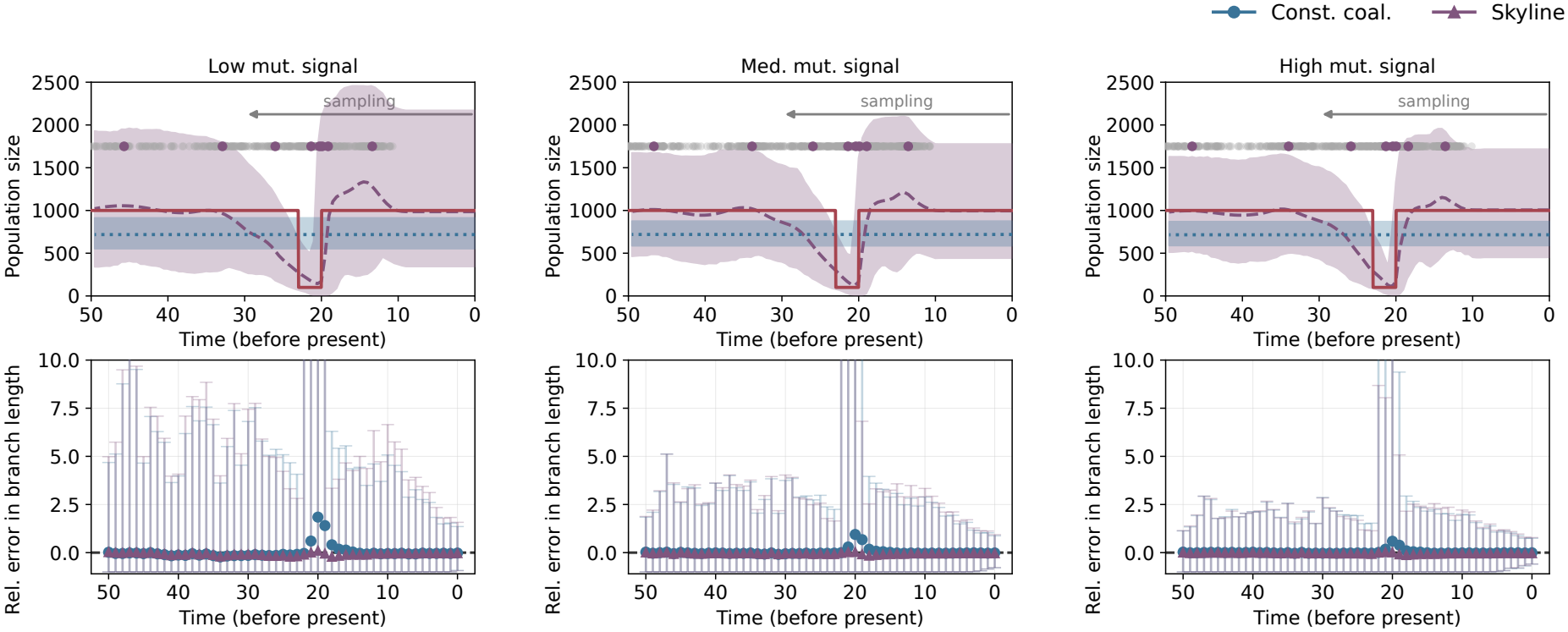
Population-size and branch-length errors around a recent bottleneck for heterochronous sampling. Columns show low, medium, and high molecular signal scenarios (left to right). Upper panels show inferred population-size trajectories over the past 50 years. The true trajectory is red, shaded bands show 95% HPD intervals, and gray and purple dots mark per-replicate and median skyline change points, respectively. Lower panels show relative branch-length errors in 1-year bins on the same time axis, with 95% HPD intervals. Bins pool branches across posterior samples and replicates (Supplementary Text 4).

**Supplementary Figure S19:**
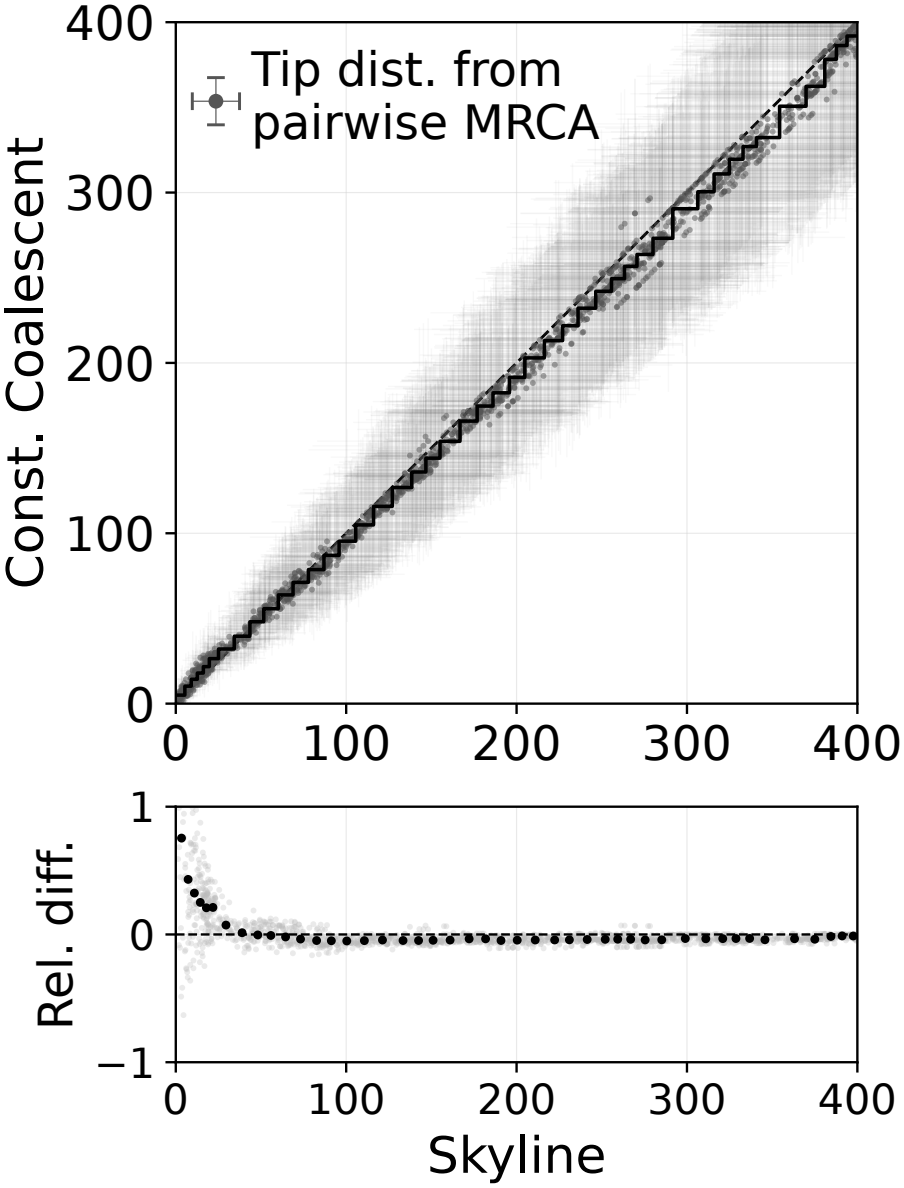
Pairwise tip-to-MRCA distances up to 400 years for the bottleneck scenario and heterochronous sampling. Distances are shown for tip pairs sampled after the bottleneck, within the last 23 years. Gray points show a subsample of 5*^′^*000 pairs. The black step line shows sliding window medians (Supplementary Text 4). The lower panel shows relative differences between priors for individual pairs (gray) and window medians (black). For shorter tip-to-MRCA distances, up to approximately 35 years, the constant-size prior tends to give longer distances than the skyline prior. At intermediate distances, up to 400 years, it tends to give shorter distances. In all cases, however, the 95% HPD intervals for pairwise tip-to-MRCA distances under the two priors overlap.

**Supplementary Figure S20:**
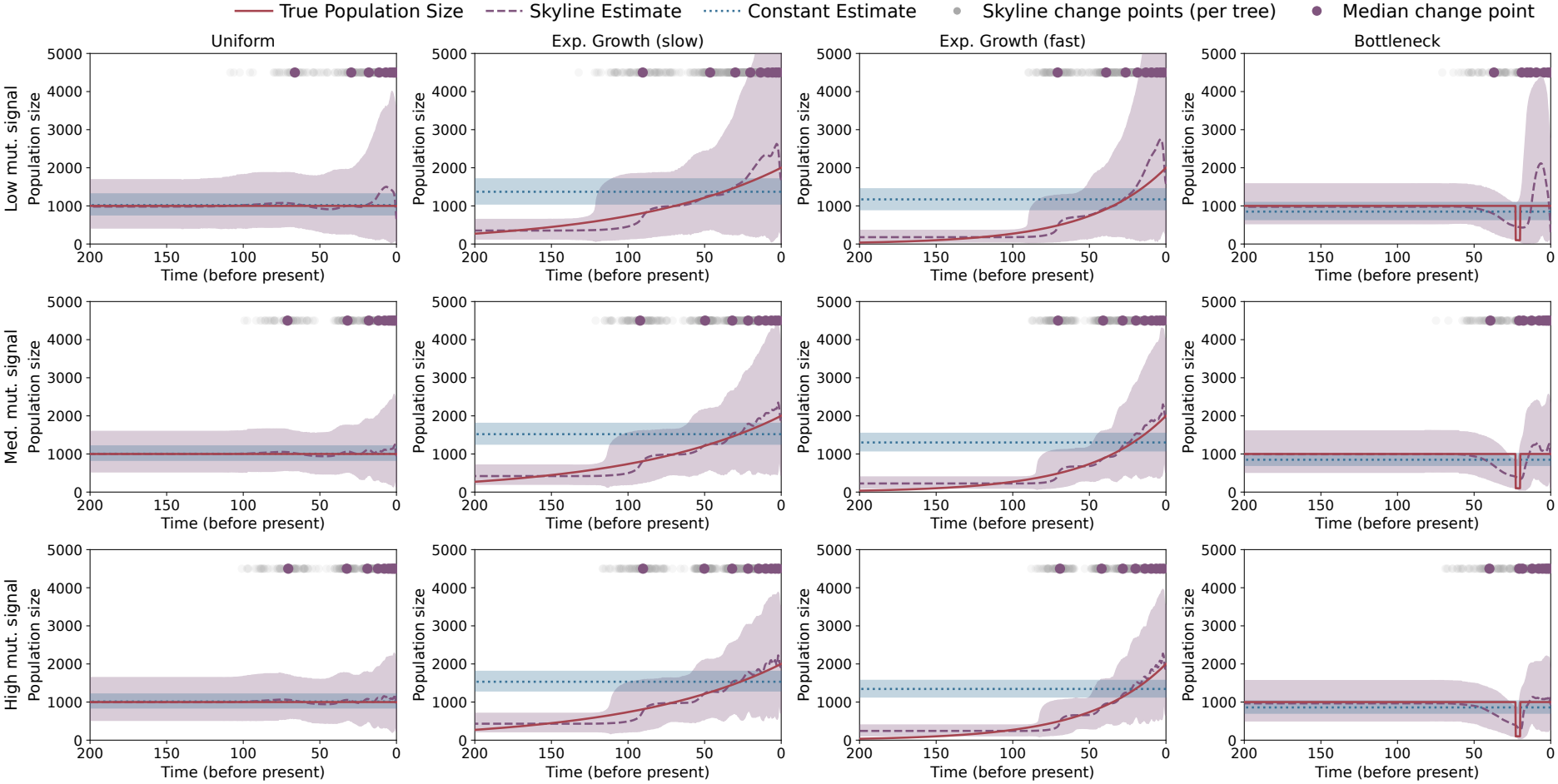
Estimated population-size trajectories under skyline and constant-size coalescent priors for homochronous sampling. The columns show uniform, slow exponential-growth, fast exponential-growth, and bottleneck population models (left to right); the rows show low, medium, and high molecular signal (top to bottom). Skyline-prior estimates are shown in purple. The dashed line is the median across successful `BEAST` runs (up to 100), and the shaded area shows the corresponding 95% HPD intervals (Supplementary Text 4). Gray dots mark median change points from individual replicates, while purple dots mark their median positions. Estimates under the constant-size coalescent prior are shown in blue, and the true population size is shown in red. The spread of the skyline estimates decreases slightly as molecular signal increases. Because all samples were collected at the same time, many inferred skyline change points occur early in the time span, leaving fewer to capture later population-size changes. This limits the skyline model’s ability to recover the late trajectories for exponential growth and bottleneck scenarios. Earlier time points are recovered reasonably well.

**Supplementary Figure S21:**
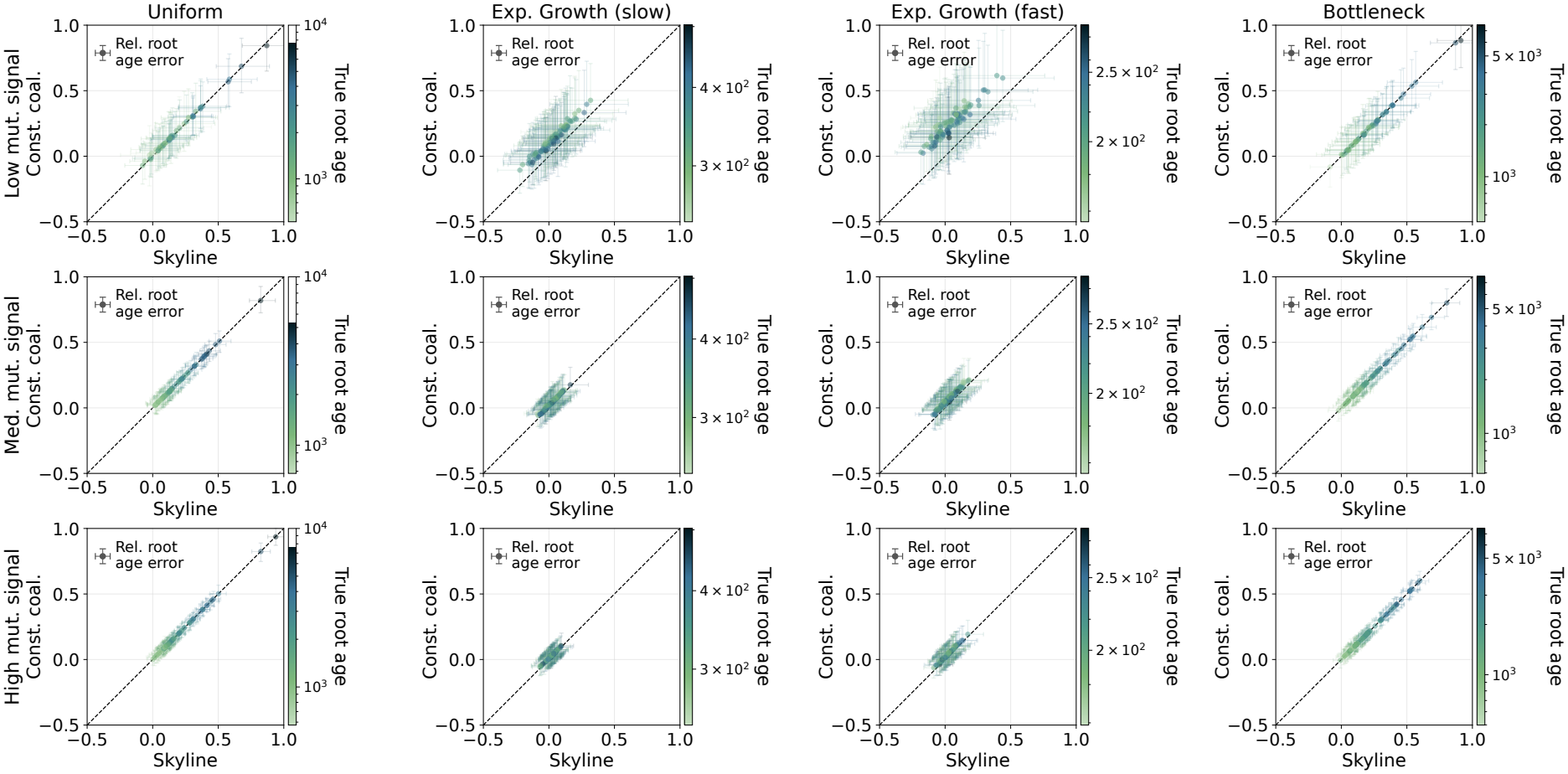
Relative root-age errors under constant-size coalescent and skyline priors for homochronous sampling. Columns show constant-size, slow exponential-growth, fast exponential-growth, and bottleneck simulation scenarios (left to right), rows show low, medium, and high molecular signal (top to bottom). Each dot represents one replicate, comparing the relative root-age errors under the two priors with 95% HPD intervals (Supplementary Text 4). Dot color indicates the true root age. The overall pattern is similar to that observed under heterochronous sampling.

**Supplementary Figure S22:**
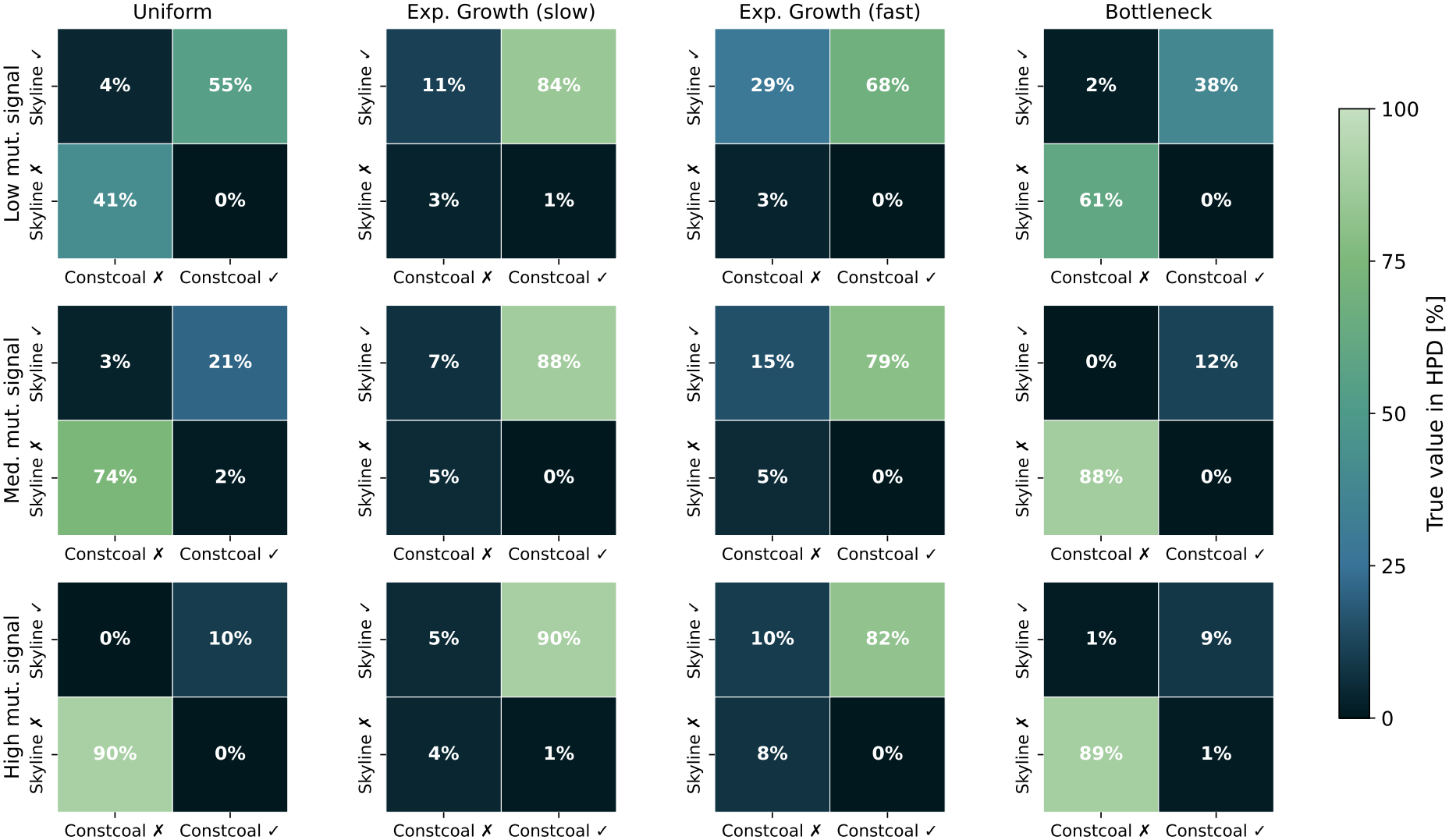
Coverage of the true root age by 95% HPD intervals under skyline and constant-size coalescent priors for homochronous sampling. The heatmaps show the percentage of replicates in which the 95% HPD interval for root age contains the true value under each prior, including cases where both or none of the intervals contain it (Materials and Methods). The overall pattern is similar to that observed under heterochronous sampling.

**Supplementary Figure S23:**
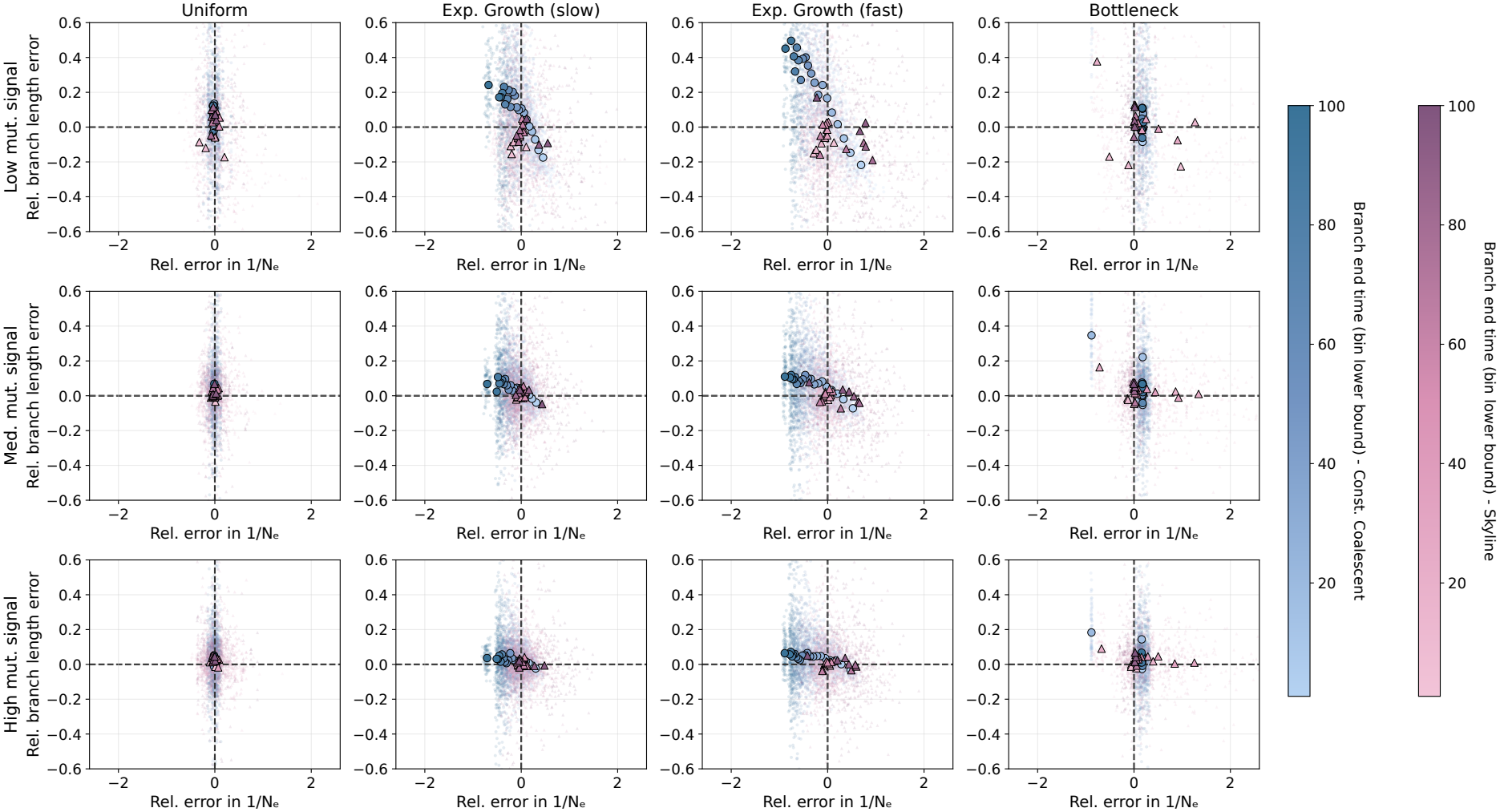
Branch-length and coalescent-rate errors over time for homochronous sampling. Branches are assigned to 5-year bins covering the past 100 years according to the true age of their endpoint closer to the present. The figure compares relative branch-length error with relative error in the coalescence rate, 1*/N_e_*. Large points show the median error in each bin, and smaller background points show the corresponding per-replicate medians. Point color indicates the bin’s lower time boundary. Only bins with at least 10 observations are shown. The overall pattern resembles that under heterochronous sampling, although the estimates are a bit more variable.

**Supplementary Figure S24:**
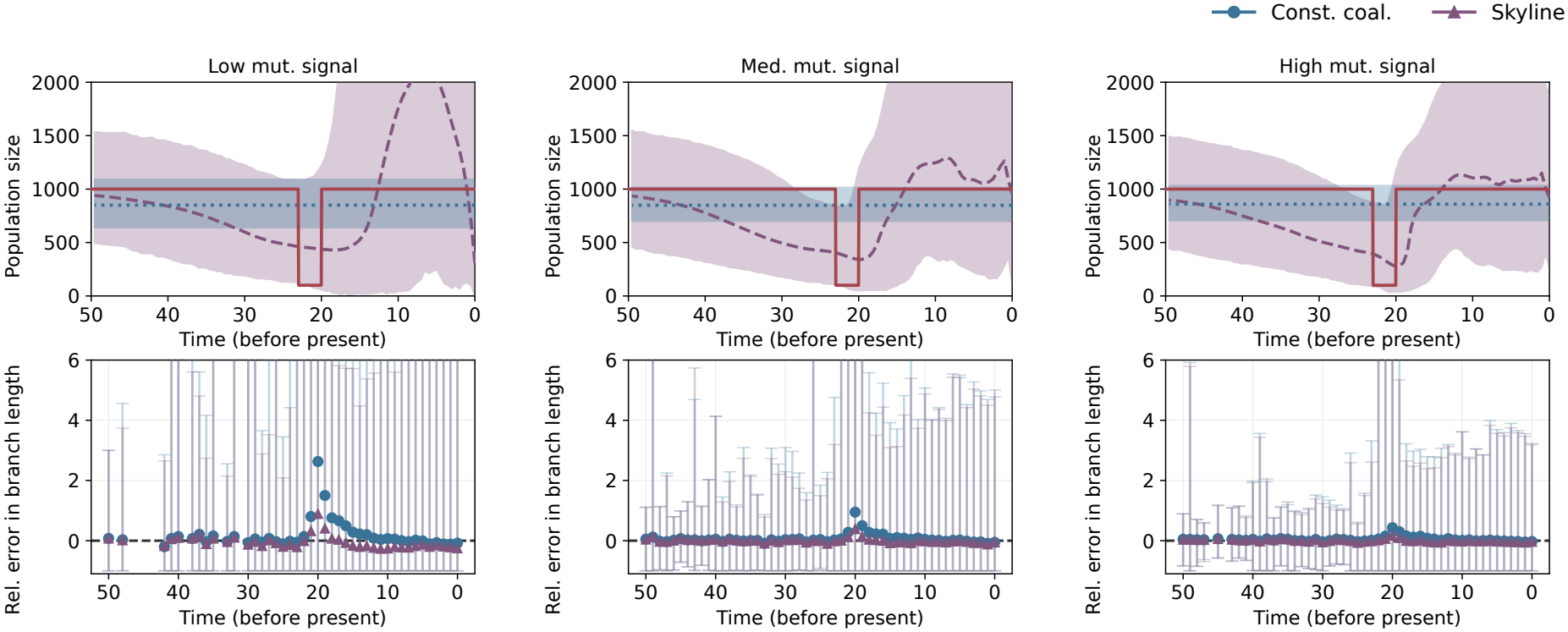
Population-size and branch-length errors around a recent bottleneck under homochronous sampling. Columns show low, medium, and high molecular signal (left to right). Upper panels show inferred population-size trajectories over the past 50 years. The true trajectory is shown in red, shaded bands indicate 95% HPD intervals. Lower panels show relative branch-length errors in 1-year bins on the same time axis, with 95% HPD intervals. Each bin pools branches across posterior samples and replicates (Materials and Methods). The overall pattern resembles that under heterochronous sampling. With no samples collected during the bottleneck, however, the skyline prior recovers the population-size trajectory less accurately, accompanied by larger branch-length errors. The wide HPD intervals reflect variation among branches and replicate trees pooled within each bin, while they cover the true value in all cases.

**Supplementary Figure S25:**
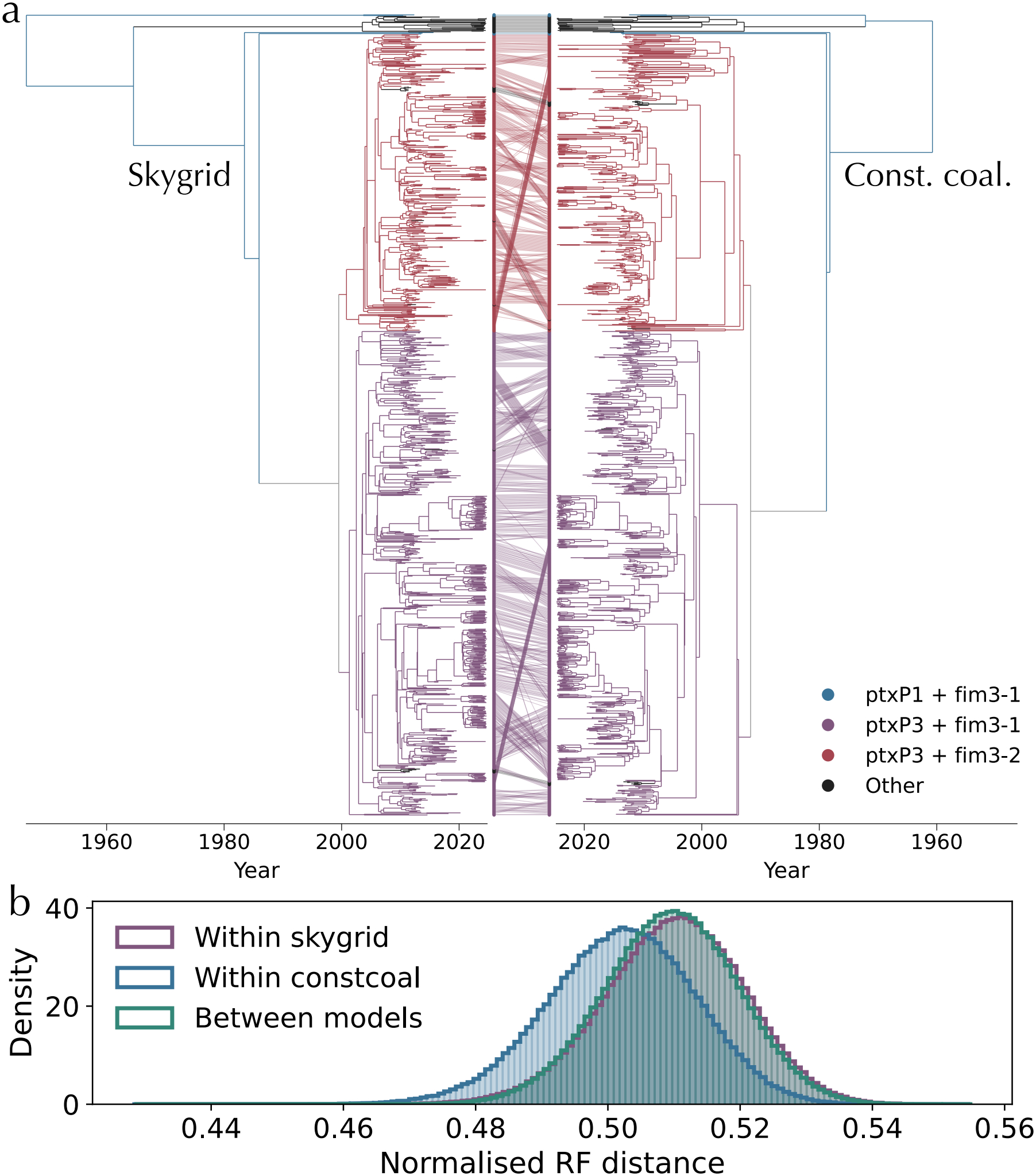
Comparison of *B. pertussis* tree topologies under skygrid and constant-size coalescent priors. **(a)** Tanglegram of the maximum clade credibility (MCC) trees. Branches are colored by pertussis toxin (ptxP) and fimbriae 3 gene (fim3) combination. Internal branches were colored by maximum-parsimony ancestral state reconstruction (Fitch [31], DELTRAN) with branches whose state is equivocal shown in gray. The trees retain a broadly similar structure, although we observe some shuffling between tips. **(b)** Distributions of normalized Robinson-Foulds distances among 1*^′^*000 posterior trees sampled within each posterior and between the two posteriors. Distances within the skygrid posterior are generally higher than those within the constant-size posterior, while distances between posteriors are similar to those within the skygrid posterior.

**Supplementary Figure S26:**
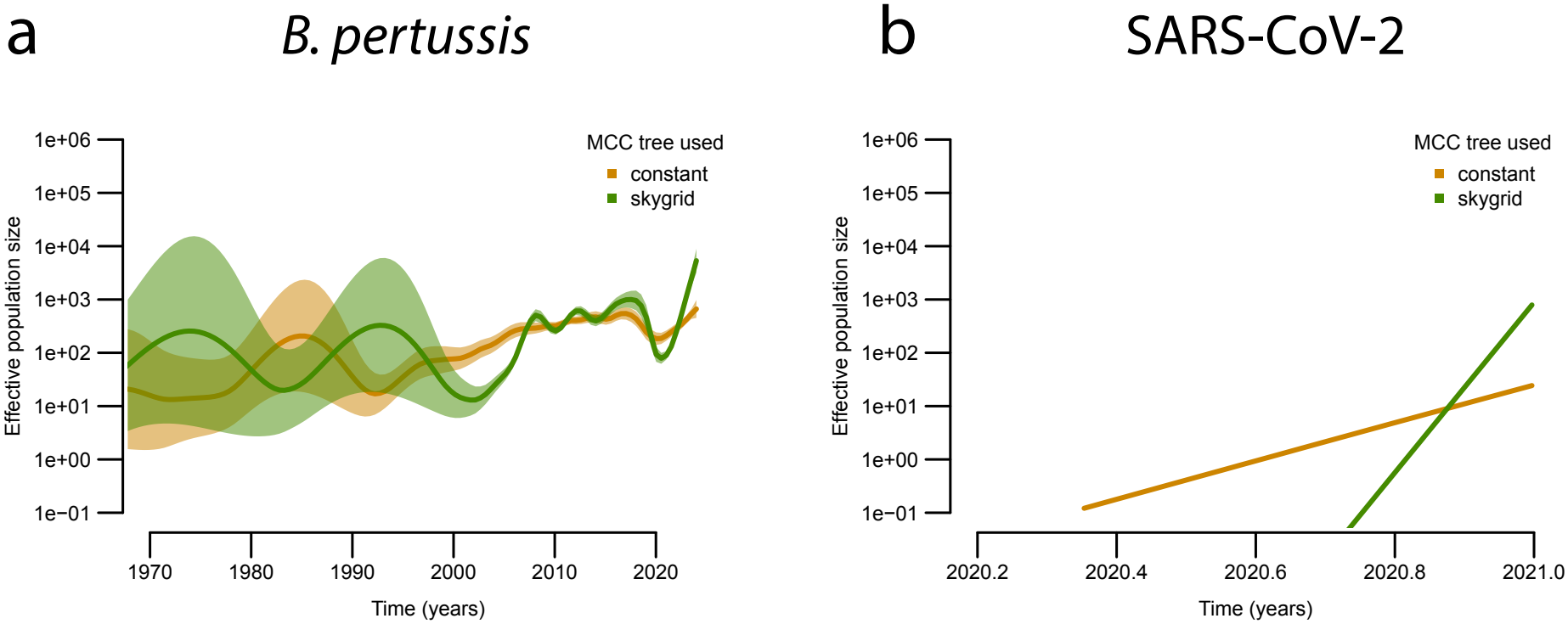
Effective population size inference with Skygrowth [33] on constant-size coalescent and skygrid MCC trees of *B. pertussis* and SARS-CoV-2 Alpha datasets. We re-estimated the effective population size, using the `Skygrowth` R package [33], on the maximum clade credibility trees generated from the *B. pertussis* **(a)** and SARS-CoV-2 **(b)** datasets. In both panels, colors denote the priors used to reconstruct the MCC trees: constant-size (orange) and skygrid (green). Solid lines denote the median estimates, and shaded area denote the 95% CIs. We used the MCC trees presented in Figure S25a for *B. pertussis* and Figure S29a for SARS-CoV-2. This analysis highlights that different tree priors can produce different timed trees, which in turn can yield different estimates of the effective population size if they are taken as input.

**Supplementary Figure S27:**
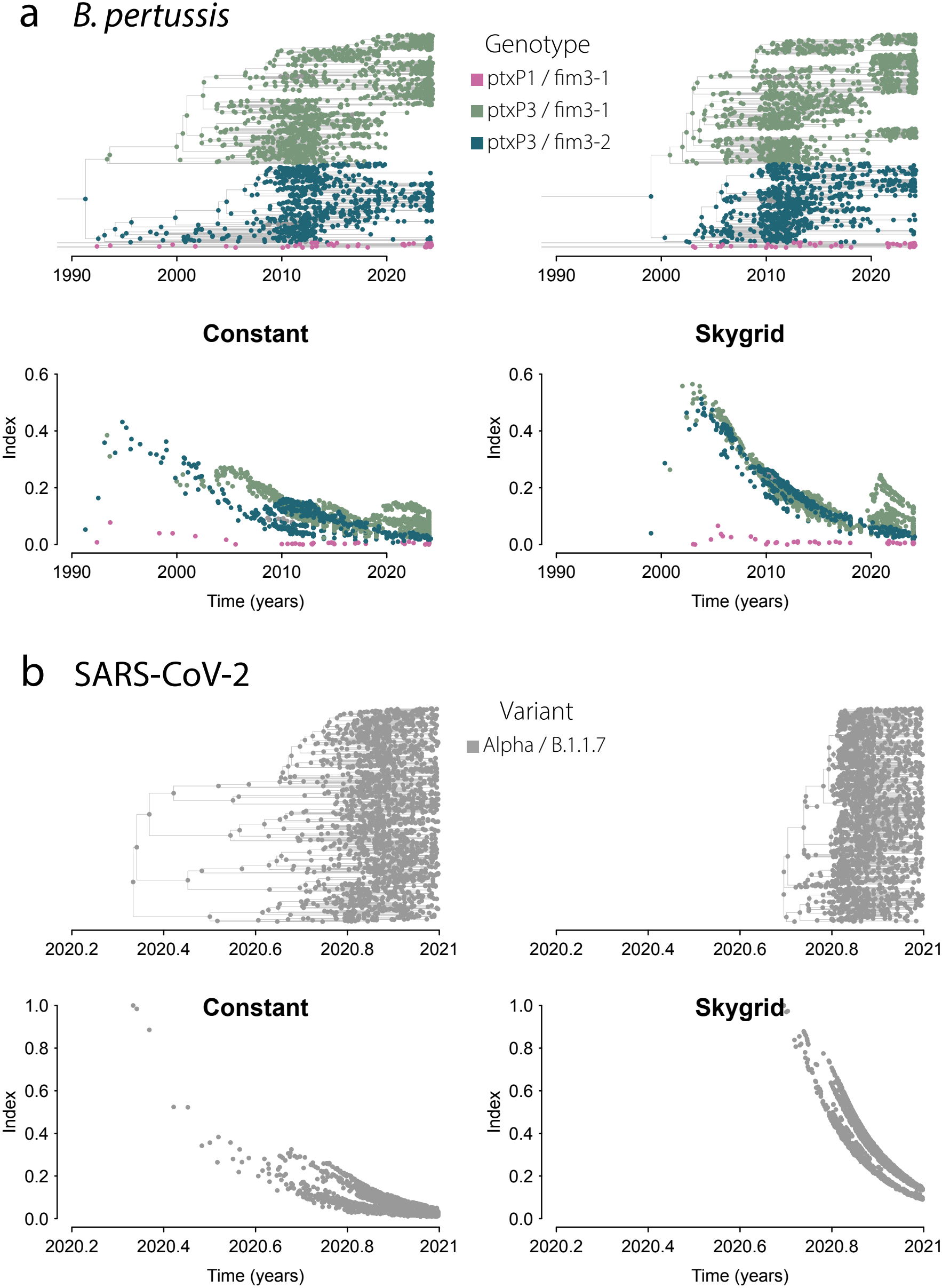
Phylowave [34] analysis of *B. pertussis* and SARS-CoV-2 Alpha datasets with trees inferred under constant-size coalescent and skygrid priors. We computed the fitness index dynamics using `Phylowave` [34], on the maximum clade credibility trees generated from the *B. pertussis* **(a)** and SARS-CoV-2 **(b)** datasets. We plot the index of each node (internal or terminal). In (a), colors denote the *B. pertussis* main genotypes. This analysis highlights that using timed trees reconstructed under different tree priors can have an impact on `Phylowave` index dynamics results.

**Supplementary Figure S28:**
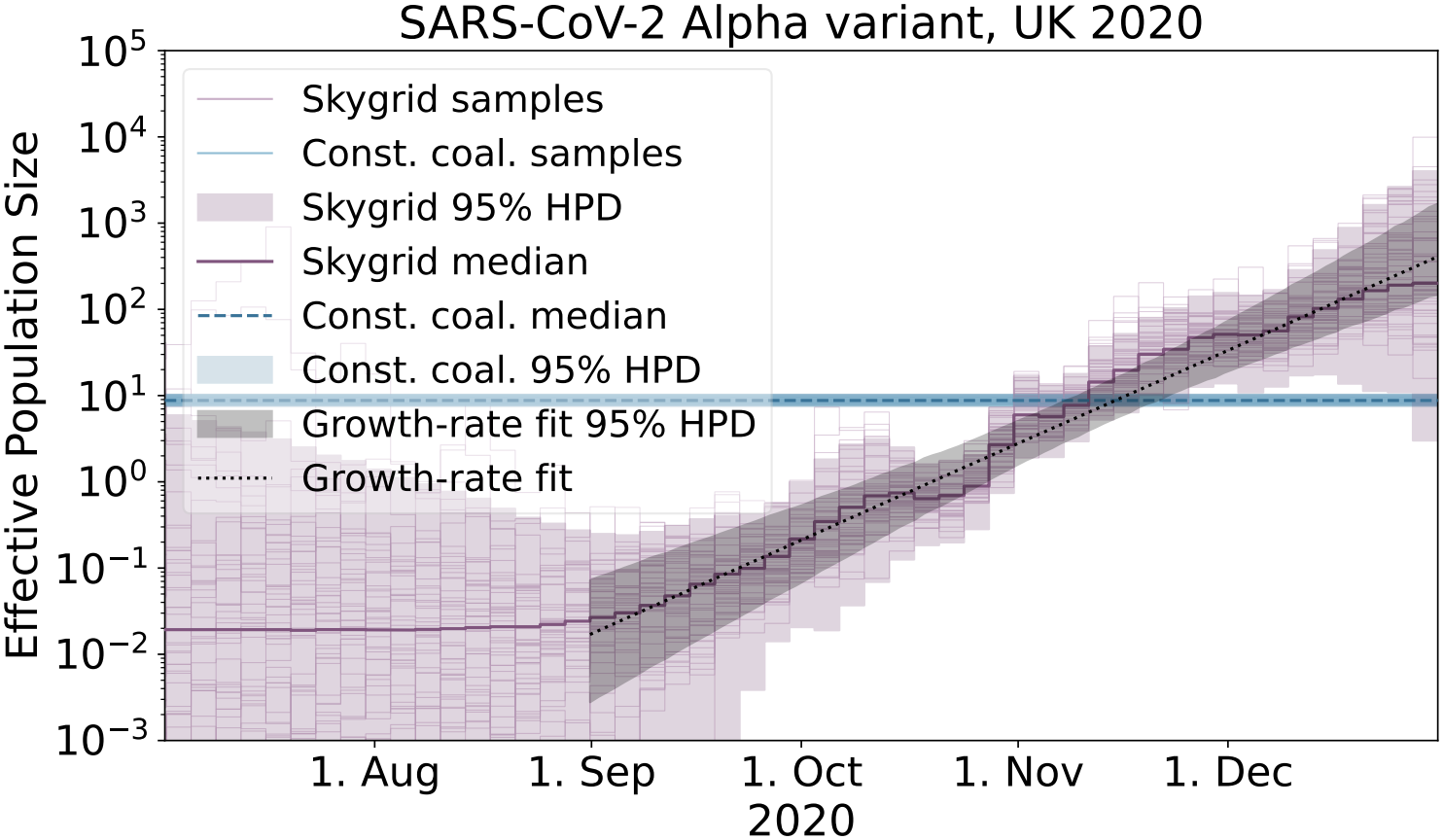
Exponential growth fit to the inferred SARS-CoV-2 Alpha variant effective population size with skygrid prior. Effective population-size trajectories for the SARS-CoV-2 Alpha variant in the UK in 2020, inferred under the skygrid (purple) and constant-size coalescent (blue) priors. Lines show posterior medians and shaded bands show 95% HPD intervals (Materials and Methods). Faint lines show individual posterior trajectories. An exponential model was fitted to each skygrid trajectory from 31 August to 31 December 2020. The dotted line shows the median fitted trajectory, with 95% HPD interval across fits as gray bands.

**Supplementary Figure S29:**
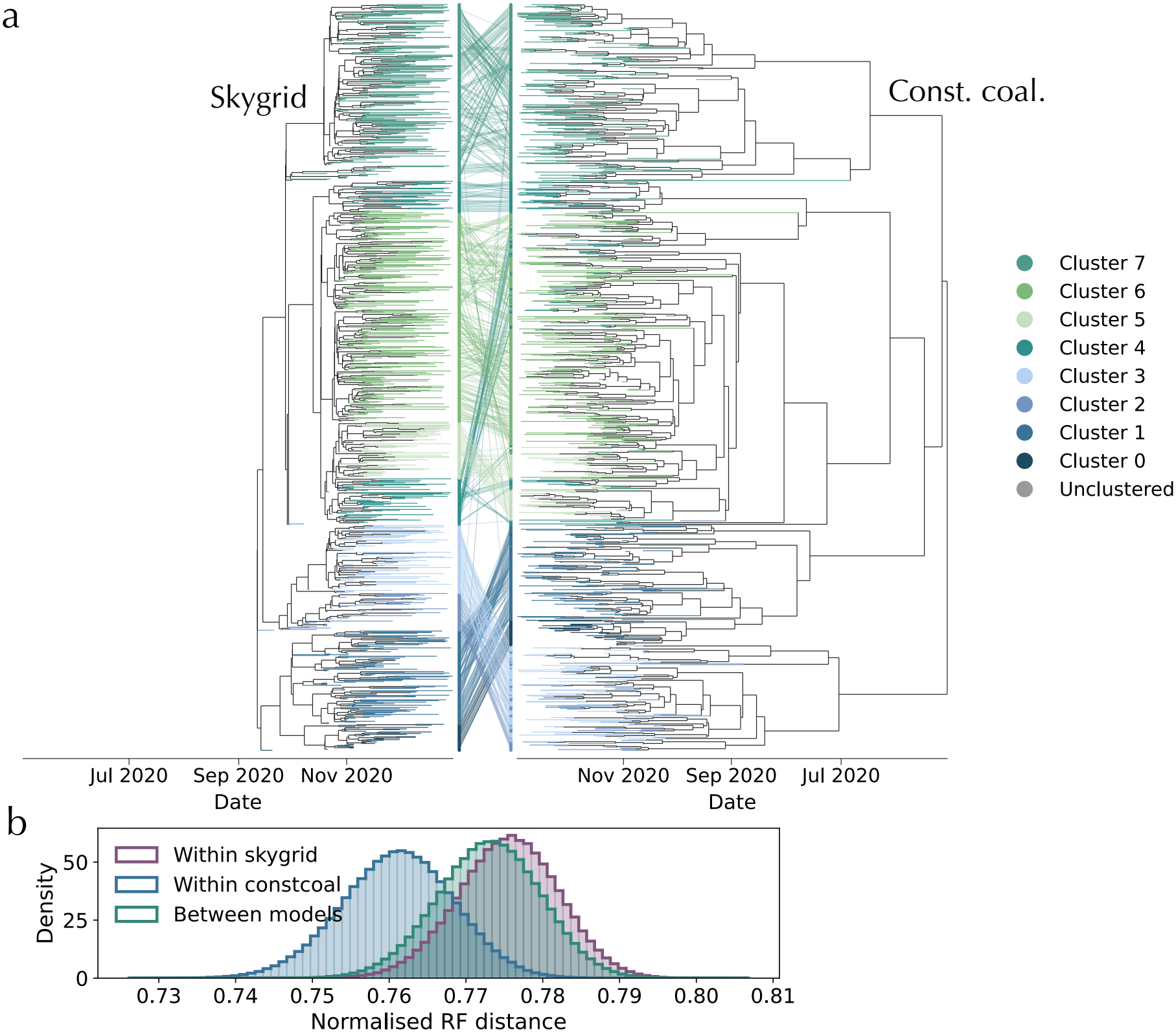
Comparison of SARS-CoV-2 Alpha variant tree topologies under skygrid and constant-size coalescent priors. **(a)** Tanglegram of the maximum clade credibility (MCC) trees. The coloring was obtained by identifying clusters on the skygrid tree using PhyCLIP [32] and transferring the cluster assignments to the constant-size coalescent tree based on tip membership (minimum cluster size: 20, false discovery rate: 0.05, deviation multiplier: 5.0). The trees retain a broadly similar structure, although clusters 0–3 and 4–6 show some mixing and individual tip placements change. **(b)** Distributions of normalized Robinson-Foulds distances among 1*^′^*000 posterior trees sampled within each posterior and between the two posteriors. Distances within the skygrid posterior are generally higher than those within the constant-size posterior, while distances between posteriors are similar to those within the skygrid posterior. Overall distances are higher than in the *B. pertussis* analysis.

